# Nociceptive nerves propel castration-resistant prostate cancer progression through CGRP-RAMP1-GLUT1/SLC3A2 mediated metabolic reprogramming

**DOI:** 10.64898/2026.11.27.769627

**Authors:** Jiaxin Sun, Chen Zhang, Honglei Cui, Jinmiao Zhong, Liangsong Zhu, Xiaoyan Yang, Ruixuan Liu, Tianchen Ren, Xiao Dong, Woo-ping Ge, Ming Liu, Yanfeng Gao, Jianzhong Shou, Bing Zhou

## Abstract

Epigenetic and transcriptional programs underlying drug-tolerant persisters (DTPs) are extensively described, but the non–cell autonomous metabolic mechanisms driving DTP-associated resistance in castration-resistant prostate cancer (CRPC) remain unclear. Although diverse neural subtypes infiltrate prostate tumors, their roles in therapeutic resistance are undefined. Here, we identify enriched nociceptive sensory fibers in CRPC accompanied by distinct microenvironmental metabolic changes. Among sensory-derived factors, calcitonin gene–related peptide (CGRP) acts as a potent driver of metabolic reprogramming and sustained proliferation via the CALCRL/RAMP1 complex. CGRP signaling promotes glucose uptake and glycolysis through a direct RAMP1–GLUT1 interaction. Concurrently, RAMP1 binds the amino-acid transporter subunit SLC3A2 (CD98hc), stabilizing its membrane localization and enhancing antioxidant capacity to maintain redox homeostasis. Combining the CGRP-receptor antagonist BIBN-4096 with lipid-peroxidation inducers (RSL3 or sorafenib), or treating CGRP-deficient (Calca^−/−^) mice with sorafenib, markedly suppresses prostate tumor growth. These findings position nociceptive nerves as key regulators of resistance and support neural–redox targeted therapies in CRPC.

## BACKGROUND

Within the tumor microenvironment (TME), diverse cell populations compete intensively for limited nutrient resources. Although cancer metabolism *in vivo* remains poorly defined^[1]^, recent studies show that stromal, fibroblastic, and immune cells can actively engage in tumor remodeling^[2]^. Through reciprocal interactions, these non-malignant cells confer metabolic diversity and plasticity, enabling tumor cells to thrive in the oxidative stress or drug-imposed milieu. However, whether additional cell components exist to orchestrate metabolic malignancy throughout tumor progression remains unclear.

Recently, the nervous system has gained recognition as an important regulator of the TME^[3]^, with sympathetic, parasympathetic, and sensory innervation exerting context-dependent effects across cancer types^[4–13]^. Yet how neurons instruct tumor metabolism during disease progression remains unclear. Emerging evidence suggests that nerves can provide metabolic support to tumors, such as supplying serine^[14]^ or transferring mitochondria to cancer cells^[15]^. However, whether neural inputs actively reprogram tumor metabolism and shape therapeutic resistance has not been systematically investigated.

Prostate cancer is the second most common malignancy in men and a leading causes of cancer-related mortality. Although androgen-deprivation therapy (ADT) provides initial clinical benefit, most patients ultimately progress to castration-resistant prostate cancer (CRPC), which is characterized by recurrence, metastasis, and colonization of distant organs^[16, 17]^. Emerging evidence indicates that advanced CRPC undergoes dysregulated glycolytic flux^[18]^, and prostate tumors exhibit elevated iron accumulation and lipid overload^[19]^, rendering them intrinsicallhy susceptible to ferroptosis, a lipid peroxidation-driven form of cell death^[20]^. However, key ferroptosis regulators, including SLC7A11 and GPX4, are highly expressed in advanced prostate cancer, suggesting the existence of adaptive anti-ferroptotic mechanisms that protect tumor cells from oxidative stress. Consistent with this notion, pharmacological induction of ferroptosis with erastin or RSL3 has been shown to inhibit prostate cancer growth and improve the anti-tumor activity of androgen receptor–targeted therapies such as enzalutamide and abiraterone^[21]^. In addition, RSL3-mediated oxidative stress can sensitize prostate cancer cells to cisplatin, further enhancing cell cycle arrest and apoptotic responses^[22]^. Collectively, these findings highlight ferroptosis as a promising therapeutic vulnerability in advanced prostate cancer and support the hypothesis that prostate tumors acquire enhanced anti-ferroptotic coding programs to sustain the metabolic drug-tolerant persister (DTP) phenotype in CRPC^[23–25]^. Here, we identify dense infiltration of TRPV1^+^ nociceptive sensory fibers within patients and murine prostate tumors. These neurons release calcitonin gene-related peptide (CGRP), which engages the CALCRL/RAMP1 receptor complex on tumor cells to induce dual metabolic rewiring: RAMP1 promotes glucose metabolism through its physical association with GLUT1, and concurrently stabilizes the cystine/glutamate antiporter SLC3A2 at the plasma membrane to drive glutathione (GSH) synthesis. This neuro-tumor signaling axis reconfigures tumor metabolism, strengthens redox buffering capacity, and confers resistance to oxidative stress and ferroptosis. Pharmacological blockade of this pathway using the clinically approved CGRP antagonist rimegepant, in combination with ferroptosis inducers (RSL3 or sorafenib), or genetic ablation of CGRP in Calca^−/−^ mice, markedly suppressed prostate tumor growth.

Our findings uncover a previously unrecognized role for nociceptive sensory neurons in sustaining metabolic homeostasis and therapeutic resistance in CRPC. Disrupting this neuro-tumor metabolic crosstalk exposes a therapeutic vulnerability and provides a mechanistic rationale for combination therapies targeting metabolic resilience in advanced prostate cancer.

## MATERIALS AND METHODS

### Human subjects

Fresh prostate tissue specimens were obtained from 6 patients undergoing radical prostatectomy at the Cancer Hospital, Chinese Academy of Medical Sciences, with institutional review board approval. An additional 9 CRPC specimens were collected from patients who progressed following standard androgen deprivation therapy at the same institution. Six matched pairs of tumor and adjacent normal prostate tissues were obtained from Peking Union Medical College Hospital. All human prostate cancer specimens were confirmed by experienced clinical pathologists prior to inclusion. Written informed consent was obtained from all participants prior to tissue collection. Specimens were immediately snap-frozen in liquid nitrogen following surgical resection and stored at -80°C for subsequent molecular and histological analyses.

### Cell lines

Human PC-3-luc and murine RM-1-luc CRPC cell lines were provided by Dr. Bing Song (Zhengzhou University). LNCaP cells (Meisen) were maintained in RPMI-1640 medium (Corning) supplemented with 20% fetal bovine serum (FBS). DU145 (Meisen) and HEK293T cells were cultured in Dulbecco’s Modified Eagle Medium (DMEM; Corning) with 10% FBS. All media were supplemented with 1% penicillin-streptomycin (Gibco). Cell lines were maintained at 37°C in a humidified atmosphere with 5% CO and routinely tested for mycoplasma contamination using PCR-based detection.

### Mice

All animal procedures were approved by the Institutional Animal Care and Use Committee of Beihang University (BM20250321) and conducted in accordance with institutional guidelines. Male C57BL/6 mice (4 weeks), male C57BL/6 mice (6-8 weeks), and male BALB/c nude mice (6-8 weeks) were obtained from SPF Biotechnology (Beijing). Calca^−/−^mice on a C57BL/6 background were purchased from Shanghai Model Organisms. Animals were housed in specific pathogen-free facilities under standard conditions (22±2°C, 12-hour light/dark cycle) with ad libitum access to food and water. Animals were randomly assigned to experimental groups, and investigators were blinded to group allocation during data collection and analysis.

## METHOD DETAILS

### DNA constructs and lentiviral transduction

Human RAMP1-targeting shRNAs were purchased from GeneChem (Shanghai, China). Reporter constructs included Grx1-roGFP2 (Addgene), GW1-mito-roGFP1-mApple (Addgene), and mito-Dendra2 (Addgene). Biosensors iNap1 and SoNar were provided by Y. Zhao, GoAteam2 was subcloned from constructs provided by H. Imamura, and MaLionG was provided by H. Ma. Lentivirus was produced in HEK293T cells at 80%–90% confluence by co-transfection of target plasmid (10 μg), psPAX2 (7.5 μg; Addgene), and pMD2.G (2.5 μg; Addgene) using Lipofectamine 3000 (Invitrogen). Viral supernatants collected at 24 and 48 h were filtered (0.45 μm; Millipore) and used to transduce cells at 30%–40% confluency. Stable lines were selected with puromycin (2 μg/mL; Beyotime) and validated by immunoblotting. shRNA sequences are listed in the key resources table.

### siRNA transfection

PC-3 cells at 70%–90% confluence were transfected with 100 nM siRNA using Lipofectamine 3000 in Opti-MEM medium (Thermo Fisher Scientific). Knockdown was validated by immunoblotting 48–96 h post-transfection. siRNA sequences are listed in the key resources table.

### Primary DRG neuron isolation and culture

Cell culture plates were pre-coated with poly-L-ornithine (30 µg/mL; Sigma-Aldrich) followed by laminin (5 µg/mL; Invitrogen) prior to neuron isolation. Dorsal root ganglia (DRG) were harvested from male C57BL/6 mice (4 weeks). Under a stereomicroscope, the vertebral canal was accessed via the cervical opening using micro-scissors, and the dorsal laminae were incised bilaterally along the midline to expose the spinal cord. After removing the spinal cord, DRG located adjacent to the intervertebral foramina were identified along both sides of the vertebral column, carefully excised, and stripped of their connective tissue capsules. Ganglia were enzymatically dissociated in Dispase (Roche) and Collagenase (Roche), followed by gentle trituration to generate a single-cell suspension. Cells were filtered through 70-μm strainers (Biosharp) and plated on pre-coated surfaces. Neurons were maintained in MEM Earle’s salts (Thermo Fisher Scientific) supplemented with 1% FBS, 2% (v/v) B27, 1% penicillin-streptomycin, and 0.25% glutamine (all from Gibco) at 37°C with 5% CO□.

### DRG and cancer cell indirect co-culture models

DRG neurons (1.5 × 10^5^ cells/well) were seeded into pre-coated 6-well plates and cultured in MEM complete medium containing 1% fetal bovine serum (FBS; Gibco), 2% B27 supplement (Gibco), 1% penicillin-streptomycin (Gibco), and 0.25% L-glutamine (Gibco). After 48 h, the DRG culture supernatant was collected and passed through a 0.45 µm filter to remove cellular debris. Filtered DRG-conditioned medium (DRG-CM) was mixed with tumor cells for co-culture. Control groups received MEM complete medium alone. For ferroptosis induction, experimental cells were incubated in DRG-CM containing either 10 µM erastin or 1 µM RSL3, whereas control cells were treated with MEM complete medium containing the same concentrations of erastin or RSL3. Unless otherwise indicated, all subsequent experiments were performed under identical conditions.

### Cell viability assay

PC-3 and DU145 cells were seeded at a density of 2,000 cells/well in flat-bottom 96-well plates (Corning) and cultured overnight. After removal of the medium, cells were incubated in 200 µL serum-free RPMI-1640 or DMEM for 6–8 h to synchronize cell cycles. Following starvation, medium was replaced with 200 µL DRG-CM containing 10 µM erastin or 1 µM RSL3; control wells received MEM complete medium containing the same drug concentrations. At 24 h and 48 h, 20 µL of CCK-8 reagent (Abbkine) was added to each well and incubated in the dark at 37°C for 2–4 h. Absorbance at 450 nm was measured using a microplate reader.

### Colony formation assay

PC-3 and DU145 cells were seeded into a 6-well plate at 1000 cells/well. The cells were incubated with DRG supernatant containing 10 μM erastin or 1 μM RSL3, while the control group was incubated with MEM medium. After 10 days of incubation, the cells were fixed with 4% paraformaldehyde for 30 minutes, stained with 2% crystal violet for 30 minutes, photographed, and then the clones were counted.

### Western blotting

Cells or tissue samples were lysed in RIPA buffer (Beyotime) supplemented with PMSF protease inhibitor (Beyotime). Protein concentrations were determined using a BCA assay (Boster, Cat# AR1189) and normalized across samples. Equal amounts of protein were loaded onto 10% Tris–Glycine gels (EpiZyme) and resolved by SDS–PAGE in Tris–Glycine–SDS buffer. Electrophoresis was performed at 60 V for 30 min, followed by 100 V until the dye front reached the bottom of the gel. Proteins were transferred onto 0.2 μm PVDF membranes (Merck Millipore) using a constant voltage of 100 V for 1–2 h in Tris–Glycine transfer buffer. Membranes were blocked in 5% nonfat milk in TBS-T (TBS (Sangon Biotech) + 0.1% Tween-20 (Sangon Biotech)) at room temperature for 1–2 h, incubated overnight at 4°C with primary antibodies diluted in antibody dilution buffer (Thermo Fisher), and washed three times in TBS-T. HRP-conjugated secondary antibodies were diluted in 5% milk, incubated with membranes for 1 h at room temperature, and washed three times. Signal detection was performed with ECL substrate (Thermo Fisher), and images were acquired using a Tanon imaging system.

### Co-IP

HEK293T cells were co-transfected with RAMP1-HA and either GLUT1-Flag or SLC3A2-Flag plasmids. At 48 h post-transfection, cells were collected and lysed in 400 μL ice-cold lysis buffer (1% NP-40, 150 mM NaCl, 50 mM Tris-HCl pH 7.4, 1 mM PMSF) for 15 min on ice. Lysates were centrifuged at 13,000 × g for 15 min at 4°C. Supernatants were split: 300 μL for immunoprecipitation and 50 μL mixed with 5× SDS–PAGE loading buffer as input control. Protein A/G magnetic beads (30 μL/sample) were washed three times in PBS containing 0.5% Tween-20 and incubated with HA-tag monoclonal antibody (Proteintech; 25 μg/mL) for 30 min at room temperature with gentle rotation (20 rpm). After magnetic separation to remove unbound antibody, antibody–bead complexes were incubated with cell lysates for 30 min at room temperature. Beads were washed four times with wash buffer to remove nonspecific proteins. Bound proteins were eluted in 1× SDS–PAGE loading buffer, denatured at 100°C for 5 min, centrifuged at 13,000 × g for 2 min, and subjected to SDS–PAGE. After transfer, membranes were probed with anti-HA (1:1000) and anti-Flag (1:1000, Sigma) monoclonal antibodies. Reciprocal IP was performed using FLAG-tag recombinant antibody to confirm specificity.

### RNA-seq and data analysis

Total RNA was extracted according to the manufacturer’s protocol. RNA purity and integrity were assessed on a 5200 Fragment Analyzer system (Agilent Technologies), and samples with RNA integrity number (RIN) >7 were selected for library preparation. Library construction and sequencing were performed on the DNBSEQ platform (BGI, Shenzhen). Clean reads were aligned to the GRCh38.p13 human reference genome (NCBI/GCF_000001405.39). Normalization was performed using fragments per kilobase of transcript per million mapped reads (FPKM). Downstream gene expression quantification and annotation were carried out using the BGI Dr. TOM2 platform.

### Extraction, detection and analysis of LC/MS-based targeted metabolites

For metabolite extraction, 1 × 10□ tumor cells were washed twice with pre-warmed PBS containing Ca²⁺ and Mg²⁺, rapidly snap-frozen in liquid nitrogen, and extracted in 2 mL pre-chilled methanol (Fisher) at –80°C for ≥2 h. Cells were scraped into methanol, transferred to centrifuge tubes, and centrifuged at 14,000 × g for 15 min at 4°C. Equal volumes of supernatant were collected, dried under vacuum at 30°C for 1 h (GeneVac miVac), resuspended in methanol, vortexed for 5 min, and centrifuged again (14,000 × g, 15 min, 4°C). Supernatants were transferred to LC vials for targeted metabolomics.

Targeted LC/MS analysis was performed using a SHIMADZU UFLC 20AD XR system coupled to an AB SCIEX QTRAP 6500 mass spectrometer operated in positive/negative ion switching mode. Metabolites were separated on a Waters XBridge® Amide column (100 mm × 4.6 mm, 3.5 μm, 130 Å).

Data processing was performed with MRMPROBS, and normalized using MetaboAnalyst (https://www.metaboanalyst.ca/) prior to statistical analysis and pathway enrichment.

### MALDI-TOF

Fresh radical prostatectomy specimens were obtained under institutional ethical approval, immediately snap-frozen in liquid nitrogen, and shipped to Guodian (Beijing) Pharmaceutical Technology Co., Ltd. under deep-cold chain conditions. Frozen tissue blocks were equilibrated in a Leica CM1950 cryostat (–20°C) for 60 min and sectioned at 12 μm using cryo-microtomy. Sections were transferred with pre-chilled antistatic brushes onto ITO-coated conductive glass slides pre-equilibrated to 4°C, thaw-mounted to transparency, and vacuum freeze-dried for 30 min.

Electrostatic field–assisted matrix deposition (EAD) was performed with 1,5-diaminonaphthalene (1,5-DAN, 4.4 mg/mL in acetonitrile/0.1% TFA, 7:3 v/v) at a density of 250 μL/cm². Prepared sections were mounted on the MALDI target plate, aligned to the laser focal plane, and imaged using a rapifleX MALDI system. Point-by-point laser raster scanning was performed, and ions generated by matrix-assisted laser desorption/ionization were analyzed to obtain spatially resolved mass-to-charge (m/z) profiles for each pixel.

### Immunofluorescence staining and analysis

For murine orthotopic tumor tissues, animals were perfused via the left ventricle with ice-cold PBS, followed by fixation with 4% paraformaldehyde (PFA; Sigma-Aldrich). Prostate tumors were post-fixed overnight in 4% PFA at 4°C, cryoprotected sequentially in 20% and 30% sucrose, embedded in Tissue-Tek O.C.T. compound, and frozen. Sections (30–50 μm) were prepared using a cryostat (Leica) and mounted onto positively charged slides (Citoglas). Sections were rinsed in PBS for 30 min before staining. Human prostate cancer tissue sections were processed identically. Sections were blocked in solution containing 1% Triton™-100 (Sigma), 5% goat serum (Gibco), 2% BSA (Genview), and 0.3 M glycine (Solarbio) for 1 h at room temperature, followed by overnight incubation at 4°C with primary antibodies diluted in blocking buffer. After three PBS washes, sections were incubated with secondary antibodies for 1 h at room temperature, washed, and mounted with antifade reagent (Sigma). Fluorescence images were acquired using an Andor Dragonfly 200 spinning disk confocal microscope.

### Live-Cell imaging and analysis

PC-3 and DU145 cells were seeded in confocal dishes, incubated with live-cell dyes, and washed. Media were replaced with Live Cell Imaging Solution (Invitrogen) prior to imaging. High-speed confocal imaging was performed using an Andor spinning disk microscope.

### Glucose uptake

Glucose uptake was measured using the Glucose Uptake Assay Kit–Green (DOJINDO) according to the manufacturer’s instructions. PC-3 and DU145 cells (2 × 10 /well) were seeded in 24-well plates and incubated for 24 h with DRG-conditioned medium containing 10 μM erastin or 1 μM RSL3, or with MEM (control). Cells were washed twice with glucose-free medium and incubated in glucose-free medium for 15 min at 37°C. Glucose Uptake Probe–containing medium was then added for 15 min. Cells were washed twice with pre-chilled WI Solution (1×), incubated for 5 min at room temperature in WI Solution, and imaged by confocal microscopy. All post-staining imaging was completed within 15 min to ensure signal consistency.

### Lactate and pyruvate assay

Genetically encoded Förster resonance energy transfer (FRET) nanosensors Laconic and Pyronic (mTFP/Venus FRET pair) were used to monitor intracellular lactate and pyruvate. Sensors were excited at 430 nm, and mTFP and Venus emission intensities were recorded at 485 nm and 528 nm, respectively. The emission ratio was used to assess sensor performance and quantify metabolite levels in real time. Stable PC-3 and DU145 cell lines expressing Laconic or Pyronic were generated via lentiviral transduction. Cells (2 × 10³/well) were seeded in 96-well plates and incubated for 24, 48, or 72 h with DRG-conditioned medium containing 10 μM erastin or 1 μM RSL3, or with MEM (control). Lactate and pyruvate levels were quantified using a plate reader.

### GSH and ROS detection assay

Intracellular glutathione (GSH) was measured using monobromobimane (40 μM; Sigma; Ex/Em: 394/490 nm) following the manufacturer’s instructions. PC-3 and DU145 cells (2 × 10□ /well) were incubated for 24 h with DRG-conditioned medium containing 10 μM erastin or 1 μM RSL3, or with MEM. After incubation, cells were loaded with monobromobimane for 15 min at 37°C and imaged in Live Cell Imaging Solution (Invitrogen).

Total reactive oxygen species (ROS) and mitochondrial ROS were detected using H_2_DCFDA (1 μM; Invitrogen; Ex/Em: 492/517 nm) and MitoSOX (5 μM; Invitrogen, Ex/Em: 510/580 nm), respectively. After 24 h incubation under experimental conditions, cells were loaded with dye (15 min for H_2_DCFDA; 30 min for MitoSOX), washed, and imaged. All imaging was completed within 15 min post-staining to ensure consistency.

To enable live-cell redox imaging, stable cell lines expressing Grx1-roGFP2 (cytosolic GSH sensor) or GWI-mito-roGFP1-mApple (mitochondrial ROS sensor) were generated, designated PC-3^cytoGSH^, DU145^cytoGSH^, PC-3^mitoROS^, and DU145^mitoROS^. Sensors were excited sequentially at 405 nm and 488 nm, and fluorescence was collected at 500–530 nm. Grx1-roGFP2 enabled dynamic imaging of cytosolic GSH redox potential (EGSH), while GWI-mito-roGFP1-mApple monitored mitochondrial redox changes. Cells (2 × 10□/well) were incubated for 24 h under experimental conditions, washed, and imaged in Live Cell Imaging Solution.

### NADPH/NADP^+^ detection assay

Stable PC-3 and DU145 cell lines expressing the genetically encoded iNap1 NADPH/NADP biosensor were established via lentiviral transduction. iNap1 was excited sequentially at 420 nm and 485 nm, and fluorescence was collected at 528 nm. Cells (2 × 10□/well) were incubated for 24 h in DRG-conditioned medium containing 10 μM erastin or 1 μM RSL3, or in MEM (control), washed, and imaged in Live Cell Imaging Solution to assess real-time NADPH/NADP dynamics.

### C11 BODIPY (581/591) staining

Lipid peroxidation was assessed using C11-BODIPY™ 581/591 (50 μM; Invitrogen) according to the manufacturer’s instructions. PC-3 and DU145 cells were incubated for 30 min in phenol red–free medium containing the probe, washed three times with PBS, and imaged in Live Cell Imaging Solution (Invitrogen) using confocal microscopy. Oxidized C11-BODIPY™ was detected at Ex/Em 490/510 nm, and the reduced form at Ex/Em 581/591 nm.

### Mitochondrial membrane potential detection assay

Mitochondrial membrane potential was measured using MitoTracker™ Orange CMTMRos (5 μM; Invitrogen; Ex/Em 510/580 nm). PC-3 and DU145 cells were incubated for 10 min in phenol red–free medium containing the probe, washed three times with PBS, and imaged in Live Cell Imaging Solution using spinning disk confocal microscopy.

### Iron assay

Ferrous iron levels were measured using FerroOrange (1 μM; DOJINDO; Ex/Em 561/570–620 nm). Cells were incubated for 30 min in phenol red–free medium containing the probe, washed three times with PBS, and imaged in Live Cell Imaging Solution using spinning disk confocal microscopy.

### ATP assay

Stable PC-3 and DU145 cell lines expressing genetically encoded ATP sensors GoAteam2 or MaLionG (designated PC-3GoAteam2, DU145GoAteam2, PC-3MaLionG, and DU145MaLionG) were generated via lentiviral transduction. GoAteam2 was excited at 488 nm, and emission was collected at 510 nm and 560 nm. MaLionG was detected at Ex/Em 488/585 nm. Cells (2 × 10□/well) were cultured for 24 h in DRG-conditioned medium containing 10 μM erastin or 1 μM RSL3, or in MEM (control). After incubation, cells were washed, imaged in Live Cell Imaging Solution, and analyzed for dynamic ATP changes using confocal microscopy.

### Orthotopic xenograft models

Male C57BL/6 mice (6–8 weeks old) were orthotopically implanted with 1 × 10□RM-1-luc prostate cancer cells suspended 1:1 (v/v) in Matrigel (Corning) under sterile conditions. Mice were anesthetized, and a ∼1 cm midline lower abdominal incision was made to expose the bladder and prostate. Using a 30G needle, 50 μL of the cell suspension was slowly injected into the ventral prostate lobe, avoiding leakage. The incision was closed with absorbable sutures, and mice were monitored postoperatively. For BALB/c-nude mice, 1 × 10□ PC-3-luc cells were injected using the same procedure.

### Establishment of the recurrence model

Orthotopic xenograft tumors were first established as described above. Two weeks after implantation, a recurrence model was generated. Briefly, tumor-bearing mice were anesthetized, and under sterile conditions, a ∼1 cm midline abdominal incision was made to expose the orthotopic prostate tumor. Approximately two-thirds of the tumor mass was carefully excised using a sterilized scalpel, and the resected tissue was collected as the primary tumor specimen. The abdominal incision was then meticulously sutured, and mice were provided with appropriate postoperative care and monitoring. The residual tumor was allowed to regrow in situ for an additional two weeks, after which it was completely excised and defined as the recurrent tumor. Recurrent tumor samples were subsequently processed for fixation, paraffin embedding, sectioning, histological staining, and imaging analysis.

### *In vivo* chemical modulation of nerves

For sensory nerve blockade, mice received intraperitoneal (i.p.) injections of BIBN-4096 (5 mg/kg) daily in combination with the ferroptosis inducer sulfasalazine (250 mg/kg) beginning 2 weeks after tumor implantation. Control mice received vehicle (saline) injections. Treatment continued for 2 weeks before endpoint analysis.

For chemical sympathectomy, 6-hydroxydopamine (6-OHDA) was administered i.p. on Day 0 and Day 2 post-implantation (100 mg/kg and 250 mg/kg, respectively).

### Bioluminescence imaging

Tumor growth was monitored longitudinally using an IVIS Spectrum imaging system (PerkinElmer). Luciferase activity from PC-3-luc cells was detected following i.p. injection of D-luciferin potassium (15 mg/mL; 100 μL per mouse; Meilunbio). Imaging was performed 5–10 min after substrate administration under 2% isoflurane anesthesia to ensure consistent positioning and signal acquisition.

### Retrograde tracing

Neuronal tracing was performed using GFP-conjugated cholera toxin subunit B (CTB-GFP, 0.1%; Invitrogen). Two to three weeks after RM-1-luc implantation, 25 μL of CTB solution was injected intratumorally. One week later, DRG were harvested, fixed in 4% paraformaldehyde, cryosectioned, and analyzed by fluorescence microscopy.

### Analysis of public datasets

Transcriptomic data from the TCGA Prostate Adenocarcinoma (PRAD) cohort and the GEO dataset GSE46602 were analyzed to assess *RAMP1* expression in paired tumor and adjacent normal tissues. Pan-cancer expression profiles were evaluated using the TIMER platform (https://cistrome.shinyapps.io/timer/). Protein-level localization and abundance of CALCRL in prostate cancer were obtained from the Human Protein Atlas (HPA; https://www.proteinatlas.org/) immunohistochemistry dataset. Additional pan-cancer comparisons were performed using TNMplot (https://tnmplot.com/analysis/), and co-expression networks between *RAMP1* and solute carrier family genes (*SLC3A2*, *SLC2A1*) were constructed from microarray data.Two analyses were conducted using UALCAN (https://ualcan.path.uab.edu/index.html): (1) the association of *TRPV1*, *TUBB3*, and *RAMP1* expression with Gleason score, and (2) TRPV1-based survival analysis using TCGA clinical data via the Cox proportional hazards model. Raw TCGA-STAR count data were normalized to TPM (Transcripts Per Million) values, followed by log (TPM+1) transformation. A total of 498 cases with complete transcriptomic and clinical data were included.Pathway enrichment analysis was performed by single-sample gene set enrichment analysis (ssGSEA) using the GSVA package (v4.0.3) in R. Enrichment scores were calculated for selected pathways, and correlations between gene expression and pathway scores were evaluated by Spearman’s rank correlation (α = 0.05). Protein–protein interaction prediction was performed using the AlphaFold-Multimer deep neural network model (v3.0; https://www.alphafoldserver.com).

## RESULTS

### Nociceptive nerves innervation in prostate tumors promotes perineural metabolic activity

The nervous system has emerged as a key player in the remodeling of the tumor microenvironment (TME) and cancer progression. However, the contribution of specific neural subtypes to the nerve-dense prostate cancer niche remains unclear. To extensively characterize neural subtypes within the prostate TME, we performed quantitative immunofluorescence on matched tumor and adjacent normal tissues from six patients. TRPV1^+^ nociceptive sensory nerves were significantly enriched in tumor regions, whereas TH^+^ sympathetic and VAChT^+^ parasympathetic fibers showed no density differences (Figures 1A and 1B). This selective sensory nerve enrichment was recapitulated in PC-3 xenograft models (Figures S1A and S1B) and observed in normal murine prostate (Figures S1C and S1D), where TRPV1^+^ fibers formed dense neural networks throughout the glandular epithelium. Interestingly, analysis of the TCGA-PRAD cohort further showed elevated *TRPV1* and reduced *TH/VAChT* expression in tumors (Figure S1E). In addition, both *TRPV1* and the pan-neuronal marker *TUBB3* also increased with Gleason score (Figures S1F and S1G), linking sensory innervation to tumor aggressiveness. Notably, high TRPV1 expression was also associated with significantly reduced overall survival (Figure 1C), supporting its potential as a prognostic biomarker in prostate cancer.

**Figure 1.**
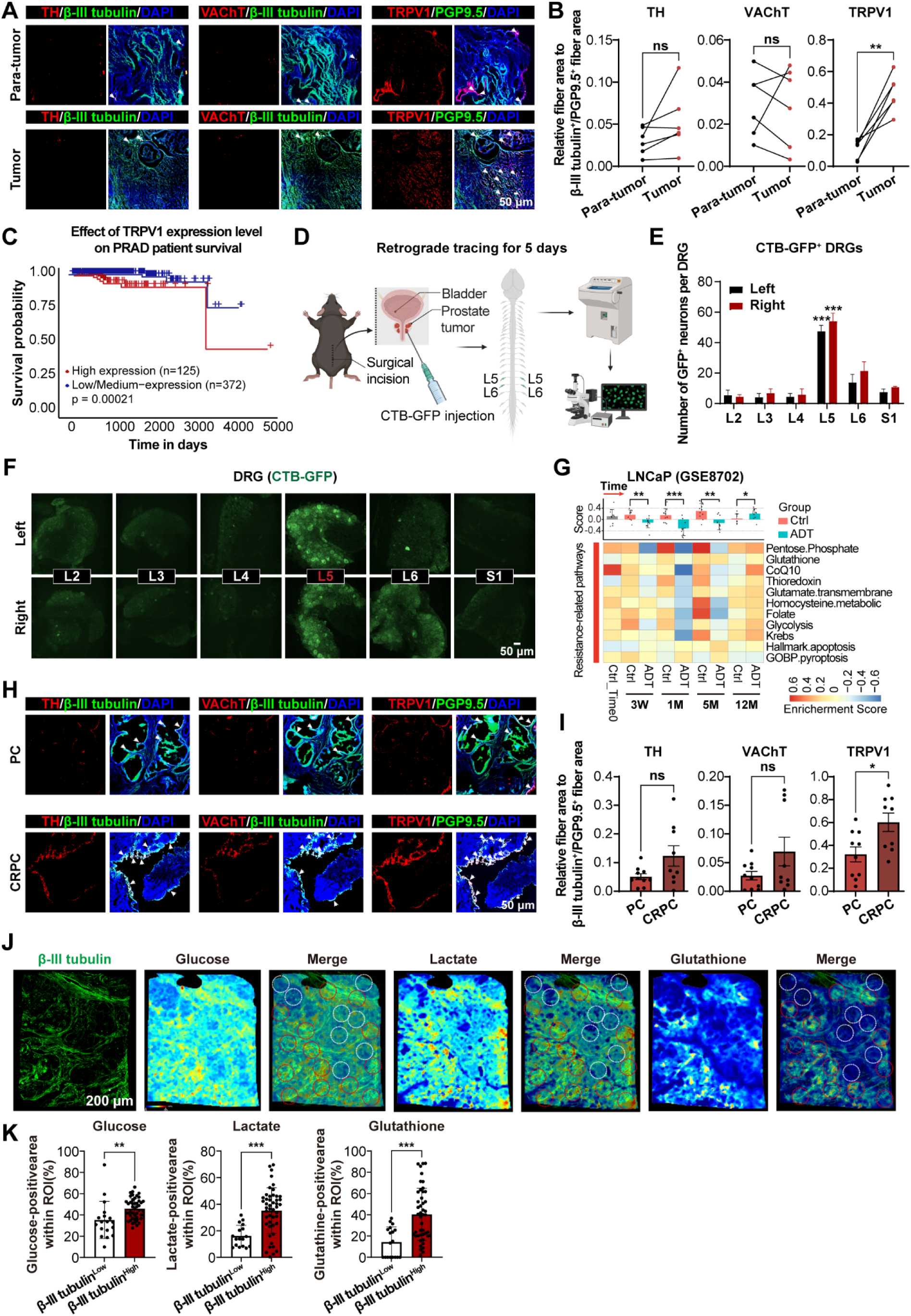
Sensory nerve innervation in prostate tumors promotes perineural metabolic activity. (**A and B**) Immunofluorescence staining (A) and quantification (B) of sympathetic (TH β-III tubulin /β-III tubulin), parasympathetic (VAChT β-III tubulin /β-III tubulin), and nociceptive sensory (TRPV1 PGP9.5 /PGP9.5) nerves in paired tumor versus adjacent tissues (n = 6). White arrows indicate co-localization of neuronal subtype markers with pan-neuronal markers. Scale bars, 50 μm. (**C**) Kaplan-Meier survival stratified by TRPV1 expression in TCGA-PRAD cohort (log-rank test). (**D**) Schematic of retrograde neural tracing using cholera toxin B subunit-GFP (CTB-GFP) to map intratumoral neural circuits. (**E and F**) Representative optical sections (F) and stereological quantification (E) of CTB-GFP nociceptive sensory neurons in ipsilateral versus contralateral L2-L6 and S1 dorsal root ganglia from tumor-bearing mice (n = 4). Scale bars, 50 μm. (**G**) Gene set variation analysis (GSVA) of androgen-deprived LNCaP cells (GSE8702) showing enrichment of drug-resistance pathways. (**H and I**) Neuronal subtypes in untreated (n = 10) versus castration-resistant prostate cancer (n = 9). White arrows indicate co-localization of neuronal subtype markers with pan-neuronal markers. Scale bar, 50 μm. (J) Representative co-registration images of β-III tubulin immunofluorescence staining and mass spectrometry imaging (MSI) of glucose, lactate, and glutathione in adjacent prostate cancer tissue sections. β-III tubulin^high^ regions were spatially aligned with MSI data. Circular ROIs (60 μm diameter) were selected for quantitative analysis of metabolite-positive areas. Red circles indicate β-III tubulin^high^ regions, whereas white circles indicate β-III tubulin^low^ regions. Scale bar, 200 μm. (K) Quantification of glucose-, lactate-, and glutathione-positive area fractions within ROIs located in β-III tubulin^high^ and β-III tubulin^low^ regions. Each dot represents one ROI. Data are mean ± SEM (E, I and K). Statistical analyses: one-way ANOVA with Tukey’s post hoc test (E), paired t test (B), and unpaired t test (I and K). \**P* < 0.05, \*\**P* < 0.01, \*\*\**P* < 0.001.

To trace the anatomical origin of tumor-infiltrating sensory nerves, we performed retrograde neural labeling by injecting cholera toxin B subunit-GFP (CTB-488) into RM1 tumors of xenograft-bearing mice. Five days after injection, we observed that the predominant CTB^+^ neurons were located in L5 dorsal root ganglia (DRG) (Figures 1D-1F), the location of visceral afferent nerve cell bodies, rather than in the sensory nodose ganglia or sympathetic cervical ganglion. Thus, DRG sensory neurons are the primary source of innervation for the prostate tumor microenvironment.

To assess neural dynamics during disease progression, we compared innervation patterns between primary prostate cancer and castration-resistant prostate cancer (CRPC) patient specimens. Remarkably, TRPV1^+^ sensory nerve density was significantly elevated in CRPC, while TH^+^ sympathetic and VAChT^+^ parasympathetic fibers showed only modest, non-significant increases (Figures 1H and 1I), suggesting a critical role of nociceptive neurons in CRPC transformation.

Given that sensory afferent nerves that innervate visceral organs can also promote immunity, tissue repair, but also contribute to melanoma progression^[9]^, we asked whether they play a functional role in prostate cancer. To test this, we first performed temporal transcriptomic analysis of the GSE8702 dataset^[26]^, which revealed biphasic metabolic responses to androgen deprivation therapy (ADT). Early ADT (3 weeks to 5 months) effectively suppressed multiple metabolic pathways, including pentose phosphate pathway (PPP), glutathione metabolism, glycolysis, and coenzyme Q10 (CoQ10) biosynthesis. In contrast, prolonged ADT (12 months) induced compensatory upregulation of these pathways (Figure 1G), coinciding with castration resistance. Notably, TRPV1 expression positively correlated with ADT duration, and ssGSEA revealed that TRPV1-high tumors were enriched for redox metabolism pathways (glutathione, PPP, glycolysis, and CoQ10) (Figure S2A). In comparison, TH and VAChT expression remained consistently low throughout ADT treatment (Figure S2B), highlighting the selective importance of sensory innervation in metabolic adaptation.

To further establish spatial coupling between neural distribution and metabolism, we performed spatial metabolomics on fresh prostate cancer samples from patients. Integrating matrix-assisted laser desorption/ionization time of flight mass spectrometry (MALDI-TOF MS) with adjacent-section immunofluorescence revealed significant spatial metabolic abundance in β-III tubulin^+^ high-density regions (>15 fibers/mm²), which were enriched for glucose (m/z 179.056), lactate (m/z 89.024), and reduced glutathione (GSH, m/z 306.091) (Figure 1J-1K and Figure S1H). These findings suggest that the perineural niche overall enhances glucose and antioxidant metabolism, conferring metabolic plasticity that may drive therapeutic resistance. Additionally, high nerve-density regions also exhibited focal expression of SOX10^+^, GFAP^+^, and Iba1^+^ markers (Figures S2E and S2F), suggesting that neuroglia or immune regulatory cells constitute a complex regulatory network within the tumor microenvironment.

### Nociceptive nerves induce tumor cell proliferation and resistance to ferroptosis

Given that prolonged ADT-induced upregulation of redox metabolism may confer antioxidant capacity in prostate cancer, we next examined whether disrupting redox homeostasis could serve as a therapeutic strategy for CRPC. Ferroptosis is a distinct form of iron-dependent programmed cell death characterized by GPX4 inactivation and excessive iron-driven lipid peroxidation. Emerging evidence has implicated ferroptosis in tumor drug resistance^[20, 27, 28]^. Prostate cancer is intrinsically enriched in polyunsaturated fatty acids (PUFAs) and often exhibits high transferrin receptor (TFRC) expression^[19]^, making ferroptosis induction a compelling therapeutic strategy.

To test this possibility *in vivo*, we treated RM-1 prostate xenograft-bearing mice with the xCT-transport inhibitor sulfasalazine (Figure 2A). Despite showing anti-tumor activity in breast^[29]^, head and neck^[30]^, and lung adenocarcinomas^[31]^, sulfasalazine did not reduce prostate tumor burden (Figures 2B and 2C) or affect body weight (Figure 2D) in RM-1-inoculated mice.Unexpectedly, sulfasalazine-treated tumors displayed a marked increase in TRPV1^+^ sensory nerve density, accompanied by modest reduction in TH^+^ sympathetic and VAChT^+^ parasympathetic nerve fibers (Figures 2E and 2F), suggesting sensory nerves critically regulate tumor ferroptosis resistance. To further determine whether sensory nerves directly contribute to ferroptosis resistance, we performed functional ablation of TRPV1 sensory neurons using resiniferatoxin (RTX), a potent TRPV1 agonist widely used for chemical denervation. Conditioned medium was collected from DRG neurons 48 h after RTX treatment and subsequently applied to tumor cells for 24 h or 48 h coculture.Compared with conditioned medium from control DRG neurons, conditioned medium derived from RTX-treated DRG neurons largely lost its ability to protect tumor cells from ferroptosis (Figure S3A). These findings provide functional evidence that TRPV1 sensory neurons promote tumor cell resistance to ferroptosis.

**Figure 2.**
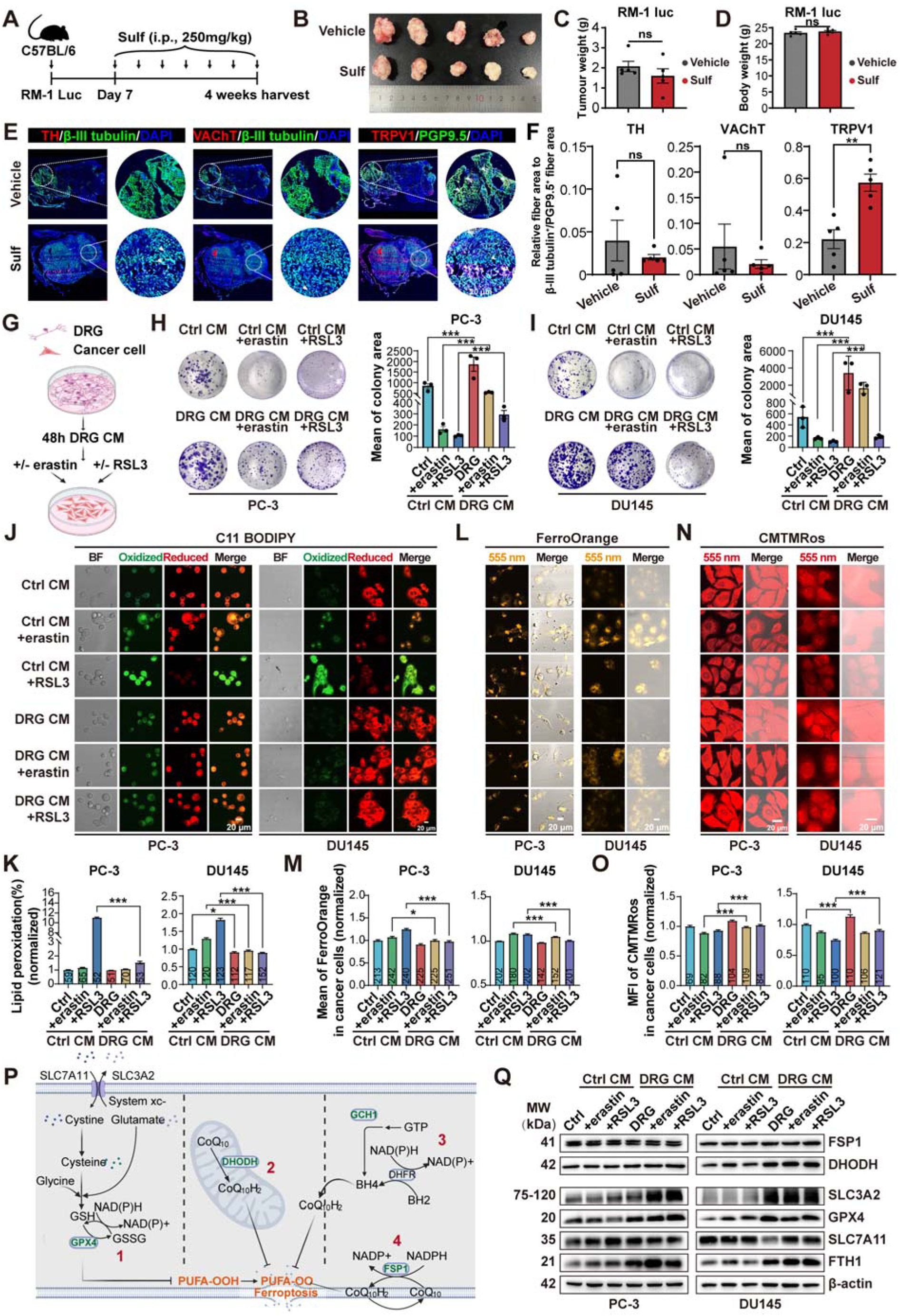
DRG sensory nerves induce tumor cell proliferation and resistance to ferroptosis. (**A to D**) Orthotopic RM-1 model with sulfasalazine treatment. Tumor volume (B), weight (C), and body weight (D) shown (n = 5/group). (**E and F**) Neuronal subtype staining and quantification in sulfasalazine- and vehicle-treated tumors. White arrows indicate co-localization of neuronal subtype markers with pan-neuronal markers. Scale bars, 20 μm. (**G to I**) DRG-conditioned medium (DRG-CM) protects PC-3 and DU145 cells from erastin/RSL3-induced ferroptosis. Colony formation assays shown (n = 3). (**J to O**) Ferroptosis readouts: lipid peroxidation (C11-BODIPY), intracellular Fe² (FerroOrange), and mitochondrial potential (CMTMRos). Representative images and quantifications shown. Scale bars, 20 μm. (**P and Q**) Ferroptosis defense pathways (P) and Western blot of key regulators (Q), n=3. Data represent mean ± SEM (B to D, F, H and I, K, M, and O). Statistical analyses: unpaired t-test (B to D); one-way ANOVA with Tukey’s post hoc test (H and I) or Kruskal-Wallis test with Dunn’s multiple comparisons (K, M, and O). \**P* < 0.05, \*\**P* < 0.01, \*\*\**P* < 0.001.

To further investigate how sensory neurons regulate redox homeostasis and ferroptosis resistance, we employed an *in vitro* co-culture system combining TRPV1 /PGP9.5 primary sensory neurons (Figures S3B and S3C) with CRPC cell lines PC-3 and DU145 (Figure 2G). To model ferroptosis treatment insults, we exposed tumor cells to DRG-conditioned media (DRG-CM) containing erastin or RSL3. Erastin blocks cystine uptake via SLC7A11, depleting GSH precursor, while RSL3 inhibits GPX4, preventing lipid peroxide detoxification^[32]^. DRG-CM conferred marked resistance to erastin and RSL3, whereas control medium (Ctrl-CM) did not (Figures 2H and 2I).

To delineate the underlying mechanisms, we used the C11-BODIPY probe and observed that erastin and RSL3 induced strong lipid peroxidation in Ctrl-CM conditions, which was markedly attenuated by DRG-CM (Figures 2J and 2K). FerroOrange staining revealed that DRG-CM lowered intracellular labile iron (Fe^2+^) levels (Figures 2L and 2M), limiting Fenton reaction-mediated oxidative damage. In addition, CMTMRos staining demonstrated that although erastin and RSL3 decreased mitochondrial membrane potential (MMP) under DRG-CM conditions, MMP levels remained significantly higher in the DRG-CM with erastin or RSL3 than in the corresponding controls. These findings suggest that DRG-CM alleviates ferroptosis-associated mitochondrial dysfunction and preserves mitochondrial integrity (Figures 2N and 2O). To minimize animal use while ensuring experimental rigor, we validated these findings in F11 cells, a hybrid line derived from rat embryonic DRG neurons and mouse neuroblastoma N18TG2 cells. F11-conditioned medium (F11-CM) similarly promoted cancer cell proliferation and attenuated oxidative stress-induced damage (Figures S3D–S3K), supporting the generality of sensory neuron-mediated metabolic protection.

Cells have evolved multiple metabolic defense systems to counteract ferroptosis-induced lipid peroxidation. The canonical SLC7A11–GPX4 axis suppresses ferroptosis by importing cystine for glutathione synthesis and enabling GPX4-mediated detoxification of phospholipid hydroperoxides^[33]^. In parallel, CoQ-dependent antioxidant systems, including ferroptosis suppressor protein 1 (FSP1) and mitochondrial dihydroorotate dehydrogenase (DHODH), protect distinct cellular compartments by reducing coenzyme Q (CoQ) to its radical-trapping antioxidant form, CoQH2^[34, 35]^. In addition, the GCH1–BH4 pathway protects membrane phospholipids through the production of tetrahydrobiopterin (BH4), a potent lipophilic antioxidant that also modulates lipid composition^[36]^.

To further investigate the neuronal regulatory mechanisms, we examined lipid peroxidation response proteins. Under inducer treatment, DRG-CM significantly upregulated GPX4, SLC7A11 and its co-transporter SLC3A2, and also increased ferritin heavy chain (FTH1), limiting free iron-induced Fenton reactions (Figure 2Q). Notably, DRG-CM-mediated protection in PC-3 cells was largely independent of FSP1-CoQH2 or DHODH-CoQH2 pathways (Figure 2Q), acting mainly through the SLC7A11/SLC3A2-GPX4 axis and Fe^2+^ clearance, though DU145 cells showed heterogeneous DHODH-CoQH2 upregulation. Consistently, analysis of the GSE28717 dataset revealed that botulinum toxin treatment or pelvic ganglionectomy suppressed SLC7A11 and GPX4, while concomitantly inducing the pro-peroxidation mediators ACSL4 (Figures S3L and S3M). These results indicate that peripheral nerves support tumor adaptation to metabolic stress by sustaining antioxidant defenses.

### Nociceptive nerves confer ferroptosis resistance via regulating redox homeostasis

To cope with constant mitochondrial ROS during tumor proliferation^[37, 38]^, tumor cells tend to elevate antioxidant proteins (e.g., Trx1, SOD)^[39]^ or undergo metabolic reprogramming to counteract oxidative stress and promote drug resistance^[40]^. To elucidate how sensory neurons regulate tumor redox and mitochondrial homeostasis under oxidative stress, we employed live-cell fluorescent probes for dynamic redox monitoring: monobromobimane for GSH (Figure 3B and 3C), H2DCFDA for total ROS (Figures 3D and 3F), and MitoSOX for mitochondrial ROS (Figures 3E and 3G). DRG co-culture significantly suppresses both basal state and RSL3/erastin-induced ROS accumulation while maintaining GSH levels, as further confirmed by stable GSH sensor Grx1-roGFP2-expressing cell lines that exclude dye artifacts (Figures 3H-3I). Similarly, the GSH antioxidant effects were also observed with media F11 CM (Figures S4A-S4G), prompting us to investigate how its metabolism is regulated.

**Figure 3.**
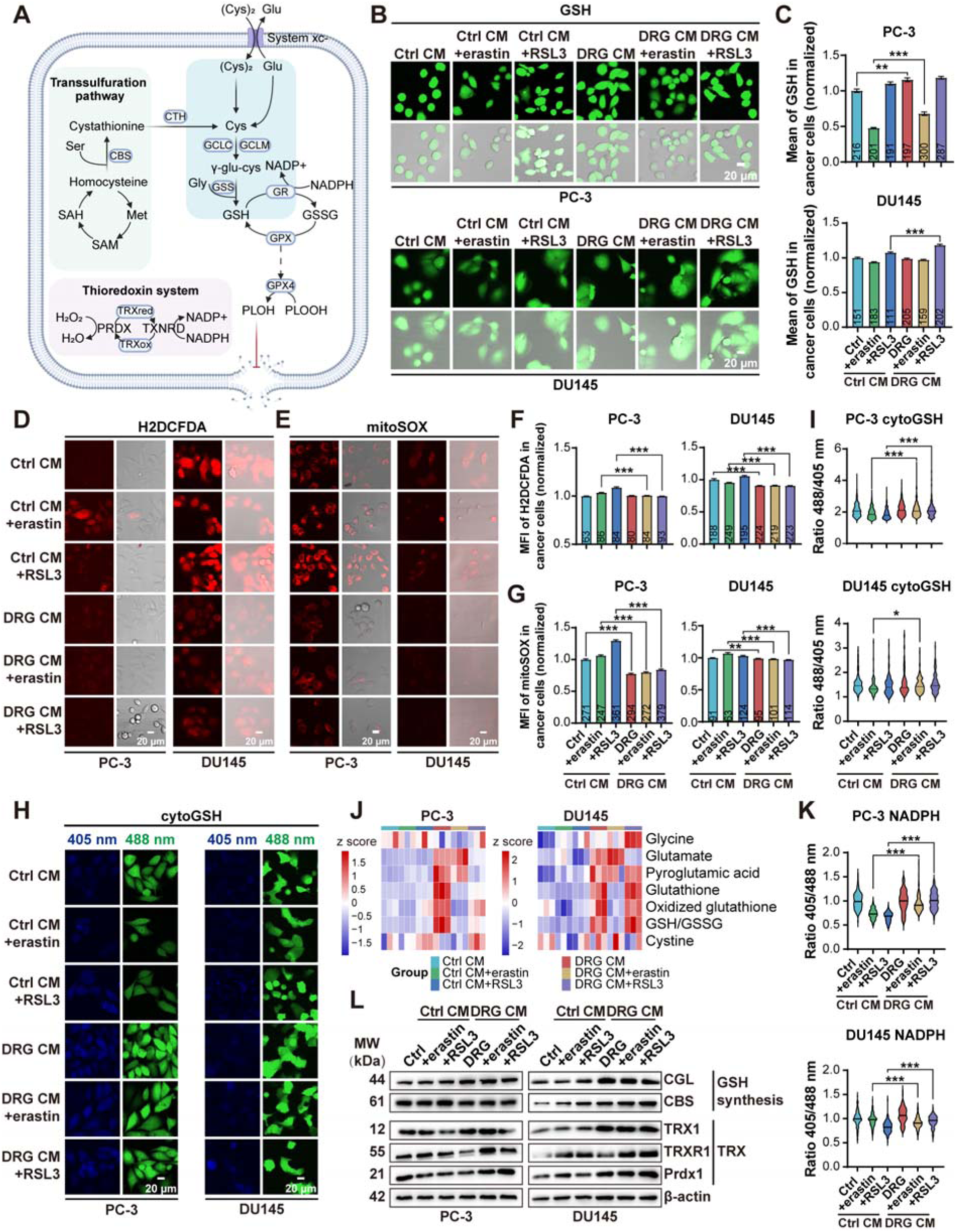
DRG sensory nerves confer ferroptosis resistance via regulating redox homeostasis. (A) Schematic of core antioxidant systems (transsulfuration, GSH, thioredoxin). (**B and C**) GSH levels by monobromobimane fluorescence in PC-3/DU145 cells treated with DRG-CM plus ferroptosis inducers (n = 3). Scale bar, 20 μm. (**D to G**) Cellular and mitochondrial ROS levels (H2DCFDA, MitoSOX). Representative images and quantification. Scale bars, 20 μm. (**H and I**) Dynamic GSH monitoring with Grx1-roGFP2 biosensor. Scale bars, 20 μm. (**J**) LC-MS quantification of glutathione synthesis metabolites (n = 3). (**K**) NADPH dynamics via iNap1 biosensor (405/488 nm ratio, n = 3). (**L**) Western blot of GSH synthesis and thioredoxin pathway proteins (n = 3). Data represent mean ± SEM (C, F to I, and K). Statistical analysis: Kruskal-Wallis test followed by Dunn’s multiple comparisons (C, F to I, and K). \**P* < 0.05, \*\**P* < 0.01, \*\*\**P* < 0.001.

In PC-3 and DU145 cells co-cultured with DRG neurons, we analyzed metabolites of the glutathione biosynthetic pathway by liquid chromatography-mass spectrometry (LC-MS), revealing significant enrichment of glycine, glutamate, pyroglutamate, and cystine (Figure 3A and 3J). The GSH/GSSG ratio was markedly elevated, confirming enhanced antioxidant capacity. Western blot analysis also demonstrated upregulation of rate-limiting glutathione synthesis enzymes, including cystathionine β-synthase (CBS) and glutamate-cysteine ligase (GCL) (Figure 3L), indicating activation of the transsulfuration and glutathione biosynthetic pathways. In addition to direct biosynthetic processes, NADPH also provides essential reducing power for glutathione regeneration and ROS detoxification. Cells expressing the NADPH biosensor iNap revealed that DRG co-culture significantly increased the NADPH/NADP^+^ ratio (Figure 3K), highlighting the contribution of this reducing equivalent to sustained antioxidant defense. Consistently, DRG co-culture upregulated multiple components of the thioredoxin (TRX) pathway under oxidative stress, including TRX1 (direct ROS scavenger), TRXR1 (maintains reduced TRX), and peroxiredoxin 1 (Prdx1, peroxide detoxification), which further diverts electron flux from NADPH to maintain a reducing environment^[41]^ (Figure 3L). Collectively, these findings suggest that neural-mediated metabolic reprogramming, through enhanced NADPH production and glutathione biosynthesis, confers robust oxidative stress resistance that may drive therapeutic resistance in advanced prostate cancer.

### Nociceptive nerves enhance glycolytic flux to support redox homeostasis

Glycolysis, the pentose phosphate pathway, one-carbon metabolism, and transsulfuration pathway form an interconnected metabolic network that supports biosynthesis and maintains cellular redox homeostasis. Alterations in glucose flux regulate NADPH production, glutathione recycling, and mitochondrial pyruvate utilization through rate-limiting enzymes, including hexokinase (HK), phosphofructokinase (PFK), glyceraldehyde-3-phosphate dehydrogenase (GAPDH), and pyruvate kinase M2 (PKM2), thereby affecting mitochondrial ROS generation^[42, 43]^. To investigate how neuronal signaling regulates tumor redox homeostasis, we performed integrated metabolomic and transcriptomic analyses on PC-3 and DU145 cells with or without DRG co-culture under ferroptosis stress (Figure 4A). Metabolomic profiling revealed significant metabolite changes in DRG co-cultured tumor cells (Figures 4B and S5A). Functional enrichment of the top 50 upregulated metabolites (Figure S5B) and Small Molecule Pathway Database (SMPDB) validation demonstrated marked glycolytic metabolite accumulation under neural co-culture, indicating pathway activation (Figures 4C and S5C).

**Figure 4.**
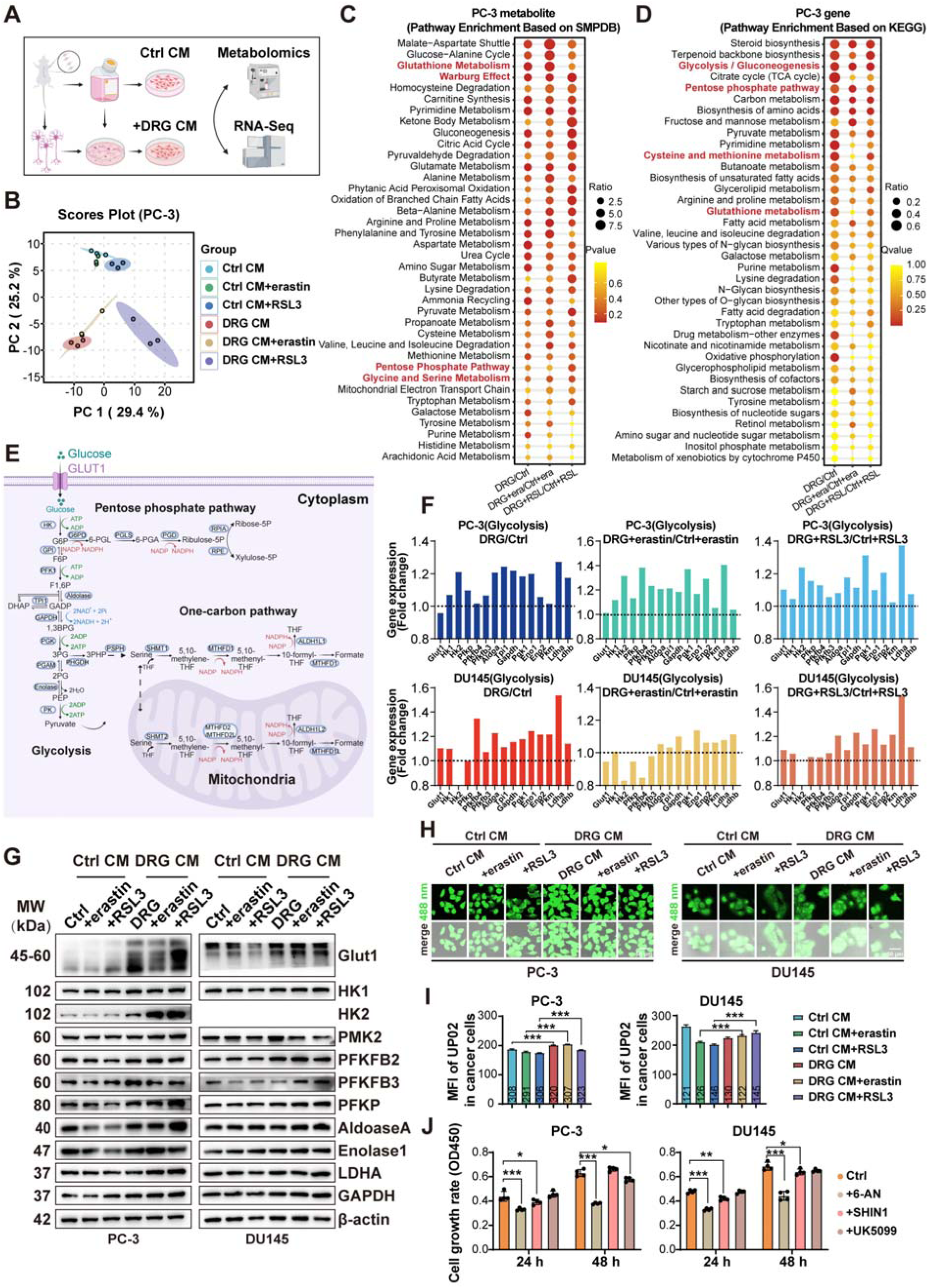
DRG neurons enhance glycolytic flux to support redox homeostasis. (**A**) Workflow for integrated metabolomics and transcriptomics. (**B**) PLS-DA score plot revealing distinct metabolic profiles across treatment groups in PC-3 cells (n = 3 per group). (**C and D**) Pathway enrichment of metabolites (C, SMPDB) and genes (D, KEGG). Bubble size: enrichment ratio; color: P-value (C), Q-value (D). (**E**) Schematic of glucose metabolism network encompassing pentose phosphate pathway and one-carbon metabolism branches. (**F and G**) Differential expression of glycolytic enzymes in prostate cancer cells at the mRNA (F, log fold change > 1) and protein (G) levels following DRG-CM versus Ctrl-CM treatment, with or without ferroptosis induction (n = 3). (**H and I**) Glucose uptake via UP02 probe in PC-3/DU145 cells (n = 3). (**J**) Cell viability with metabolic inhibitors: SHIN1 (one-carbon metabolism), 6-AN (G6PD), UK5099 (pyruvate carrier) (n = 4). Data represent mean ± SEM (I and J). Statistical analyses: one-way ANOVA with Tukey’s post hoc test (J) or Kruskal-Wallis test with Dunn’s multiple comparisons (I). \**P* < 0.05, \*\**P* < 0.01, \*\*\**P* < 0.001.

Beyond glycolysis, neuronal stimulation may induce coordinated activation of multiple glycolytic branch pathways, particularly the PPP and one-carbon metabolism,which provide reducing equivalents and biosynthetic precursors for antioxidant defense^[44]^. This metabolic reprogramming was more pronounced under RSL3 challenge than erastin treatment, with DRG stimulation inducing substantially more differentially expressed genes (Figures S6B and S6C). Integrated transcriptomic and metabolomic analyses consistently revealed upregulation of redox homeostasis pathways involved in glucose metabolism, PPP, one-carbon metabolism, and glutathione metabolism (Figures 4D and S6D-S6J), demonstrating that neuronal signaling orchestrates metabolic adaptation to enhance oxidative stress tolerance and ferroptosis resistance.

To validate computational predictions, we assessed glycolytic pathway activation under neural influence (Figure 4E). Under both erastin- and RSL3-induced ferroptotic stress, DRG-CM significantly increased GLUT1 expression at the transcript (Figure 4F) and protein levels (Figure 4G) compared with the corresponding Ctrl-CM groups. Consistent with enhanced glycolytic activity, UP02 assays revealed increased glucose uptake in DRG-CM-treated tumor cells relative to their respective controls (Figures 4H–4I). Key glycolytic enzymes (HK1, HK2) showed marked upregulation particularly during erastin or RSL3 challenge (Figure 4G). Metabolomic profiling revealed glycolytic metabolite accumulation (Figure S5D), while Pyronic and Laconic biosensors revealed increased intracellular pyruvate and lactate levels in neuron-stimulated tumor cells (Figure S5E). Increased lactate secretion, reflected by extracellular acidification, further confirmed enhanced glycolytic flux (Figure S5E). Consistent with enhanced glycolysis, medium acidification confirmed increased lactate secretion (Figure S5F).

To assess the functional significance of glycolysis, we inhibited glucose utilization with 2-deoxy-D-glucose (2-DG, 1 mM). DRG-conditioned medium significantly promoted tumor cell proliferation at both 24 and 48 h, whereas 2-DG completely abolished this effect (Figure S5G), demonstrating that the pro-tumorigenic activity of DRG-derived factors depends on glucose uptake and glycolytic metabolism.

Given the prominent activation of glycolytic branch pathways, we next dissected their contributions to DRG-mediated ferroptosis resistance using inhibitors of serine metabolism (SHIN1), the PPP (6-aminonicotinamide, 6-AN), and mitochondrial pyruvate transport (UK5099). Among these interventions, PPP inhibition by 6-AN completely eliminated the protective effect of DRG-conditioned medium against RSL3-induced ferroptosis, whereas inhibition of serine metabolism produced only partial sensitization (Figure 4J). These findings identify the PPP as the dominant metabolic pathway through which sensory neurons enhance ferroptosis resistance, highlighting NADPH production as a critical determinant of tumor cell survival under oxidative stress.

### Nociceptive nerves sustain tumor redox balance through CGRP–RAMP1 axis

To identify the key regulatory mechanisms by which sensory neurons promote tumor growth and maintain redox homeostasis, we scrutinized bioactive factors secreted by DRG neurons. Upon being activated, the neuropeptides, nucleic acids, and metabolites that are locally released from innervating nerves exert direct effects on target tumor cells^[45, 46]^. We found that heat inactivation substantially abolished the pro-proliferative activity of DRG-CM, whereas DNase and RNase treatment had minimal effect (Figure 5A), suggesting that protein components are primary mediators of DRG-induced tumor growth and oxidative stress resistance.

**Figure 5.**
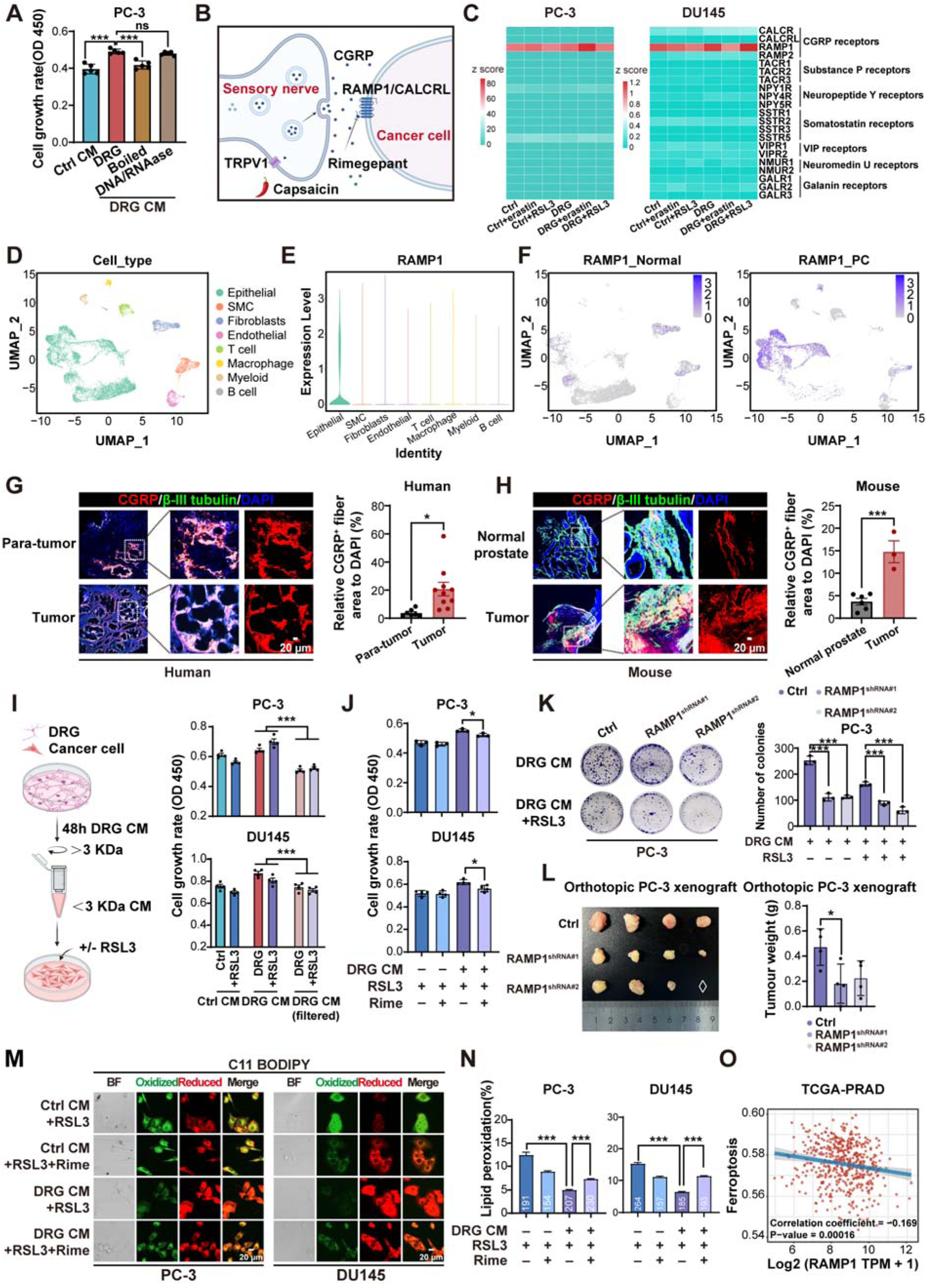
DRG neurons confer ferroptosis resistance via CGRP/RAMP1 axis. (**A**) Cell viability assessment by CCK-8 assay in PC-3 and DU145 cells treated with: DRG-conditioned medium (DRG-CM), heat-inactivated DRG-CM (100°C, 7 min), or DNase/RNase-pretreated DRG-CM (1 U/mL, 37°C, 2 h) (n = 5). (**B**) Structural model of CGRP binding to its heterodimeric receptor complex CALCRL-RAMP1. (**C**) Hierarchical clustering of neuropeptide receptor expression from RNA-seq (n = 3). (**D**) UMAP visualization of 16,893 cells from prostate cancer and normal prostate tissues (n = 16) using Male Health Atlas platform, revealing eight major cell clusters. Each dot represents a single cell colored by cell type. (**E**) Violin plot showing RAMP1 expression distribution across cell populations. (**F**) UMAP visualization of RAMP1 expression in normal prostate versus prostate cancer tissues. (**G and H**) CGRP nerve staining in human (G, n = 3) and mouse (H, n = 6) prostate tumors versus normal tissues. Scale bars, 20 μm. (**I**) Ultrafiltration of DRG-CM and growth assays in PC-3 and DU145 cells (n = 4). (**J and K**) Functional validation of CGRP–RAMP1 signaling: rimegepant blockade of DRG-CM-induced proliferation (J, n = 4) and reduced colony formation in RAMP1-knockdown cells under ferroptosis stress (K, n = 3). (**L**) Orthotopic xenograft analysis of tumor burden in control versus shRAMP1 PC-3 cells (n = 4 mice/group). Diamond symbols indicate tumor-free mice. (**M and N**) C11-BODIPY imaging of PC-3 and DU145 cells showing that rimegepant restores lipid peroxidation suppressed by DRG-CM under RSL3 treatment. Representative images (M) and quantification of oxidized/reduced ratios (N) (n = 3). Scale bars, 20 μm. (**O**) Spearman correlation between RAMP1 expression and ferroptosis pathway activity in TCGA-PRAD cohort (n = 498). Data represent mean ± SEM (A, G-H, I-L, and N). Statistical analyses: one-way ANOVA with Tukey’s post hoc test (A and I-L) or Kruskal-Wallis test with Dunn’s multiple comparisons (N); unpaired t-test (G and H). \**P* < 0.05, \*\**P* < 0.01, \*\*\**P* < 0.001.

Given that sensory nerve terminals release multiple neuropeptides, we next profiled neuropeptide receptor expression in prostate cancer cells. Interestingly, among candidate receptors, PC-3 and DU145 cells exhibited strong expression of RAMP1, an essential component of the calcitonin gene-related peptide (CGRP) receptor complex, whereas most neurotransmitter and neuroactive ligand receptors were minimally expressed or undetectable (Figure 5C). Importantly, Pan-cancer TCGA and GEO (GSE46602^[47]^) data analysis revealed significantly elevated RAMP1 expression in prostate cancer versus adjacent tissue (Figures S7A-S7C), with expression positively correlating with Gleason score (Figure S7D). CALCRL, the other CGRP receptor component, showed coordinated expression with RAMP1 (Figure S7E), suggesting functional relevance of this signaling axis. Based on the Male Health Atlas platform for single-cell transcriptomic visualization^[48]^, we found RAMP1 expression restricted to tumor epithelial cells, with minimal expression in immune or other epithelial cells and near absence in normal prostate tissue (Figure 5D-5E). Similar findings were also observed in GSE141445^[49]^ (Figures S8A-S8C) and GSE137829^[50, 51]^ datasets (Figures S8D-S8F): RAMP1 was highly enriched in malignant epithelium, while CALCRL was primarily localized to vascular endothelium. These observations suggest that epithelial RAMP1 may represent a tumor-selective therapeutic target in prostate cancer. Although prostate cancer cells also expressed detectable adrenergic and cholinergic receptors (Figure S7F), we focused on the CGRP-RAMP1 axis because of its specific association with nociceptive sensory nerves.

To confirm CGRP^+^ nociceptive nerves innervation, we immunostained and found a significantly greater infiltration in human and mouse prostate tumors than in normal tissue (Figures 5G-5H), indicating their functional involvement in the tumor microenvironment. To validate CGRP as the active component in DRG-CM, we next used a 3-kDa molecular weight cutoff filtration to remove large molecules, including CGRP. The filtered medium lost its ability to promote cancer cell proliferation or protect against RSL3-induced oxidative stress (Figure 5I), indicating CGRP and its receptor complex RAMP1/CALCRL drive tumor cell survival and progression.

To directly validate the functional importance of CGRP–RAMP1 signaling, we pharmacologically blocked CGRP receptors using Rimegepant, an FDA-approved CGRP receptor antagonist clinically used for migraine treatment^[52]^. Rimegepant selectively impaired DRG-CM-induced proliferation without affecting basal tumor cell growth (Figure 5J and Figure S9A). Similar results were obtained following RAMP1 silencing using siRNA or shRNA (Figures 5K and S9B–S9D). Importantly, RAMP1-deficient xenograft mice exhibited significantly reduced tumor growth and burden in vivo (Figures 5L and S9E-S9F), demonstrating that CGRP–RAMP1 signaling is required for prostate tumor progression.

We next investigated whether the CGRP–RAMP1 axis regulates oxidative stress responses and metabolic adaptation. Pharmacological inhibition or knockdown of RAMP1 resulted in marked accumulation of lipid peroxides (Figures 5M-5N), elevated intracellular Fe^2+^ (Figures S9G-S9H), and loss of mitochondrial membrane potential (Figures S9I-9J), indicating increased oxidative stress and ferroptotic vulnerability. Disruption of CGRP/RAMP1 signaling also impaired the metabolic benefits conferred by DRG-CM, including reduced glucose uptake (Figures S9K–S9L), decreased expression of glycolytic enzymes (Figures S9M and S9O), and downregulation of the antioxidant proteins PRDX1, TRX1, and TRX2 (Figures S9N and S9P), suggesting broad suppression of cellular antioxidant defense programs. Together, these findings support a critical role for the CGRP–RAMP1 signaling axis in sustaining metabolic adaptation and redox homeostasis in tumor cells.

To validate RAMP1-mediated metabolic reprogramming *in vivo*, we performed targeted metabolomics on orthotopic RAMP1-knockdown xenografts (Figures S10A–S10D). Despite metabolic heterogeneity among tumors, pathway-level analyses consistently revealed suppression of glutathione metabolism, pentose phosphate pathway activity, glycolysis, and Warburg-associated metabolic signatures following RAMP1 depletion (Figures S10E–S10F). These findings closely mirrored our *in vitro* observations and support a role for RAMP1 in sustaining glycolytic and antioxidant metabolism in prostate tumors.

Consistent with the experimental data, bioinformatic analyses of TCGA-PRAD cohorts showed that high RAMP1 expression was negatively associated with lipid peroxidation signatures (Figure 5O) and positively associated with glutathione and one-carbon metabolism (Figures S10G– S10H). Similarly, CALCRL expression correlated with glycolysis, glycogenesis, and pentose phosphate pathway activity (Figures S10I–S10J), further linking CGRP receptor signaling to metabolic adaptation.

To determine whether CGRP alone is sufficient to recapitulate these effects, we supplemented exogenous rhCGRP in a defined basal medium (Figure S11A). This reconstructed medium effectively protected PC-3 and DU145 cells from RSL3-induced death (Figure S11B). Mechanistically, rhCGRP significantly reduced intracellular Fe^2+^ (Figure S11C), promoted glucose uptake (Figure S11D), and upregulated glycolytic enzymes HK1 and PFKP under RSL3 stress (Figure S11E). Consistently, TCGA-PRAD analysis showed CALCA (encoding CGRP) expression positively correlated with glycolysis and glutathione metabolism (Figure S11F). Collectively, these data further support a role for CGRP signaling in promoting metabolic adaptation and resistance to ferroptotic stress in prostate cancer cells.

Given neuronal activity states, we briefly activated DRG with capsaicin, which promotes CGRP release. Capsaicin-stimulated DRG-CM showed equal or superior antioxidant protection compared to unstimulated controls (Figures S11G-S11Q), demonstrating that capsaicin enhances DRG CGRP secretion^[9]^ and antioxidant function, further increasing prostate cancer oxidative damage resistance. Collectively, we reveal that the CGRP-RAMP1 signaling axis maintains prostate cancer antioxidant capacity by regulating cellular redox balance and metabolic homeostasis, representing a critical protective mechanism promoting tumor growth and progression during treatment.

### RAMP1 coordinates with SLC2A1 and SLC3A2 to maintain cellular redox homeostasis

We previously found DRG markedly upregulates GLUT1 (SLC2A1, Figure 4G) and SLC3A2 (Figure 2Q). GLUT1 drives glycolytic glucose uptake, whereas SLC3A2 (CD98hc) pairs with SLC7A11 (xCT) to form system xc−, a cystine/glutamate antiporter dimer critical for cysteine homeostasis and glutathione synthesis, key processes supporting tumor growth, progression, metastasis, and multidrug resistance^[53]^. Based on these findings, we next investigated how the CGRP/RAMP1 axis regulates GLUT1 and SLC3A2 to coordinately enhance glycolytic flux and antioxidant defense.

Using AlphaFold3, we predicted multiple RAMP1 interfaces with GLUT1 and SLC3A2 (Figures 6A-6B). Co-immunoprecipitation experiments confirmed physical interactions between RAMP1 and these metabolic transporters (Figure 6C). Analysis of the TNMplot database showed strong positive Spearman correlations between RAMP1 expression and both SLC2A1 and SLC3A2 in patient prostate cancer samples (Figure 6D), suggesting functional coordination. To determine whether RAMP1 activation promotes membrane localization of GLUT1 and SLC3A2, we examined their distribution in DRG-CM-treated cancer cells, which showed significantly increased membrane expression (Figures 6E and 6G). Consistently, high nerve density tumor regions also showed elevated GLUT1 membrane expression *in vivo* (Figure 6F), indicating that the nociceptive sensory nerve innervation enhances tumor glucose and cystine uptake through CGRP-RAMP1 signaling.

**Figure 6.**
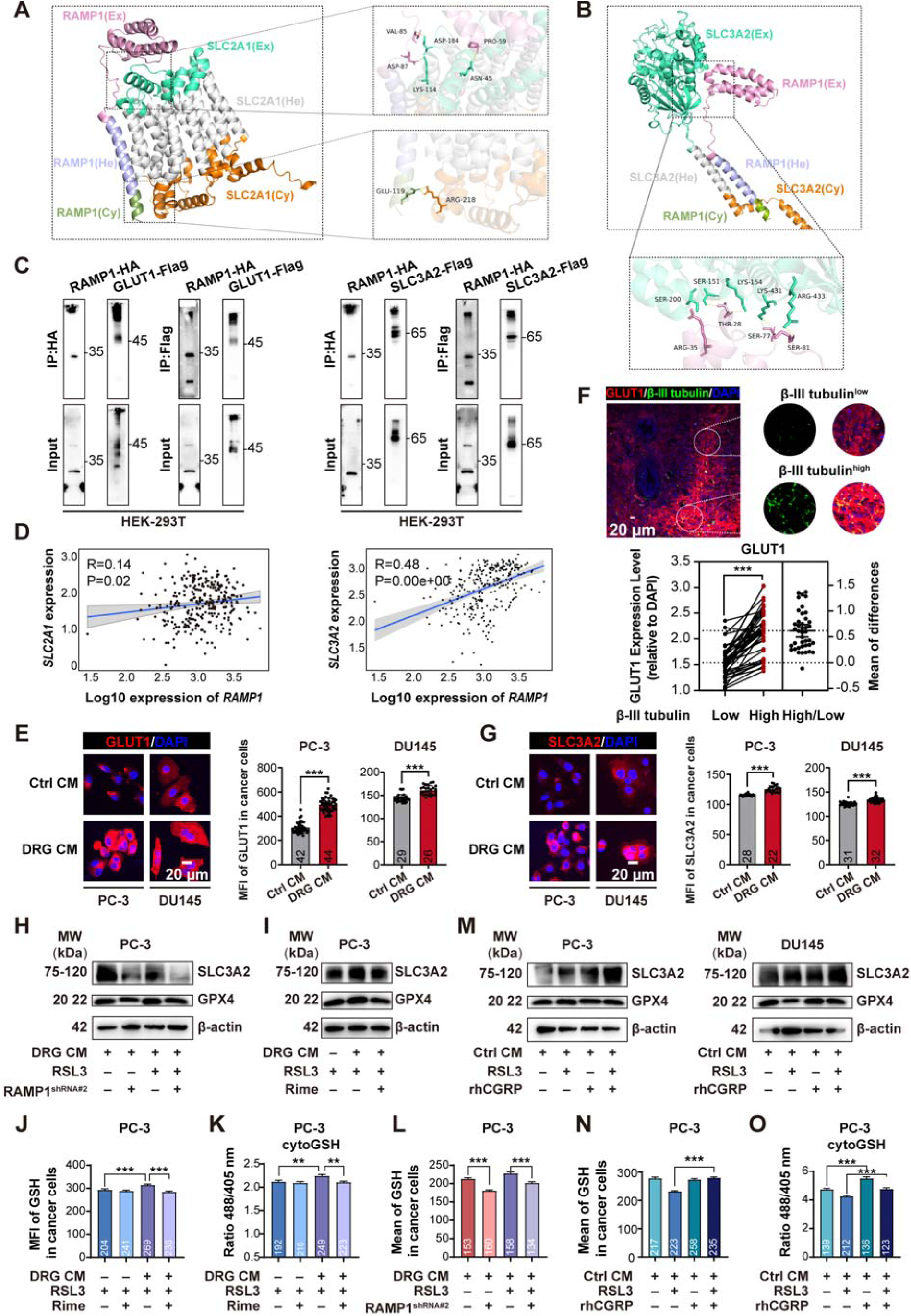
RAMP1 interacts with SLC2A1 and SLC3A2 to synergistically enhance anti-ferroptotic effects. (**A and B**) Molecular docking of RAMP1 with SLC2A1 (A) and SLC3A2 (B). (**C**) Co-immunoprecipitation validating RAMP1 interactions with GLUT1 and SLC3A2. (**D**) Spearman correlation of RAMP1 with SLC2A1/SLC3A2 in prostate cancer. (**F**) Immunofluorescence analysis of GLUT1 protein distribution in PC-3 prostate tumors relative to nerve fiber density (n = 4). (**E, G**) Membrane localization of GLUT1 (E) and SLC3A2 (G) with DRG-CM treatment (n = 3). Scale bar, 20 μm. (H and I) SLC3A2/GPX4 expression with RAMP1 knockdown (**H**) or rimegepant treatment (**I**) (n = 3). (J to L) GSH levels via monobromobimane (**J-K**) and Grx1-roGFP2 (L) with RAMP1 inhibition (n = 3). (M to O) rhCGRP stimulation effects on SLC3A2/GPX4 (M) and GSH levels (N-O, n = 3). Data represent mean ± SEM (E, G, and J-O). Statistical analyses: paired two-tailed Student’s t-test (F); Mann-Whitney test (E and G); Kruskal-Wallis test with Dunn’s multiple comparisons (J-O). \**P* < 0.05, \*\**P* < 0.01, \*\*\**P* < 0.001.

Functionally, Rimegepant or RAMP1 knockdown reduced SLC3A2 levels (Figures 6H-6I), leading to decreased intracellular GSH (Figures 6J-6L and S12A-S12F) and significant mitochondrial ROS accumulation (Figures S12K-S12N), and downregulated GPX4 (Figures 6H-6I), indicating SLC3A2 dependent redox balance. Conversely, exogenous rhCGRP significantly upregulated SLC3A2 expression (Figure 6M), elevated GSH (Figures 6N-6O and S12G-S12J), lowered ROS accumulation (Figures S12O-S12P), and increased GPX4 expression (Figure 6M), confirming the CGRP-RAMP1 axis alleviates oxidative stress and enhances tumor cell survival through GSH metabolism regulation.

Collectively, CGRP-RAMP1 directly interacts with and stabilizes GLUT1 and SLC3A2 at the membrane, synergistically enhancing glucose metabolism and glutathione synthesis to reshape metabolic adaptability and drug resistance in prostate cancer.

### Disrupting cancer-nociceptor crosstalk potentiates ferroptosis-induced tumor regression

Nociceptive sensory nerves sustain tumor metabolism via CGRP/RAMP1 signaling, enhancing glucose uptake and GSH synthesis to confer therapeutic resistance. To disrupt this neural-tumor metabolic feedback, we targeted both neural signaling and redox metabolism using the selective RAMP1 receptor antagonist BIBN-4096 (5 mg/kg, i.p., alternate days) combined with ferroptosis inducer RSL3 (100 mg/kg, i.p., daily) in orthotopic tumor models, to assess therapeutic sensitivity (Figure 7A). While RSL3 alone showed minimal efficacy, BIBN-4096 effectively suppressed tumor progression, and their combination produced marked synergistic tumor inhibition (Figures 7B-7C and S13A-S13B) without weight loss (Figure S13C) or organ toxicity (Figure S13D), indicating favorable drug tolerability. Unexpectedly, the intraperitoneal injection of RSL3 increased TRPV1^+^ sensory innervation despite its stress-inducing nature on both neurons and tumor, whereas BIBN-4096 significantly reduced TRPV1^+^ density (Figures 7D and S13E), correlating with tumor suppression. Given that RSL3 failed to reduce tumor burden yet increased neural density, we next examined recurrent tumor models with inferior prognosis. Compared with primary tumors, recurrent models displayed pronounced TRPV1^+^ sensory nerve expansion and reduced TH^+^and VAChT^+^fibers (Figures 7E-7F). This selective TRPV1^+^ nerve enrichment suggests that surgery-induced neural plasticity may drive tumor recurrence and malignant progression. Mechanistically, we found that the BIBN-4096/RSL3 combination achieved synergistic antitumor effects by targeting the nerve-metabolism coupling and significantly downregulating GLUT1 (Figures 7G-7H), SLC3A2 (Figures 7I-7J), and G6PD (Figures S13F-S13G). This coordinated suppression disrupted glucose utilization, GSH synthesis, and NADPH generation, thereby collapsing tumor redox homeostasis and potentiating ferroptosis.

**Figure 7.**
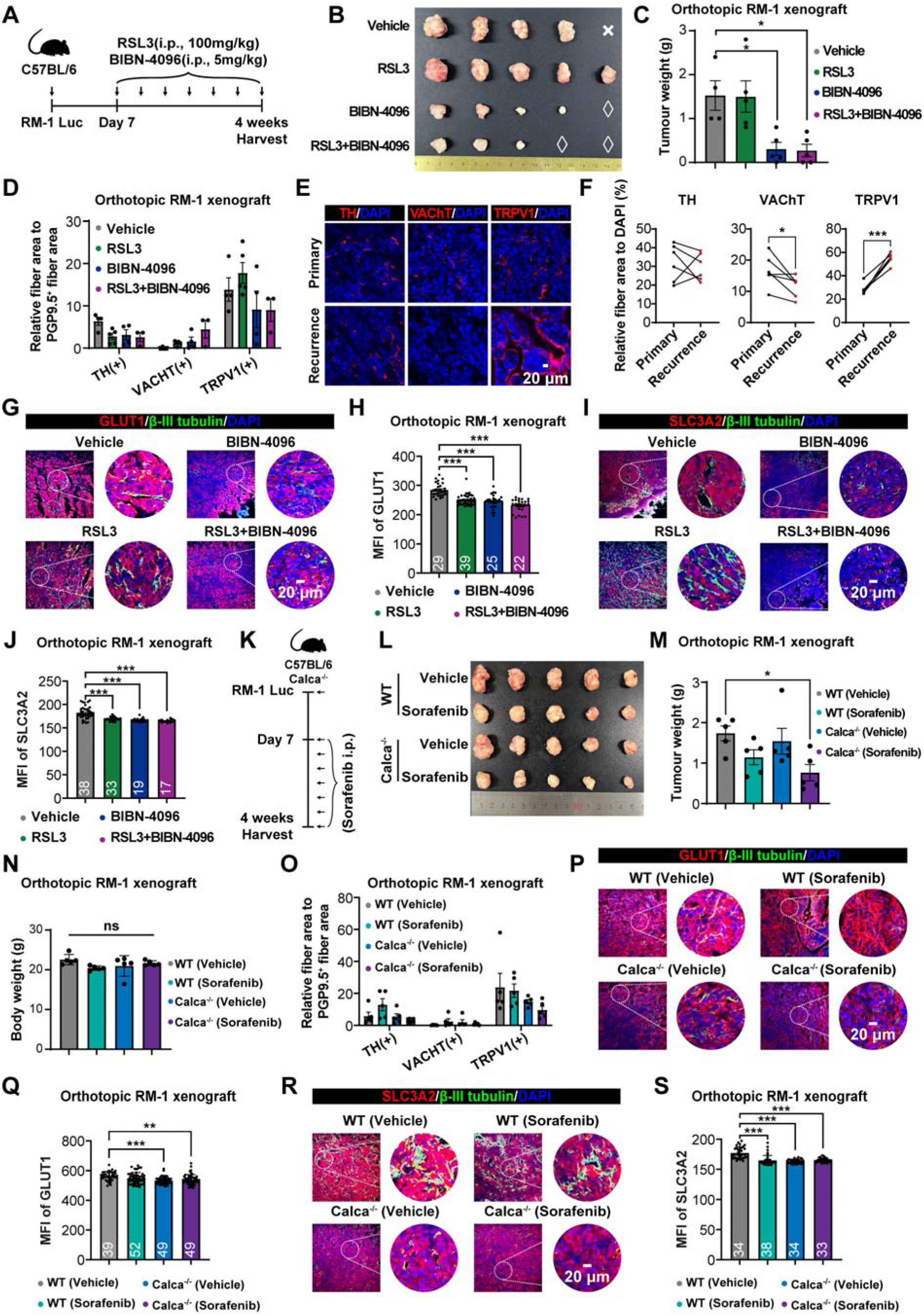
Disrupting cancer-nociceptor crosstalk potentiates ferroptosis-induced tumor regression. (**A to C**) RSL3/BIBN-4096 combination therapy in orthotopic RM-1 model. Tumor volume (B) and weight (C) shown (n = 5). Crosses indicate mice that died before the endpoint; diamonds: tumor-free mice. (**D**) Nerve density quantification post-treatment (n = 5). (**E and F**) Neuronal subtypes in primary versus recurrent tumors (n = 6/group). Scale bar, 20 μm. (**G to J**) GLUT1 (G and H) and SLC3A2 (I and J) localization in RM-1 tumors under treatments. Scale bars, 20 μm. (**K**) Experimental workflow for sorafenib treatment in Calca^−/−^ tumor-bearing mice. (**L to N**) Sorafenib treatment in Calca^−/−^ mice. Tumor volume (L), weight (M), and body weight (N) shown (n = 5/group). (**O**) Nerve density with sorafenib treatment (n = 5). (**P to S**) GLUT1 (P-Q) and SLC3A2 (R-S) expression with sorafenib (n = 5). Scale bar, 20 μm. Data represent mean ± SEM (C, D, H, J, M-O, Q, and S). Statistical analyses: one-way ANOVA with Tukey’s post hoc test (C, D, and M-O) or Kruskal-Wallis test with Dunn’s multiple comparisons (H, J, Q, and S); paired two-tailed Student’s t-test (F). \**P* < 0.05, \*\**P* < 0.01, \*\*\**P* < 0.001.

To validate the combination strategy and functional role of CGRP, we established orthotopic prostate tumors in Calca^-/-^ mice (Figures 7K and S13H). Compared with wild-type controls, Calca deficiency showed a trend toward reduced tumor burden at 4 weeks post-implantation; however, this difference did not reach statistical significance due to inter-individual variability (Figures 7L– 7M and S13I–S13J). More importantly, combining sorafenib, an applicable clinical ferroptosis inducer, and a multi-kinase inhibitor showed enhanced therapeutic efficacy in the CGRP-deficient background (Figures 7L-7M and S13I-S13J) without weight loss (Figure 7N) or organ toxicity (Figure S13K). In Calca^−/−^ mice, Sorafenib also decreased TRPV1+ nerve innervation (Figures 7O and S13L), further linking neural suppression to tumor regression. Moreover, sorafenib downregulated GLUT1 (Figures 7P-7Q), SLC3A2 (Figures 7R-7S), and G6PD (Figures S13M-S13N), confirming that concurrent neural and metabolic inhibition synergistically disrupts tumor redox adaptation and survival.

## DISCUSSION

Metabolic plasticity is a hallmark of cancer that enables tumor cells to adapt to nutrient stress and sustain proliferation, survival, and invasion. Beyond supporting bioenergetic and biosynthetic demands, cancer cells actively reprogram metabolic pathways to maintain redox homeostasis and promote therapeutic resistance^[54]^. Notably, the Warburg effect, which initially established the classical tumor metabolic reprogramming paradigm, has long been regarded as an autonomous metabolic adaptation driven by intrinsic genetic alterations. In contrast, our study reveals that neural signals in the tumor microenvironment function as exogenous drivers that initiate and reinforce tumor detoxifying metabolism, a role that has not been previously appreciated. We demonstrated that CRPC progression is closely tied to neural-driven metabolic regulation in both *in vitro* neural co-culture experiments and *in vivo* xenograft models. Specifically, nociceptive inputs significantly enhanced glycolytic activity in CRPC cells, accompanied by suppression of oxidative phosphorylation and activation of NADPH-glutathione-dependent antioxidant pathways. Functional studies of CGRP-RAMP1 further show that this receptor is essential for maintaining high glycolytic flux and transsulfuration-mediated antioxidant defense, which significantly enhances tumor cell survival under oxidative stress. These results provide compelling evidence that the neural-driven Warburg effect is not merely an *in vitro* phenomenon, but rather a stable regulatory mechanism within the *in vivo* tumor microenvironment, metabolically associated with the prognosis of CRPC.

Clinically, prostate cancer is the second most prevalent malignancy among men worldwide. Yet nearly all patients receiving androgen deprivation therapy (ADT) ultimately develop drug-resistant CRPC. Our results reveal a biphasic metabolic adaptation to conventional ADT: short-term treatment (3-5 months) suppresses glycolysis, glutathione metabolism, and the pentose phosphate pathway, thereby restraining tumor growth. In comparison, prolonged ADT (12 months) fails to function and elicits compensatory reactivation of these pathways, aligning with the metabolic features of therapy resistance. Thus, metabolic dysregulation appears to be a key driver of castration resistance. Notably, these observations were primarily derived from analysis of the GSE8702 dataset, which models the adaptive evolution of prostate cancer cells during prolonged androgen deprivation. Although long-term ADT-treated LNCaP cells exhibit androgen-independent growth and transcriptional programs characteristic of castration resistance, this system cannot fully recapitulate the cellular diversity and microenvironmental complexity of clinical mCRPC. Consequently, our evidence of metabolic adaptations associated with the acquisition of castration resistance may not be a necessary definitive feature of all mCRPC tumors. Future validation in patient-derived samples and clinically relevant model systems will be important to establish the broader applicability of these observations.

Beyond metabolic rewiring, we found ADT also reshapes the neural microenvironment. Compared with untreated prostate tumors, CRPC tissues exhibit markedly increased sensory innervation and a modest increase in sympathetic and parasympathetic fibers, suggesting a coordinated pro-tumorigenic activity of multiple neuronal subtypes. However, histological analyses reveal the selective expansion of TRPV1^+^ sensory nerves in relapsed CRPC, accompanied by the regression of TH^+^ sympathetic and VAChT^+^ parasympathetic fibers, indicative of a treatment-induced longitudinal neurotype remodeling. This may involve the direct transdifferentiation to sensory neurons or the selective recruitment of nociceptive fibers. Additionally, tumor excision-associated signaling may stimulate sensory axon regeneration, further designating neuron type in recurrent tumors.

Previous studies have considerably identified associations between autonomic nerves and prostate cancer, including the effects of sympathetic and parasympathetic nerves on cancer cell proliferation, migration, and angiogenesis^[55, 56]^. In contrast, systematic understanding of sensory nerve function in tumors remains limited. Our study identified that sensory nerve infiltration promotes tumor proliferation, providing a mechanistic explanation for the poor prognosis observed in patients with high nerve density. The mechanism may involve multiple synergistic aspects. First, we found that sensory neurons confer high glycolytic activity to tumor cells, accompanied by suppression of oxidative phosphorylation to reduce mitochondrial ROS production, as well as enroute to glutathione metabolism, NADPH synthesis, and TRX1-related antioxidant pathways. Such metabolic shifts effectively enhance cellular reducing capacity and protect against oxidative stress-induced death. Second, regarding immune suppression, sensory nerve signals can directly modulate immune activity^[9, 57]^ or indirectly enable tumors to evade immune surveillance by altering the glucose and lipid metabolism of immune cells. Within the prostate tumor, however, we observed extensive nerve–tumor interfaces, suggesting that direct neural engagement predominates and may outweigh nerve–immune interactions in cold tumors with sparse immune infiltration. Finally, as the most potent vasodilator, CGRP may facilitate tumor expansion in hypoxic, nutrient-deprived environments by improving local perfusion and nutritional supply through nerve-vascular units.

A major challenge in cancer therapy is that most tumors eventually recur as subpopulations acquire a reversible drug-refractory phenotype^[58]^, and upregulate drug resistance in prostate cancer. Although CRPC cells are initially sensitized to ferroptosis-induced death (e.g., enzalutamide induces ferroptosis by downregulating SLC7A11^[59]^), the presence of DRG markedly enhances their survival under RSL3 or erastin treatment. These findings underscore that, in the *in vivo* setting, where chemotherapeutic agents poorly penetrate into the tumor parenchyma, tumors may hijack nerve fibers extending from distant neuronal cell bodies to gain metabolic protection. Our retrograde neural tracing experiments demonstrated that sensory nerve axons within prostate tumors can be traced back to the L5 DRG in the spinal column. Since DRGs are located behind the blood-nerve barrier, where sensory cell bodies are separated from drug exposure, they may continuously provide intermediate metabolites and regenerative support to tumor axons, forming a “neuro-metabolic supply axis” that sustains tumor survival.

Intriguingly, we show that CGRP binding to RAMP1 directly regulates the membrane localization of GLUT1 and SLC3A2, a drug resistance gene that controls SLC7A11 trafficking to the plasma^[60, 61]^, thereby enhancing glucose uptake and redox maintenance, an unreported mode of neuronal control over tumor metabolism. These insights motivate a combinatorial therapeutic strategy pairing the CGRP receptor antagonist BIBN-4096 (Olcegepant) with redox-disrupting agents such as RSL3 or sorafenib. Given that BIBN-4096 is FDA-approved for migraine treatment, its repurposing for CRPC is readily translatable. Consistently, CGRP-RAMP1 signaling to tumorigenesis in pancreatic^[62]^ and gastric cancers^[13]^, our data extend this axis to prostate cancer, where sensory neurons and tumor cells establish a metabolic symbiosis, forming a malignant “tumor-nerve coupling loop”. BIBN-4096 disrupts this circuitry, diminishing neuronal metabolic support and tumor burden. Remarkably, its combination with ferroptosis inducers yields synergistic antitumor effects, simultaneously impairing neurogenic signaling and enforcing oxidative cell death. This strategy offers a mechanistic and translational framework to overcome therapeutic resistance and advances the frontier of neuro-targeted therapies in prostate cancer.

## CONCLUSIONS

In conclusion, this study identifies nociceptive sensory nerves as key regulators of non-cell-autonomous metabolic adaptation and ferroptosis resistance in CRPC. Mechanistically, sensory nerves promote metabolic reprogramming through the CGRP/ RAMP1 axis, enhancing glucose uptake and glycolytic and pentose phosphate pathway activity while supporting cystine uptake and glutathione synthesis. These coordinated metabolic changes sustain NADPH production and glutathione-dependent antioxidant capacity, thereby maintaining redox homeostasis and limiting reactive oxygen species and lipid peroxidation under therapeutic stress. Importantly, pharmacological blockade of CGRP signaling and genetic deletion of Calca attenuate neural support and enhance the antitumor effects of ferroptosis-inducing agents in preclinical models. Together, these findings establish a sensory nerve–CGRP/RAMP1–metabolic reprogramming axis that links the tumor neural microenvironment to redox adaptation and ferroptosis resistance in CRPC. Targeting neural–tumor metabolic crosstalk in combination with ferroptosis-inducing therapies may represent a promising strategy for overcoming treatment resistance in CRPC and warrants further investigation in clinically relevant models.

## Ethics approval and consent to participate

The study protocol was approved by the ethics committee of National Cancer Center/Cancer Hospital, Chinese Academy of Medical Sciences and Peking Union Medical College (approval number:25/462-5408). The tissue samples were obtained with written informed consent was obtained from each patient to allow the use of his/her samples and data in research. The animal study was carried out in compliance with the guidance of the Animal Care Committee of Beihang University (approval number: BM20250321).

## Author contributions

Conceptualization: J.S., B.Z; Methodology: X.D., W.G; Investigation: J.S., C.Z., J.Z; Visualization: J.S., X.Y., R.L., T.R; Funding acquisition: B.Z; Supervision: Y.G., J.S., B.Z; Writing – original draft: J.S., C.Z., J.Z; Writing – review & editing: M.L., Y.G., J.S., B.Z.

## REFERENCES

[1] Finley L. What is cancer metabolism. Cell. 2023. 186(8): 1670–1688.

[2] Hanahan D, Weinberg RA. Hallmarks of cancer: the next generation. Cell. 2011. 144(5): 646–74.

[3] Boilly B, Faulkner S, Jobling P, Hondermarck H. Nerve Dependence: From Regeneration to Cancer. Cancer Cell. 2017. 31(3): 342–354.

[4] Zhao CM, Hayakawa Y, Kodama Y, et al. Denervation suppresses gastric tumorigenesis. Sci Transl Med. 2014. 6(250): 250ra115.

[5] Renz BW, Takahashi R, Tanaka T, et al. β2 Adrenergic-Neurotrophin Feedforward Loop Promotes Pancreatic Cancer. Cancer Cell. 2018. 33(1): 75–90.e7.

[6] Venkataramani V, Tanev DI, Strahle C, et al. Glutamatergic synaptic input to glioma cells drives brain tumour progression. Nature. 2019. 573(7775): 532–538.

[7] Venkatesh HS, Morishita W, Geraghty AC, et al. Electrical and synaptic integration of glioma into neural circuits. Nature. 2019. 573(7775): 539–545.

[8] Amit M, Takahashi H, Dragomir MP, et al. Loss of p53 drives neuron reprogramming in head and neck cancer. Nature. 2020. 578(7795): 449–454.

[9] Balood M, Ahmadi M, Eichwald T, et al. Nociceptor neurons affect cancer immunosurveillance. Nature. 2022. 611(7935): 405–412.

[10] Guillot J, Dominici C, Lucchesi A, et al. Sympathetic axonal sprouting induces changes in macrophage populations and protects against pancreatic cancer. Nat Commun. 2022. 13(1): 1985.

[11] Zhang Y, Lin C, Liu Z, et al. Cancer cells co-opt nociceptive nerves to thrive in nutrient-poor environments and upon nutrient-starvation therapies. Cell Metab. 2022. 34(12): 1999–2017.e10.

[12] Padmanaban V, Keller I, Seltzer ES, Ostendorf BN, Kerner Z, Tavazoie SF. Neuronal substance P drives metastasis through an extracellular RNA-TLR7 axis. Nature. 2024. 633(8028): 207–215.

[13] Zhi X, Wu F, Qian J, et al. Nociceptive neurons promote gastric tumour progression via a CGRP-RAMP1 axis. Nature. 2025. 640(8059): 802–810.

[14] Banh RS, Biancur DE, Yamamoto K, et al. Neurons Release Serine to Support mRNA Translation in Pancreatic Cancer. Cell. 2020. 183(5): 1202–1218.e25.

[15] Hoover G, Gilbert S, Curley O, et al. Nerve-to-cancer transfer of mitochondria during cancer metastasis. Nature. 2025.

[16] Rebello RJ, Oing C, Knudsen KE, et al. Prostate cancer. Nat Rev Dis Primers. 2021. 7(1): 9.

[17] Sandhu S, Moore CM, Chiong E, Beltran H, Bristow RG, Williams SG. Prostate cancer. Lancet. 2021. 398(10305): 1075–1090.

[18] Ahmad F, Cherukuri MK, Choyke PL. Metabolic reprogramming in prostate cancer. Br J Cancer. 2021. 125(9): 1185–1196.

[19] Liang J, Liao Y, Wang P, et al. Ferroptosis landscape in prostate cancer from molecular and metabolic perspective. Cell Death Discov. 2023. 9(1): 128.

[20] Stockwell BR. Ferroptosis turns 10: Emerging mechanisms, physiological functions, and therapeutic applications. Cell. 2022. 185(14): 2401–2421.

[21] Ghoochani A, Hsu EC, Aslan M, et al. Ferroptosis Inducers Are a Novel Therapeutic Approach for Advanced Prostate Cancer. Cancer Res. 2021. 81(6): 1583–1594.

[22] Li M, Chen X, Wang X, et al. RSL3 enhances the antitumor effect of cisplatin on prostate cancer cells via causing glycolysis dysfunction. Biochem Pharmacol. 2021. 192: 114741.

[23] Zheng P, Zhou C, Ding Y, Duan S. Disulfidptosis: a new target for metabolic cancer therapy. J Exp Clin Cancer Res. 2023. 42(1): 103.

[24] Cao PHA, Dominic A, Lujan FE, et al. Unlocking ferroptosis in prostate cancer -the road to novel therapies and imaging markers. Nat Rev Urol. 2024. 21(10): 615–637.

[25] Russo M, Chen M, Mariella E, et al. Cancer drug-tolerant persister cells: from biological questions to clinical opportunities. Nat Rev Cancer. 2024. 24(10): 694–717.

[26] D’Antonio JM, Ma C, Monzon FA, Pflug BR. Longitudinal analysis of androgen deprivation of prostate cancer cells identifies pathways to androgen independence. Prostate. 2008. 68(7): 698–714.

[27] Zhang C, Liu X, Jin S, Chen Y, Guo R. Ferroptosis in cancer therapy: a novel approach to reversing drug resistance. Mol Cancer. 2022. 21(1): 47.

[28] Hassannia B, Vandenabeele P, Vanden Berghe T. Targeting Ferroptosis to Iron Out Cancer. Cancer Cell. 2019. 35(6): 830–849.

[29] Timmerman LA, Holton T, Yuneva M, et al. Glutamine sensitivity analysis identifies the xCT antiporter as a common triple-negative breast tumor therapeutic target. Cancer Cell. 2013. 24(4): 450–65.

[30] Kim EH, Shin D, Lee J, Jung AR, Roh JL. CISD2 inhibition overcomes resistance to sulfasalazine-induced ferroptotic cell death in head and neck cancer. Cancer Lett. 2018. 432: 180–190.

[31] Hu K, Li K, Lv J, et al. Suppression of the SLC7A11/glutathione axis causes synthetic lethality in KRAS-mutant lung adenocarcinoma. J Clin Invest. 2020. 130(4): 1752–1766.

[32] Dixon SJ, Lemberg KM, Lamprecht MR, et al. Ferroptosis: an iron-dependent form of nonapoptotic cell death. Cell. 2012. 149(5): 1060–72.

[33] Tang D, Chen X, Kang R, Kroemer G. Ferroptosis: molecular mechanisms and health implications. Cell Res. 2021. 31(2): 107–125.

[34] Bersuker K, Hendricks JM, Li Z, et al. The CoQ oxidoreductase FSP1 acts parallel to GPX4 to inhibit ferroptosis. Nature. 2019. 575(7784): 688–692.

[35] Doll S, Freitas FP, Shah R, et al. FSP1 is a glutathione-independent ferroptosis suppressor. Nature. 2019. 575(7784): 693–698.

[36] Kraft V, Bezjian CT, Pfeiffer S, et al. GTP Cyclohydrolase 1/Tetrahydrobiopterin Counteract Ferroptosis through Lipid Remodeling. ACS Cent Sci. 2020. 6(1): 41–53.

[37] Cheung EC, Vousden KH. The role of ROS in tumour development and progression. Nat Rev Cancer. 2022. 22(5): 280–297.

[38] Zhen Z, Ren J, Zhu J. The redox requirement and regulation during cell proliferation. Trends Endocrinol Metab. 2024. 35(5): 385–399.

[39] Ge M, Papagiannakopoulos T, Bar-Peled L. Reductive stress in cancer: coming out of the shadows. Trends Cancer. 2024. 10(2): 103–112.

[40] TeSlaa T, Ralser M, Fan J, Rabinowitz JD. The pentose phosphate pathway in health and disease. Nat Metab. 2023. 5(8): 1275–1289.

[41] Hanschmann EM, Godoy JR, Berndt C, Hudemann C, Lillig CH. Thioredoxins, glutaredoxins, and peroxiredoxins--molecular mechanisms and health significance: from cofactors to antioxidants to redox signaling. Antioxid Redox Signal. 2013. 19(13): 1539–605.

[42] Hay N. Reprogramming glucose metabolism in cancer: can it be exploited for cancer therapy. Nat Rev Cancer. 2016. 16(10): 635–49.

[43] Liberti MV, Locasale JW. The Warburg Effect: How Does it Benefit Cancer Cells. Trends Biochem Sci. 2016. 41(3): 211–218.

[44] DeBerardinis RJ, Chandel NS. Fundamentals of cancer metabolism. Sci Adv. 2016. 2(5): e1600200.

[45] Zahalka AH, Frenette PS. Nerves in cancer. Nat Rev Cancer. 2020. 20(3): 143–157.

[46] Winkler F, Venkatesh HS, Amit M, et al. Cancer neuroscience: State of the field, emerging directions. Cell. 2023. 186(8): 1689–1707.

[47] Mortensen MM, Høyer S, Lynnerup AS, et al. Expression profiling of prostate cancer tissue delineates genes associated with recurrence after prostatectomy. Sci Rep. 2015. 5: 16018.

[48] Zhao L, Zhao Y, Yao C, Dai Y, Li Z, Tang Y. MHA, an interactive website for scRNA-seq data of male genitourinary development and disease. Andrology. 2023. 11(6): 1157–1162.

[49] Chen S, Zhu G, Yang Y, et al. Single-cell analysis reveals transcriptomic remodellings in distinct cell types that contribute to human prostate cancer progression. Nat Cell Biol. 2021. 23(1): 87–98.

[50] Dong B, Miao J, Wang Y, et al. Single-cell analysis supports a luminal-neuroendocrine transdifferentiation in human prostate cancer. Commun Biol. 2020. 3(1): 778.

[51] Wang D, Cheng C, Chen X, et al. IL-1β Is an Androgen-Responsive Target in Macrophages for Immunotherapy of Prostate Cancer. Adv Sci (Weinh). 2023. 10(17): e2206889.

[52] Croop R, Lipton RB, Kudrow D, et al. Oral rimegepant for preventive treatment of migraine: a phase 2/3, randomised, double-blind, placebo-controlled trial. Lancet. 2021. 397(10268): 51–60.

[53] Liu J, Xia X, Huang P. xCT: A Critical Molecule That Links Cancer Metabolism to Redox Signaling. Mol Ther. 2020. 28(11): 2358–2366.

[54] Martínez-Reyes I, Chandel NS. Cancer metabolism: looking forward. Nat Rev Cancer. 2021. 21(10): 669–680.

[55] Magnon C, Hall SJ, Lin J, et al. Autonomic nerve development contributes to prostate cancer progression. Science. 2013. 341(6142): 1236361.

[56] Zahalka AH, Arnal-Estapé A, Maryanovich M, et al. Adrenergic nerves activate an angio-metabolic switch in prostate cancer. Science. 2017. 358(6361): 321–326.

[57] Darragh LB, Nguyen A, Pham TT, et al. Sensory nerve release of CGRP increases tumor growth in HNSCC by suppressing TILs. Med. 2024. 5(3): 254–270.e8.

[58] Sharma SV, Lee DY, Li B, et al. A chromatin-mediated reversible drug-tolerant state in cancer cell subpopulations. Cell. 2010. 141(1): 69–80.

[59] Liang D, Feng Y, Zandkarimi F, et al. Ferroptosis surveillance independent of GPX4 and differentially regulated by sex hormones. Cell. 2023. 186(13): 2748–2764.e22.

[60] Koppula P, Zhang Y, Zhuang L, Gan B. Amino acid transporter SLC7A11/xCT at the crossroads of regulating redox homeostasis and nutrient dependency of cancer. Cancer Commun (Lond). 2018. 38(1): 12.

[61] Saito Y, Matsuda S, Ohnishi N, et al. Polarity protein SCRIB interacts with SLC3A2 to regulate proliferation and tamoxifen resistance in ER+ breast cancer. Commun Biol. 2022. 5(1): 403.

[62] Wang K, Ni B, Xie Y, et al. Nociceptor neurons promote PDAC progression and cancer pain by interaction with cancer-associated fibroblasts and suppression of natural killer cells. Cell Res. 2025. 35(5): 362–380.

