## Supplementary material for "Nociceptive nerves propel castration-resistant prostate cancer progression through CGRP-RAMP1-GLUT1/SLC3A2 mediated metabolic reprogramming": Figs. S1 to S13 and Materials

[*] Correspondence: Bing Zhou, zhoub2@hotmail.com

**The file includes:**

**Figs. S1 to S13**

**Materials**

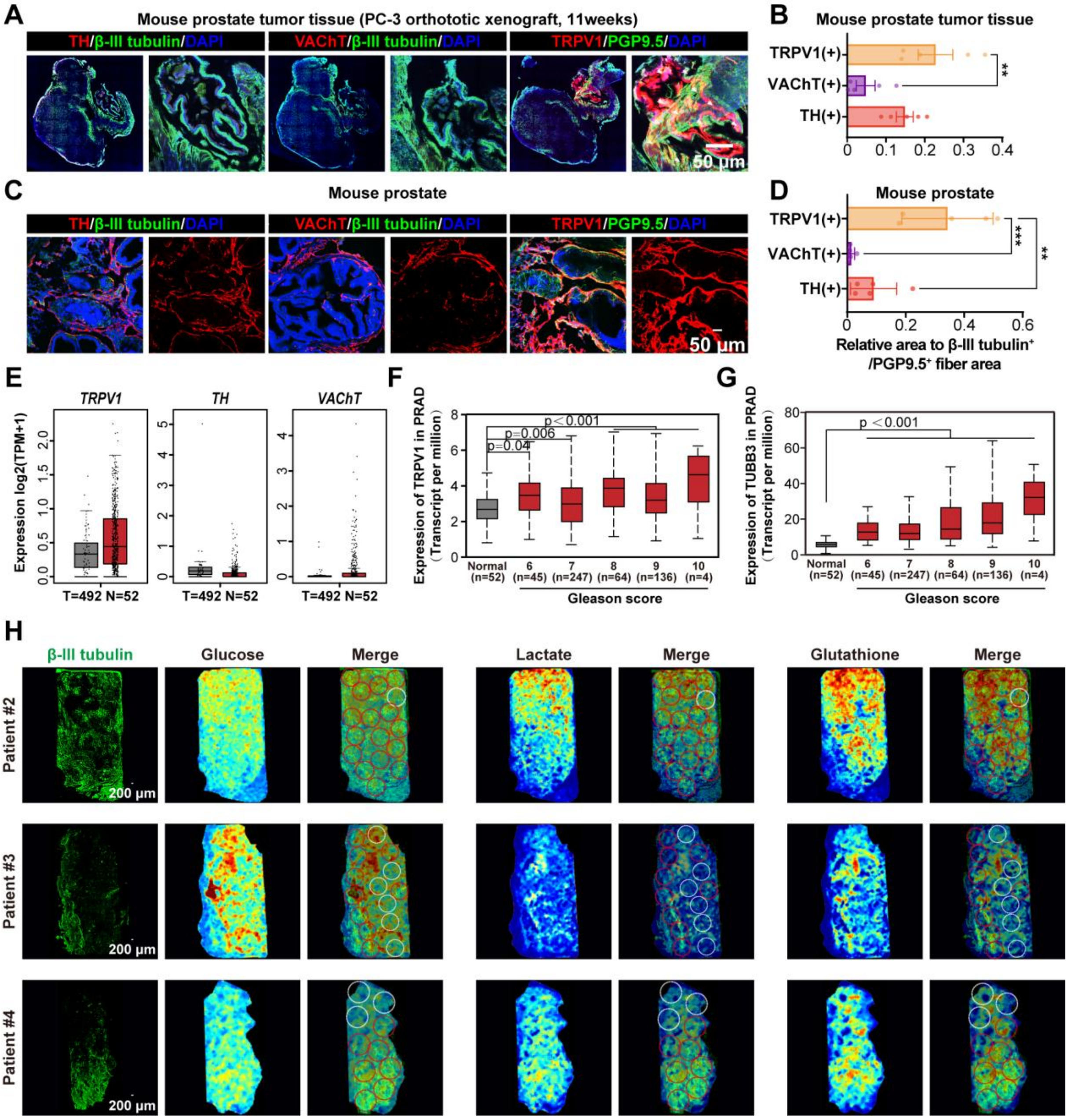

A
Mouse prostate tumor tissue (PC-3 orthototic xenograft, 11weeks)
TH/β-III tubulin/DAPI
VAChT/β-III tubulin/DAPI
TRPV1/PGP9.5/DAPI
50 μm
B
Mouse prostate tumor tissue
TRPV1(+)
VAChT(+)
TH(+)
**
0 0.1 0.2 0.3 0.4
C
Mouse prostate
TH/β-III tubulin/DAPI
VAChT/β-III tubulin/DAPI
TRPV1/PGP9.5/DAPI
50 μm
D
Mouse prostate
TRPV1(+)
VAChT(+)
TH(+)
***
**
0 0.2 0.4 0.6
Relative area to β-III tubulin$^+$/PGP9.5$^+$ fiber area
E
Expression log2(TPM+1)
TRPV1
0.0 0.5 1.0 1.5 2.0
T=492 N=52
TH
0 1 2 3 4 5
T=492 N=52
VAChT
0 1 2 3 4
T=492 N=52
F
Expression of TRPV1 in PRAD (Transcript per million)
0 2 4 6 8
p=0.04
p=0.006
p＜0.001
Normal (n=52)
6 (n=45)
7 (n=247)
8 (n=64)
9 (n=136)
10 (n=4)
Gleason score
G
Expression of TUBB3 in PRAD (Transcript per million)
0 20 40 60 80
p＜0.001
Normal (n=52)
6 (n=45)
7 (n=247)
8 (n=64)
9 (n=136)
10 (n=4)
Gleason score
H
β-III tubulin
Glucose
Merge
Lactate
Merge
Glutathione
Merge
Patient #2
200 μm
Patient #3
200 μm
Patient #4
200 μm

**Figure S1. Neural subtype remodeling and upregulation of nerve-associated markers in prostate cancer are associated with tumor progression.** (**A to D**) Representative images and quantitative analysis of neuronal subtypes in orthotopic PC-3 xenograft tumors (A and B; n = 5) versus normal C57BL/6 prostates (C and D; n = 5). Sympathetic nerves ($TH^{+}$$\beta$-III $tubulin^{+}$/$\beta$-III $tubulin^{+}$), parasympathetic nerves ($VAChT^{+}$$\beta$-III $tubulin^{+}$/$\beta$-III $tubulin^{+}$), and nociceptive sensory nerves ($TRPV1^{+}$$PGP9.5^{+}$/$PGP9.5^{+}$). Scale bars, 50 μm. (**E**) TCGA pan-cancer analysis of *TRPV1*, *TH*, and *VAChT* mRNA expression in prostate adenocarcinoma (PRAD, n = 544) tumor tissues (red) versus adjacent normal (gray) tissues. (**F-G**) Expression levels of *TRPV1* (F) and *TUBB3* (G) across Gleason scores in normal prostate and prostate cancer tissues from TCGA-PRAD dataset. (**H**) Representative co-registration images of β-III tubulin immunofluorescence staining and MSI of glucose, lactate, and glutathione in adjacent prostate cancer tissue sections. β-III $tubulin^{high}$ regions were spatially aligned with MSI data. Circular ROIs (60 μm diameter) were selected for quantitative analysis of metabolite-positive areas. Red circles indicate β-III $tubulin^{high}$ regions, whereas white circles indicate β-III $tubulin^{low}$ regions. n=4, Scale bar, 200 μm. Data represent mean ± SEM (B and D). Statistical analyses: Mann-Whitney test (B, D, and E); one-way ANOVA followed by Dunn's multiple comparisons (F and G). *$P < 0.05$, **$P < 0.01$, ***$P < 0.001$.

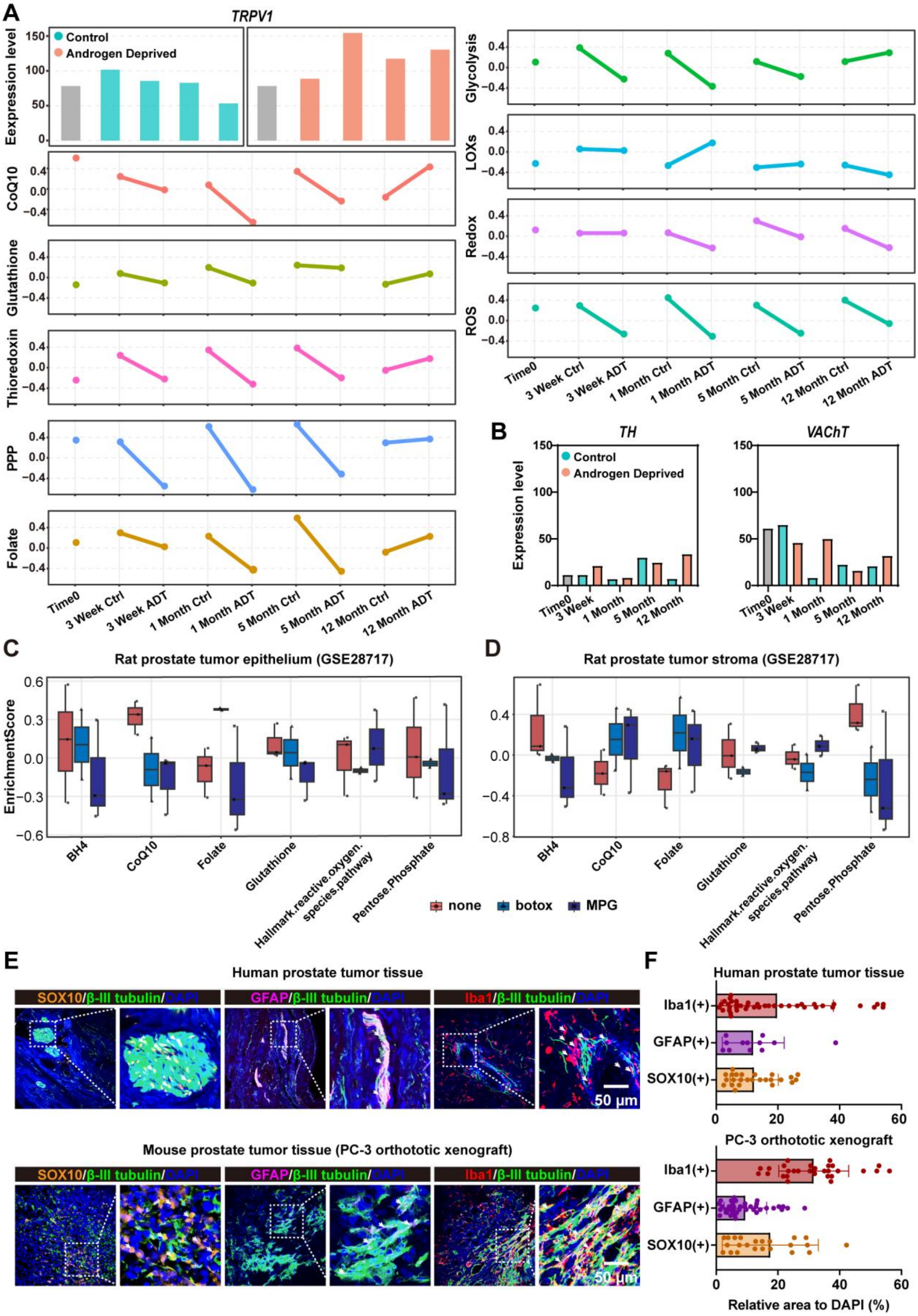

A
TRPV1
Eexpression level
150
100
50
0
Control
Androgen Deprived
CoQ10
0.4
0.0
−0.4
Glutathione
0.4
0.0
−0.4
Thioredoxin
0.4
0.0
−0.4
PPP
0.4
0.0
−0.4
Folate
0.4
0.0
−0.4
Time0
3 Week Ctrl
3 Week ADT
1 Month Ctrl
1 Month ADT
5 Month Ctrl
5 Month ADT
12 Month Ctrl
12 Month ADT
Glycolysis
0.4
0.0
−0.4
LOXs
0.4
0.0
−0.4
Redox
0.4
0.0
−0.4
ROS
0.4
0.0
−0.4
Time0
3 Week Ctrl
3 Week ADT
1 Month Ctrl
1 Month ADT
5 Month Ctrl
5 Month ADT
12 Month Ctrl
12 Month ADT
B
TH
Expression level
150
100
50
0
Control
Androgen Deprived
Time0
3 Week
1 Month
5 Month
12 Month
VAChT
150
100
50
0
Time0
3 Week
1 Month
5 Month
12 Month
C
Rat prostate tumor epithelium (GSE28717)
EnrichmentScore
0.6
0.3
0.0
−0.3
−0.6
BH4
CoQ10
Folate
Glutathione
Hallmark.reactive.oxygen.species.pathway
Pentose.Phosphate
D
Rat prostate tumor stroma (GSE28717)
0.4
0.0
−0.4
−0.8
BH4
CoQ10
Folate
Glutathione
Hallmark.reactive.oxygen.species.pathway
Pentose.Phosphate
none
botox
MPG
E
Human prostate tumor tissue
SOX10/β-III tubulin/DAPI
GFAP/β-III tubulin/DAPI
Iba1/β-III tubulin/DAPI
50 μm
Mouse prostate tumor tissue (PC-3 orthototic xenograft)
SOX10/β-III tubulin/DAPI
GFAP/β-III tubulin/DAPI
Iba1/β-III tubulin/DAPI
50 μm
F
Human prostate tumor tissue
Iba1(+)
GFAP(+)
SOX10(+)
0
20
40
60
PC-3 orthototic xenograft
Iba1(+)
GFAP(+)
SOX10(+)
0
20
40
60
Relative area to DAPI (%)

**Figure S2. Androgen Deprivation Drives Metabolic and Redox Reprogramming in Prostate Cancer.** (**A**) Global metabolic reprogramming following androgen deprivation. Pathway enrichment analysis comparing androgen-deprived (3 weeks to 12 months) versus control prostate tissues reveals alterations in CoQ10 metabolism, glutathione metabolism, thioredoxin system, pentose phosphate pathway, folate metabolism, glycolysis, lipoxygenase activity, redox regulation, and hallmark ROS signaling. (**B**) Temporal dynamics of *TH* and *VAChT* expression during androgen deprivation therapy. (**C and D**) Representative immunofluorescence images (C) and quantification (D) of glial cell markers SOX10 (oligodendrocyte progenitor cells), GFAP (astrocytes), and Iba1 (microglia) counterstained with DAPI in human prostate cancer tissues ($n = 2$) and orthotopic PC-3 xenografts ($n = 3$). Multiple fields quantified per sample. Scale bars, 50 μm.

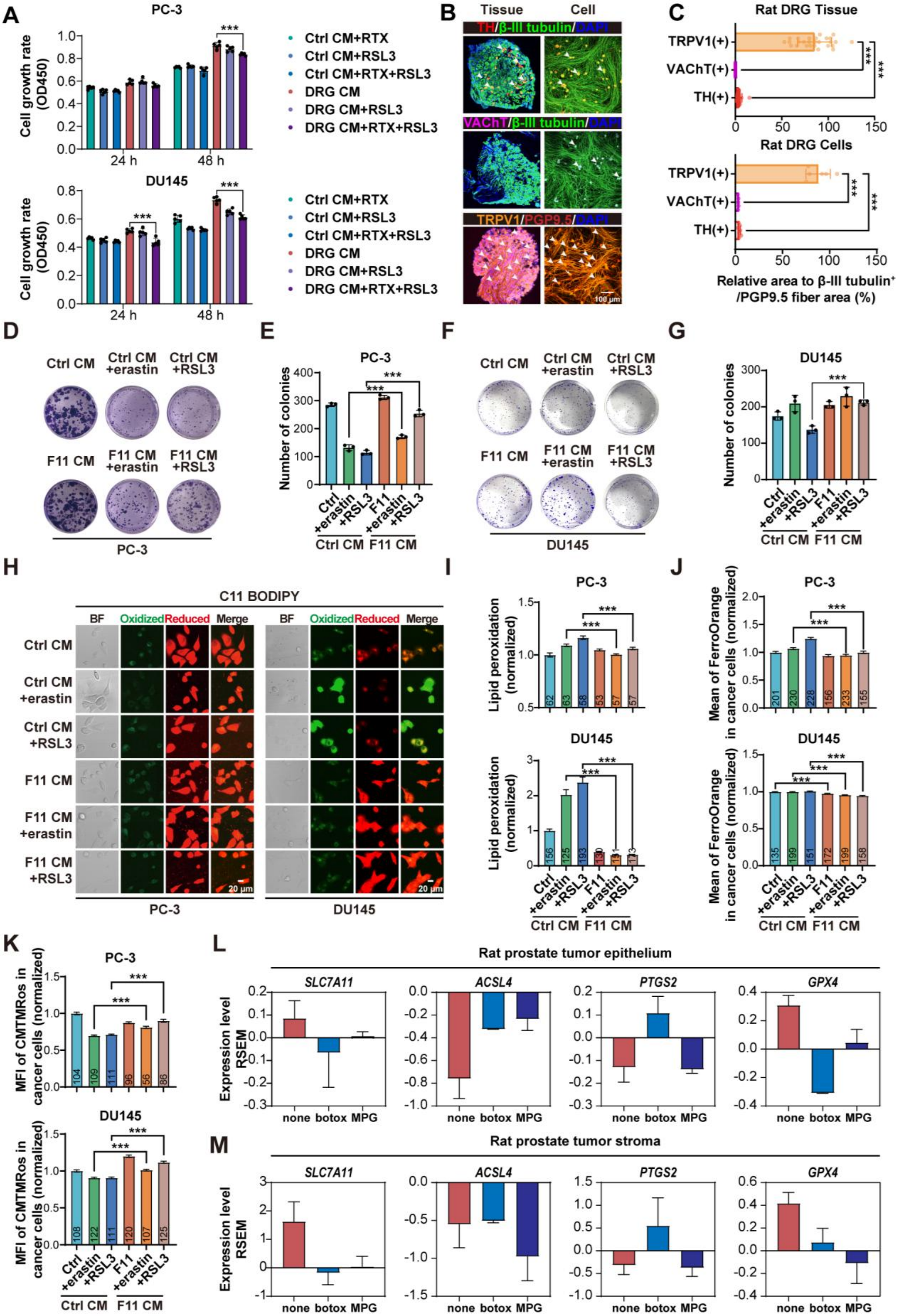

A
PC-3
Cell growth rate (OD450)
1.0
0.8
0.6
0.4
0.2
0.0
***
24 h
48 h
Ctrl CM+RTX
Ctrl CM+RSL3
Ctrl CM+RTX+RSL3
DRG CM
DRG CM+RSL3
DRG CM+RTX+RSL3
DU145
Cell growth rate (OD450)
0.8
0.6
0.4
0.2
0.0
***
***
24 h
48 h
Ctrl CM+RTX
Ctrl CM+RSL3
Ctrl CM+RTX+RSL3
DRG CM
DRG CM+RSL3
DRG CM+RTX+RSL3
B
Tissue
Cell
TH/β-III tubulin/DAPI
VAChT/β-III tubulin/DAPI
TRPV1/PGP9.5/DAPI
100 μm
C
Rat DRG Tissue
TRPV1(+)
VAChT(+)
TH(+)
***
***
0 50 100 150
Rat DRG Cells
TRPV1(+)
VAChT(+)
TH(+)
***
***
0 50 100 150
Relative area to β-III tubulin$^+$ /PGP9.5 fiber area (%)
D
Ctrl CM
Ctrl CM +erastin
Ctrl CM +RSL3
F11 CM
F11 CM +erastin
F11 CM +RSL3
PC-3
E
PC-3
Number of colonies
400
300
200
100
0
***
***
Ctrl
+erastin
+RSL3
F11
+erastin
+RSL3
Ctrl CM
F11 CM
F
Ctrl CM
Ctrl CM +erastin
Ctrl CM +RSL3
F11 CM
F11 CM +erastin
F11 CM +RSL3
DU145
G
DU145
Number of colonies
300
200
100
0
***
Ctrl
+erastin
+RSL3
F11
+erastin
+RSL3
Ctrl CM
F11 CM
H
C11 BODIPY
BF Oxidized Reduced Merge
BF Oxidized Reduced Merge
Ctrl CM
Ctrl CM +erastin
Ctrl CM +RSL3
F11 CM
F11 CM +erastin
F11 CM +RSL3
20 μm
20 μm
PC-3
DU145
I
PC-3
Lipid peroxidation (normalized)
1.5
1.0
0.5
***
***
62 63 58 53 57 57
DU145
Lipid peroxidation (normalized)
3
2
1
0
***
***
156 125 193 130 151 173
Ctrl
+erastin
+RSL3
F11
+erastin
+RSL3
Ctrl CM
F11 CM
J
PC-3
Mean of FerroOrange in cancer cells (normalized)
2.0
1.5
1.0
0.5
0.0
***
***
201 230 228 156 233 155
DU145
Mean of FerroOrange in cancer cells (normalized)
1.5
1.0
0.5
0.0
***
***
***
135 199 151 172 199 158
Ctrl
+erastin
+RSL3
F11
+erastin
+RSL3
Ctrl CM
F11 CM
K
PC-3
MFI of CMTMRos in cancer cells (normalized)
1.5
1.0
0.5
0.0
***
***
104 109 111 96 56 86
DU145
MFI of CMTMRos in cancer cells (normalized)
1.5
1.0
0.5
0.0
***
***
108 122 111 120 107 125
Ctrl
+erastin
+RSL3
F11
+erastin
+RSL3
Ctrl CM
F11 CM
L
Rat prostate tumor epithelium
Expression level RSEM
*SLC7A11*
0.2
0.1
0.0
-0.1
-0.2
-0.3
none botox MPG
*ACSL4*
0.0
-0.2
-0.4
-0.6
-0.8
-1.0
none botox MPG
*PTGS2*
0.2
0.1
0.0
-0.1
-0.2
-0.3
none botox MPG
*GPX4*
0.4
0.2
0.0
-0.2
-0.4
none botox MPG
M
Rat prostate tumor stroma
Expression level RSEM
*SLC7A11*
3
2
1
0
-1
none botox MPG
*ACSL4*
0.0
-0.5
-1.0
-1.5
none botox MPG
*PTGS2*
1.5
1.0
0.5
0.0
-0.5
-1.0
none botox MPG
*GPX4*
0.6
0.4
0.2
0.0
-0.2
-0.4
none botox MPG

**Figure S3. F11 induces tumor cell proliferation and resistance to ferroptosis.** (**A**) Cell proliferation of PC-3 and DU145 cells was assessed using CCK-8 assays following treatment with control conditioned medium (Ctrl-CM) or dorsal root ganglion-conditioned medium (DRG-CM) in the presence or absence of resiniferatoxin (RTX) and/or the ferroptosis inducer RSL3 for 24 h and 48 h (n = 5). (**B and C**) Representative images (A) and quantification (B) of neuronal subtypes in rat dorsal root ganglion tissue and cultured cells. Pan-neuronal ($PGP9.5^+$ or β-III $tubulin^+$), sympathetic ($TH^+$β-III $tubulin^+$/β-III $tubulin^+$), parasympathetic ($VAChT^+$β-III $tubulin^+$/β-III $tubulin^+$), and nociceptive ($TRPV1^+PGP9.5^+/PGP9.5^+$) markers shown (n = 3). Scale bars, 100 μm. (**D to G**) Colony formation assays demonstrating F11-conditioned medium (F11-CM) protection against ferroptosis inducers. PC-3 (C and D) and DU145 (E and F) cells cultured for 7 days in F11-CM with or without erastin (10 μM) or RSL3 (1 μM). Control medium (Ctrl-CM) with matching drug concentrations served as controls (n = 3). (**H and I**) Lipid peroxidation assessment via C11-BODIPY dual-channel fluorescence imaging. Representative confocal images (G) and quantification (H) showing F11-CM significantly reduces oxidized (488 nm) to reduced (555 nm) signal ratio in erastin/RSL3-treated PC-3 and DU145 cells compared to Ctrl-CM (n = 3). Scale bars, 20 μm. (**J**) Intracellular labile iron detection using FerroOrange probe. Quantification demonstrating F11-CM effectively antagonizes ferroptosis inducer-mediated $Fe^{2+}$ accumulation (n = 3). Scale bars, 20 μm. (**K**) Mitochondrial membrane potential ($\Delta\Psi m$) analysis by CMTMRos staining. Quantification showing F11-CM preserves mitochondrial function against ferroptosis inducer-mediated depolarization (n = 3). Scale bars, 20 μm. (**L and M**) Expression analysis of ferroptosis-related genes in rat VCaP xenografts following denervation. mRNA levels of SLC7A11, ACSL4, PTGS2, and GPX4 in epithelial (L) and stromal (M) compartments after botox or MPG treatment. Data from GSE28717 public dataset. Data represent mean ± SEM (A, C, E, G, I, J, K, L, and M). Statistical analyses: one-way ANOVA with Tukey's post hoc test (A, E, and G) or Kruskal-Wallis test with Dunn's multiple comparisons (C, I, J, and K). $*P < 0.05$, $**P < 0.01$, $***P < 0.001$.

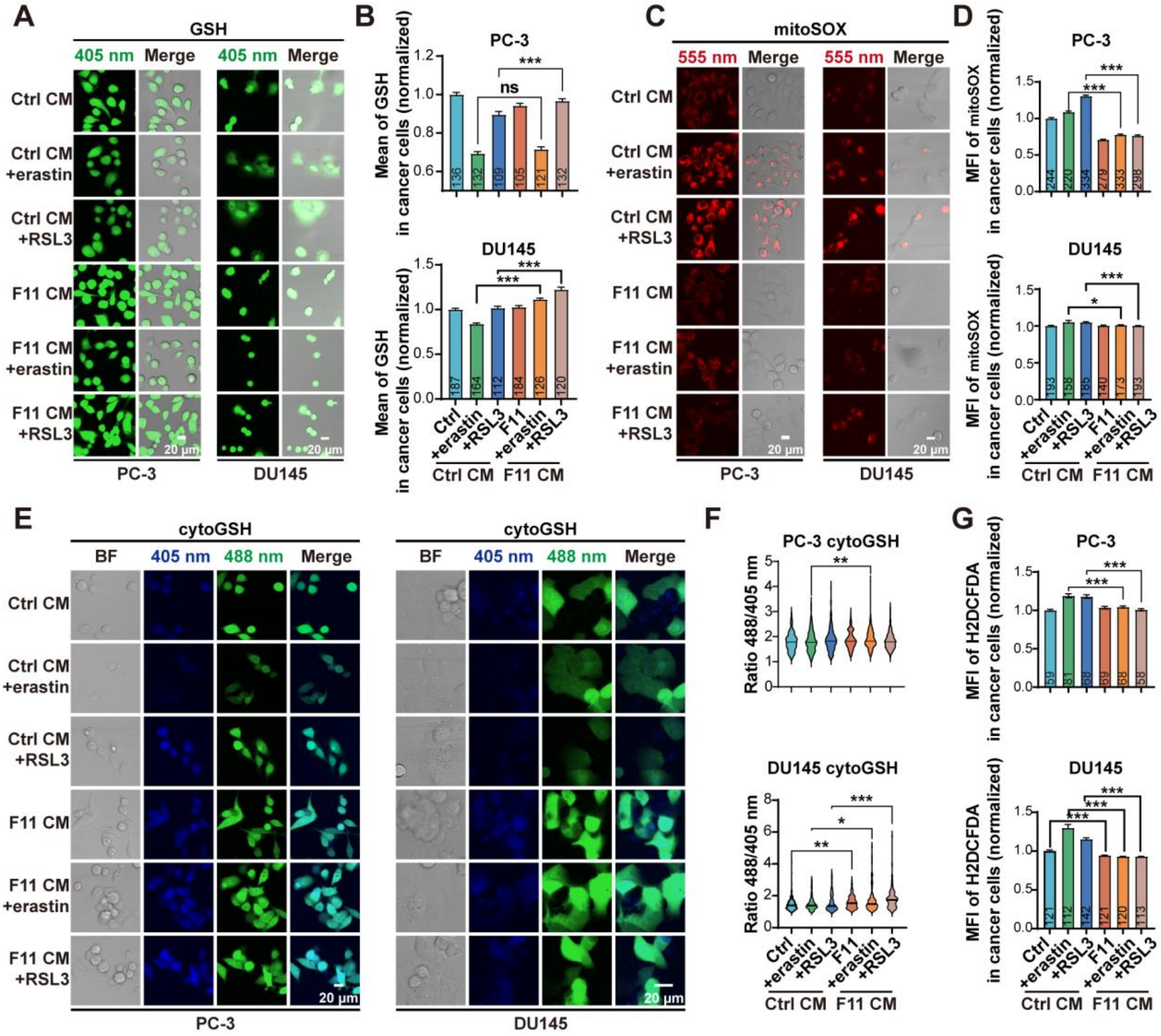

A
GSH
405 nm Merge 405 nm Merge
Ctrl CM
Ctrl CM +erastin
Ctrl CM +RSL3
F11 CM
F11 CM +erastin
F11 CM +RSL3
20 μm
20 μm
PC-3
DU145
B
PC-3
Mean of GSH in cancer cells (normalized)
1.2 1.0 0.8 0.6
***
ns
136 132 109 105 121 132
DU145
Mean of GSH in cancer cells (normalized)
1.5 1.0 0.5 0.0
***
***
187 164 112 184 126 120
Ctrl +erastin +RSL3 F11 +erastin +RSL3
Ctrl CM F11 CM
C
mitoSOX
555 nm Merge 555 nm Merge
Ctrl CM
Ctrl CM +erastin
Ctrl CM +RSL3
F11 CM
F11 CM +erastin
F11 CM +RSL3
20 μm
20 μm
PC-3
DU145
D
PC-3
MFI of mitoSOX in cancer cells (normalized)
1.5 1.0 0.5 0.0
***
***
244 220 334 279 333 298
DU145
MFI of mitoSOX in cancer cells (normalized)
1.5 1.0 0.5 0.0
***
*
193 158 185 140 173 193
Ctrl +erastin +RSL3 F11 +erastin +RSL3
Ctrl CM F11 CM
E
cytoGSH
BF 405 nm 488 nm Merge
cytoGSH
BF 405 nm 488 nm Merge
Ctrl CM
Ctrl CM +erastin
Ctrl CM +RSL3
F11 CM
F11 CM +erastin
F11 CM +RSL3
20 μm
20 μm
PC-3
DU145
F
PC-3 cytoGSH
Ratio 488/405 nm
5 4 3 2 1 0
**
DU145 cytoGSH
Ratio 488/405 nm
8 6 4 2 0
***
*
**
Ctrl +erastin +RSL3 F11 +erastin +RSL3
Ctrl CM F11 CM
G
PC-3
MFI of H2DCFDA in cancer cells (normalized)
1.5 1.0 0.5 0.0
***
***
59 81 68 69 68 58
DU145
MFI of H2DCFDA in cancer cells (normalized)
1.5 1.0 0.5 0.0
***
***
***
121 112 142 121 120 113
Ctrl +erastin +RSL3 F11 +erastin +RSL3
Ctrl CM F11 CM

**Figure S4. F11 confers ferroptosis resistance by regulating redox homeostasis.** (**A and B**) Intracellular GSH levels assessed by monobromobimane (40 μM) fluorescence following 24-hour treatment with F11-conditioned medium (F11-CM) containing erastin (10 μM) or RSL3 (1 μM). Control medium (Ctrl-CM) with matching drug concentrations served as the control. Representative images (A) and quantification (B) shown (n = 3). Scale bars, 20 μm. (**C and D**) Mitochondrial ROS detection using MitoSOX (5 μM) in PC-3 and DU145 cells. Representative images (C) and quantification (D) (n = 3). Scale bars, 20 μm. (**E and F**) Dynamic GSH monitoring in PC-3 and DU145 cells stably expressing Grx1-roGFP2 biosensor. Cells cultured in F11-CM containing erastin (10 μM) or RSL3 (1 μM) for 24 hours, with Ctrl-CM as control. The 488/405 ratio reflects relative GSH concentration (n = 3). Scale bars, 20 μm. (**G**) Total cellular ROS levels measured by H2DCFDA (1 μM) staining in PC-3 and DU145 cells (n = 3). Data represent mean ± SEM (B, D, F, and G). Statistical analysis: Kruskal-Wallis test followed by Dunn’s multiple comparisons. $*P < 0.05$, $**P < 0.01$, $***P < 0.001$.

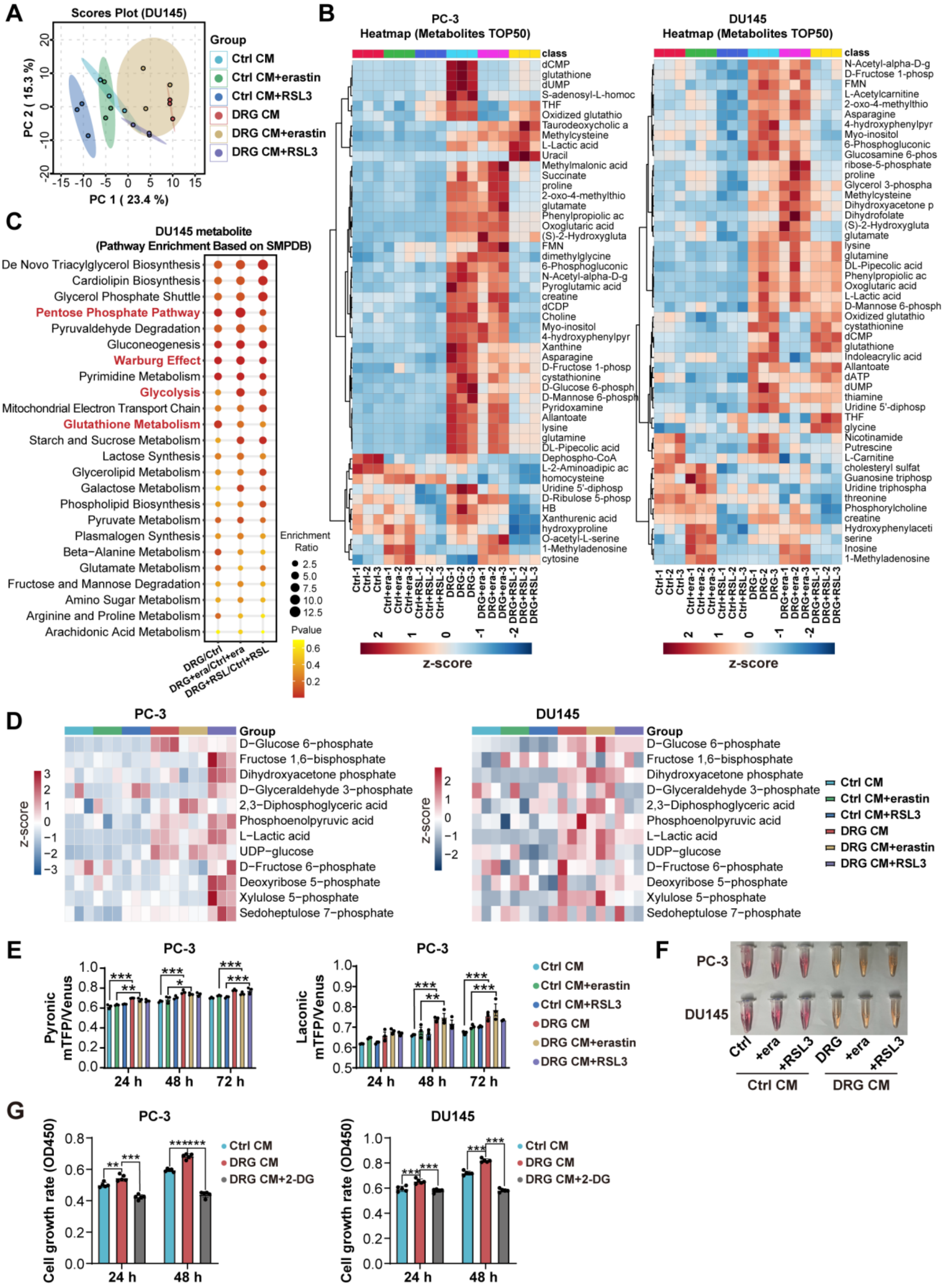

A
Scores Plot (DU145)
PC 2 ( 15.3 %)
20
10
0
-10
-20
-15 -10 -5 0 5 10 15
PC 1 ( 23.4 %)
Group
Ctrl CM
Ctrl CM+erastin
Ctrl CM+RSL3
DRG CM
DRG CM+erastin
DRG CM+RSL3
B
PC-3
Heatmap (Metabolites TOP50)
class
dCMP
glutathione
dUMP
S-adenosyl-L-homoc
THF
Oxidized glutathio
Taurodeoxycholic a
Methylcysteine
L-Lactic acid
Uracil
Methylmalonic acid
Succinate
proline
2-oxo-4-methylthio
glutamate
Phenylpropiolic ac
Oxoglutaric acid
(S)-2-Hydroxygluta
FMN
dimethylglycine
6-Phosphogluconic
N-Acetyl-alpha-D-g
Pyroglutamic acid
creatine
dCDP
Choline
Myo-inositol
4-hydroxyphenylpyr
Xanthine
Asparagine
D-Fructose 1-phosp
cystathionine
D-Glucose 6-phosph
D-Mannose 6-phosph
Pyridoxamine
Allantoate
lysine
glutamine
DL-Pipecolic acid
Dephospho-CoA
L-2-Aminoadipic ac
homocysteine
Uridine 5'-diphosp
D-Ribulose 5-phosp
HB
Xanthurenic acid
hydroxyproline
O-acetyl-L-serine
1-Methyladenosine
cytosine
Ctrl-1
Ctrl-2
Ctrl-3
Ctrl+era-1
Ctrl+era-2
Ctrl+era-3
Ctrl+RSL-1
Ctrl+RSL-2
Ctrl+RSL-3
DRG-1
DRG-2
DRG-3
DRG+era-1
DRG+era-2
DRG+era-3
DRG+RSL-1
DRG+RSL-2
DRG+RSL-3
2 1 0 -1 -2
z-score
DU145
Heatmap (Metabolites TOP50)
class
N-Acetyl-alpha-D-g
D-Fructose 1-phosp
FMN
L-Acetylcarnitine
2-oxo-4-methylthio
Asparagine
4-hydroxyphenylpyr
Myo-inositol
6-Phosphogluconic
Glucosamine 6-phos
ribose-5-phosphate
proline
Glycerol 3-phospha
Methylcysteine
Dihydroxyacetone p
Dihydrofolate
(S)-2-Hydroxygluta
glutamate
lysine
glutamine
DL-Pipecolic acid
Phenylpropiolic ac
Oxoglutaric acid
L-Lactic acid
D-Mannose 6-phosph
Oxidized glutathio
cystathionine
dCMP
glutathione
Indoleacrylic acid
Allantoate
dATP
dUMP
thiamine
Uridine 5'-diphosp
THF
glycine
Nicotinamide
Putrescine
L-Carnitine
cholesteryl sulfat
Guanosine triphosp
Uridine triphospha
threonine
Phosphorylcholine
creatine
Hydroxyphenylaceti
serine
Inosine
1-Methyladenosine
Ctrl-1
Ctrl-2
Ctrl-3
Ctrl+era-1
Ctrl+era-2
Ctrl+era-3
Ctrl+RSL-1
Ctrl+RSL-2
Ctrl+RSL-3
DRG-1
DRG-2
DRG-3
DRG+era-1
DRG+era-2
DRG+era-3
DRG+RSL-1
DRG+RSL-2
DRG+RSL-3
2 1 0 -1 -2
z-score
C
DU145 metabolite
(Pathway Enrichment Based on SMPDB)
De Novo Triacylglycerol Biosynthesis
Cardiolipin Biosynthesis
Glycerol Phosphate Shuttle
Pentose Phosphate Pathway
Pyruvaldehyde Degradation
Gluconeogenesis
Warburg Effect
Pyrimidine Metabolism
Glycolysis
Mitochondrial Electron Transport Chain
Glutathione Metabolism
Starch and Sucrose Metabolism
Lactose Synthesis
Glycerolipid Metabolism
Galactose Metabolism
Phospholipid Biosynthesis
Pyruvate Metabolism
Plasmalogen Synthesis
Beta−Alanine Metabolism
Glutamate Metabolism
Fructose and Mannose Degradation
Amino Sugar Metabolism
Arginine and Proline Metabolism
Arachidonic Acid Metabolism
DRG/Ctrl
DRG+era/Ctrl+era
DRG+RSL/Ctrl+RSL
Enrichment Ratio
2.5
5.0
7.5
10.0
12.5
Pvalue
0.6
0.4
0.2
D
PC-3
Group
D−Glucose 6−phosphate
Fructose 1,6−bisphosphate
Dihydroxyacetone phosphate
D−Glyceraldehyde 3−phosphate
2,3−Diphosphoglyceric acid
Phosphoenolpyruvic acid
L−Lactic acid
UDP−glucose
D−Fructose 6−phosphate
Deoxyribose 5−phosphate
Xylulose 5−phosphate
Sedoheptulose 7−phosphate
z-score
3
2
1
0
−1
−2
−3
DU145
Group
D−Glucose 6−phosphate
Fructose 1,6−bisphosphate
Dihydroxyacetone phosphate
D−Glyceraldehyde 3−phosphate
2,3−Diphosphoglyceric acid
Phosphoenolpyruvic acid
L−Lactic acid
UDP−glucose
D−Fructose 6−phosphate
Deoxyribose 5−phosphate
Xylulose 5−phosphate
Sedoheptulose 7−phosphate
z-score
2
1
0
−1
−2
Ctrl CM
Ctrl CM+erastin
Ctrl CM+RSL3
DRG CM
DRG CM+erastin
DRG CM+RSL3
E
PC-3
Pyronic mTFP/Venus
1.0
0.8
0.6
0.4
0.2
0.0
***
**
***
*
***
***
24 h
48 h
72 h
PC-3
Laconic mTFP/Venus
1.0
0.9
0.8
0.7
0.6
0.5
***
**
***
***
24 h
48 h
72 h
Ctrl CM
Ctrl CM+erastin
Ctrl CM+RSL3
DRG CM
DRG CM+erastin
DRG CM+RSL3
F
PC-3
DU145
Ctrl
+era
+RSL3
DRG
+era
+RSL3
Ctrl CM
DRG CM
G
PC-3
Cell growth rate (OD450)
0.8
0.6
0.4
0.2
0.0
**
***
***
***
24 h
48 h
Ctrl CM
DRG CM
DRG CM+2-DG
DU145
Cell growth rate (OD450)
1.0
0.8
0.6
0.4
0.2
0.0
***
***
***
***
24 h
48 h
Ctrl CM
DRG CM
DRG CM+2-DG

**Figure S5. DRG sensory neurons significantly alter tumor cell metabolic profiles.** (**A**) PLS-DA score plot showing metabolic profile separation in DU145 cells across treatment groups. Individual samples represented as points (n = 3 per group). Color coding: blue (Ctrl-CM), green (Ctrl-CM + erastin), dark blue (Ctrl-CM + RSL3), red (DRG-CM), yellow (DRG-CM + erastin), purple (DRG-CM + RSL3). (**B**) Heatmap displaying top 50 differential metabolites in PC-3 and DU145 cells. Comparisons include DRG-CM vs Ctrl-CM, DRG-CM + erastin vs Ctrl-CM + erastin, and DRG-CM + RSL3 vs Ctrl-CM + RSL3. Color intensity represents metabolite abundance (red: high; dark blue: low). Three independent samples per group. (**C**) Metabolic pathway enrichment analysis of differential metabolites between DRG-CM and Ctrl-CM groups with or without ferroptosis inducers. Circle size indicates enrichment ratio; color gradient represents statistical significance (P-value). (**D**) LC-MS quantification of glucose metabolism-related metabolites in PC-3 and DU145 cells (n = 3). (**E**) Dynamic monitoring of intracellular lactate and pyruvate using lentiviral-transduced Laconic and Pyronic biosensors. Ratiometric fluorescence (Venus 528 nm/mTFP 485 nm) reflects metabolite concentrations (n = 3). (**F**) Visual evidence of metabolic differences as indicated by culture medium color changes. (**G**) CCK-8 assays evaluating the effects of conditioned medium on PC-3 and DU145 cell proliferation. Cells were cultured with Ctrl-CM, DRG-CM, or DRG-CM supplemented with 2-deoxy-D-glucose (2-DG) for 24 h or 48 h (n = 5). Data represent mean ± SEM (E and G). Statistical analysis: one-way ANOVA with Tukey's post hoc test (E and G). $*P < 0.05$, $**P < 0.01$, $***P < 0.001$.

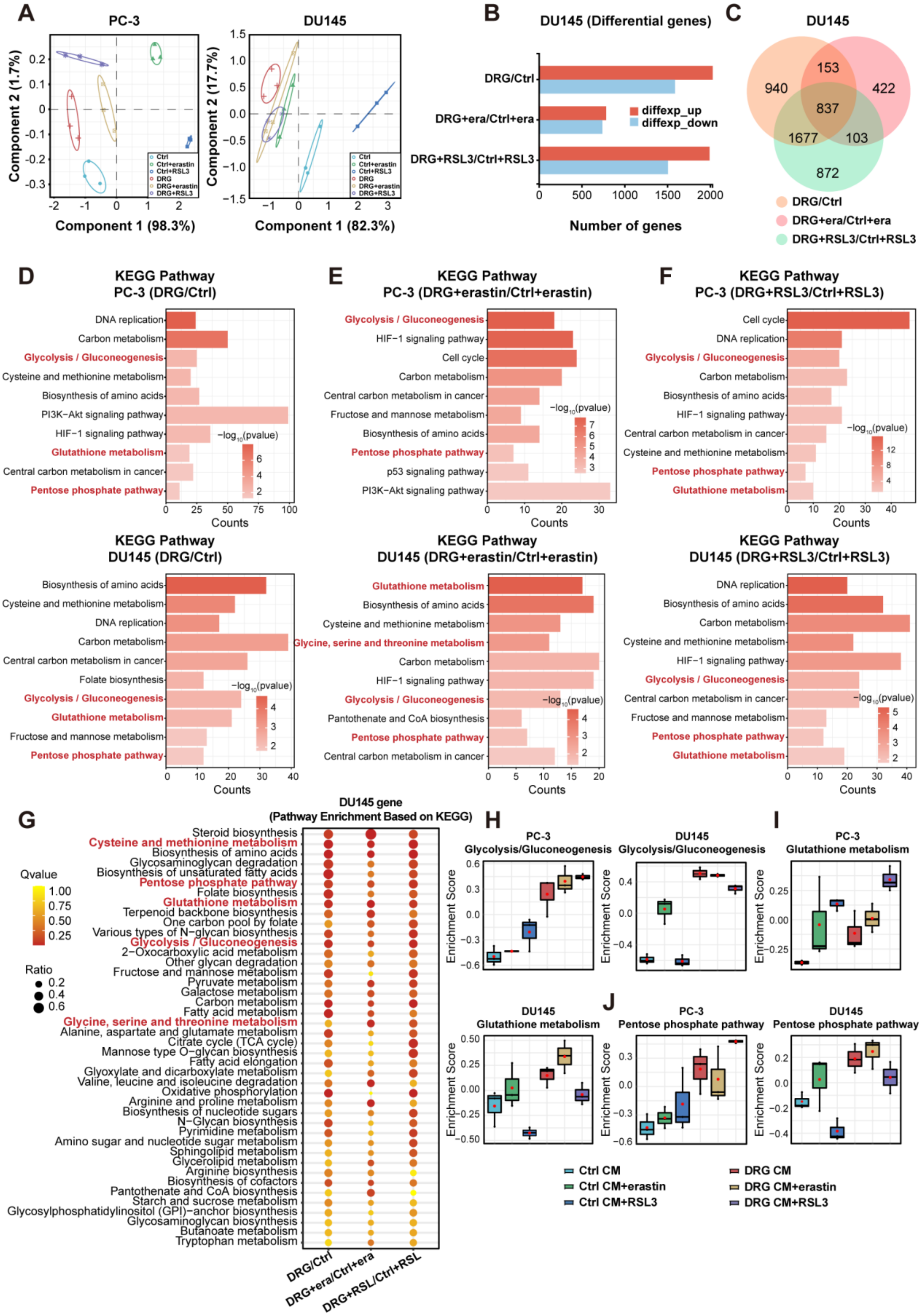

A
PC-3
Component 2 (1.7%)
0.2
0.1
0
-0.1
-0.2
-0.3
-2 -1 0 1 2
Component 1 (98.3%)
Ctrl
Ctrl+erastin
Ctrl+RSL3
DRG
DRG+erastin
DRG+RSL3
DU145
Component 2 (17.7%)
1.5
1.0
0.5
0.0
−0.5
−1.0
−1.5
−1 0 1 2 3
Component 1 (82.3%)
Ctrl
Ctrl+erastin
Ctrl+RSL3
DRG
DRG+erastin
DRG+RSL3
B
DU145 (Differential genes)
DRG/Ctrl
DRG+era/Ctrl+era
DRG+RSL3/Ctrl+RSL3
diffexp_up
diffexp_down
0 500 1000 1500 2000
Number of genes
C
DU145
940
153
422
837
1677
103
872
DRG/Ctrl
DRG+era/Ctrl+era
DRG+RSL3/Ctrl+RSL3
D
KEGG Pathway
PC-3 (DRG/Ctrl)
DNA replication
Carbon metabolism
Glycolysis / Gluconeogenesis
Cysteine and methionine metabolism
Biosynthesis of amino acids
PI3K−Akt signaling pathway
HIF−1 signaling pathway
Glutathione metabolism
Central carbon metabolism in cancer
Pentose phosphate pathway
$-\log_{10}$(pvalue)
6
4
2
0 25 50 75 100
Counts
KEGG Pathway
DU145 (DRG/Ctrl)
Biosynthesis of amino acids
Cysteine and methionine metabolism
DNA replication
Carbon metabolism
Central carbon metabolism in cancer
Folate biosynthesis
Glycolysis / Gluconeogenesis
Glutathione metabolism
Fructose and mannose metabolism
Pentose phosphate pathway
$-\log_{10}$(pvalue)
4
3
2
0 10 20 30 40
Counts
E
KEGG Pathway
PC-3 (DRG+erastin/Ctrl+erastin)
Glycolysis / Gluconeogenesis
HIF−1 signaling pathway
Cell cycle
Carbon metabolism
Central carbon metabolism in cancer
Fructose and mannose metabolism
Biosynthesis of amino acids
Pentose phosphate pathway
p53 signaling pathway
PI3K−Akt signaling pathway
$-\log_{10}$(pvalue)
7
6
5
4
3
0 10 20 30
Counts
KEGG Pathway
DU145 (DRG+erastin/Ctrl+erastin)
Glutathione metabolism
Biosynthesis of amino acids
Cysteine and methionine metabolism
Glycine, serine and threonine metabolism
Carbon metabolism
HIF−1 signaling pathway
Glycolysis / Gluconeogenesis
Pantothenate and CoA biosynthesis
Pentose phosphate pathway
Central carbon metabolism in cancer
$-\log_{10}$(pvalue)
4
3
2
0 5 10 15 20
Counts
F
KEGG Pathway
PC-3 (DRG+RSL3/Ctrl+RSL3)
Cell cycle
DNA replication
Glycolysis / Gluconeogenesis
Carbon metabolism
Biosynthesis of amino acids
HIF−1 signaling pathway
Central carbon metabolism in cancer
Cysteine and methionine metabolism
Pentose phosphate pathway
Glutathione metabolism
$-\log_{10}$(pvalue)
12
8
4
0 10 20 30 40
Counts
KEGG Pathway
DU145 (DRG+RSL3/Ctrl+RSL3)
DNA replication
Biosynthesis of amino acids
Carbon metabolism
Cysteine and methionine metabolism
HIF−1 signaling pathway
Glycolysis / Gluconeogenesis
Central carbon metabolism in cancer
Fructose and mannose metabolism
Pentose phosphate pathway
Glutathione metabolism
$-\log_{10}$(pvalue)
5
4
3
2
0 10 20 30 40
Counts
G
DU145 gene
(Pathway Enrichment Based on KEGG)
Qvalue
1.00
0.75
0.50
0.25
Ratio
0.2
0.4
0.6
Steroid biosynthesis
Cysteine and methionine metabolism
Biosynthesis of amino acids
Glycosaminoglycan degradation
Biosynthesis of unsaturated fatty acids
Pentose phosphate pathway
Folate biosynthesis
Glutathione metabolism
Terpenoid backbone biosynthesis
One carbon pool by folate
Various types of N−glycan biosynthesis
Glycolysis / Gluconeogenesis
2−Oxocarboxylic acid metabolism
Other glycan degradation
Fructose and mannose metabolism
Pyruvate metabolism
Galactose metabolism
Carbon metabolism
Fatty acid metabolism
Glycine, serine and threonine metabolism
Alanine, aspartate and glutamate metabolism
Citrate cycle (TCA cycle)
Mannose type O−glycan biosynthesis
Fatty acid elongation
Glyoxylate and dicarboxylate metabolism
Valine, leucine and isoleucine degradation
Oxidative phosphorylation
Arginine and proline metabolism
Biosynthesis of nucleotide sugars
N−Glycan biosynthesis
Pyrimidine metabolism
Amino sugar and nucleotide sugar metabolism
Sphingolipid metabolism
Glycerolipid metabolism
Arginine biosynthesis
Biosynthesis of cofactors
Pantothenate and CoA biosynthesis
Starch and sucrose metabolism
Glycosylphosphatidylinositol (GPI)−anchor biosynthesis
Glycosaminoglycan biosynthesis
Butanoate metabolism
Tryptophan metabolism
DRG/Ctrl
DRG+era/Ctrl+era
DRG+RSL/Ctrl+RSL
H
PC-3
Glycolysis/Gluconeogenesis
Enrichment Score
0.6
0.3
0.0
−0.3
−0.6
DU145
Glycolysis/Gluconeogenesis
Enrichment Score
0.4
0.0
−0.4
I
PC-3
Glutathione metabolism
Enrichment Score
0.25
0.00
−0.25
DU145
Glutathione metabolism
Enrichment Score
0.50
0.25
0.00
−0.25
−0.50
J
PC-3
Pentose phosphate pathway
Enrichment Score
0.3
0.0
−0.3
−0.6
DU145
Pentose phosphate pathway
Enrichment Score
0.2
0.0
−0.2
−0.4
Ctrl CM
Ctrl CM+erastin
Ctrl CM+RSL3
DRG CM
DRG CM+erastin
DRG CM+RSL3

**Figure S6. Transcriptomic evidence for DRG-mediated metabolic reprogramming in prostate cancer ferroptosis response.** (**A**) Principal component analysis (PCA) showing transcriptome-wide expression patterns in PC-3 and DU145 cells across treatment conditions. Individual samples represented as points (n = 3 per group). Color coding: blue (Ctrl-CM), green (Ctrl-CM + erastin), dark blue (Ctrl-CM + RSL3), red (DRG-CM), yellow (DRG-CM + erastin), purple (DRG-CM+RSL3). (**B**) Quantification of differentially expressed genes (DEGs) in DU145 cells. Comparisons shown: DRG-CM vs Ctrl-CM, DRG-CM + erastin vs Ctrl-CM + erastin, and DRG-CM + RSL3 vs Ctrl-CM + RSL3. (**C**) Venn diagram analysis of overlapping gene expression changes in DU145 cells across treatment comparisons. (**D to F**) KEGG pathway enrichment analysis. Bar graphs showing enriched pathways for: DRG-CM vs Ctrl-CM (D), DRG-CM + erastin vs Ctrl-CM + erastin (E), and DRG-CM + RSL3 vs Ctrl-CM + RSL3 (F). Bar length indicates the number of enriched genes; color represents P-value. (**G**) Comparative metabolic pathway enrichment analysis across treatment groups. Circle size represents enrichment ratio; color indicates Q-value (FDR-corrected P-value). (**H to J**) Box plots displaying single-sample gene set enrichment analysis (ssGSEA) scores for glycolysis/gluconeogenesis (H), glutathione metabolism (I), and pentose phosphate pathway (J) in PC-3 and DU145 cells across treatment conditions (n = 3 per group).

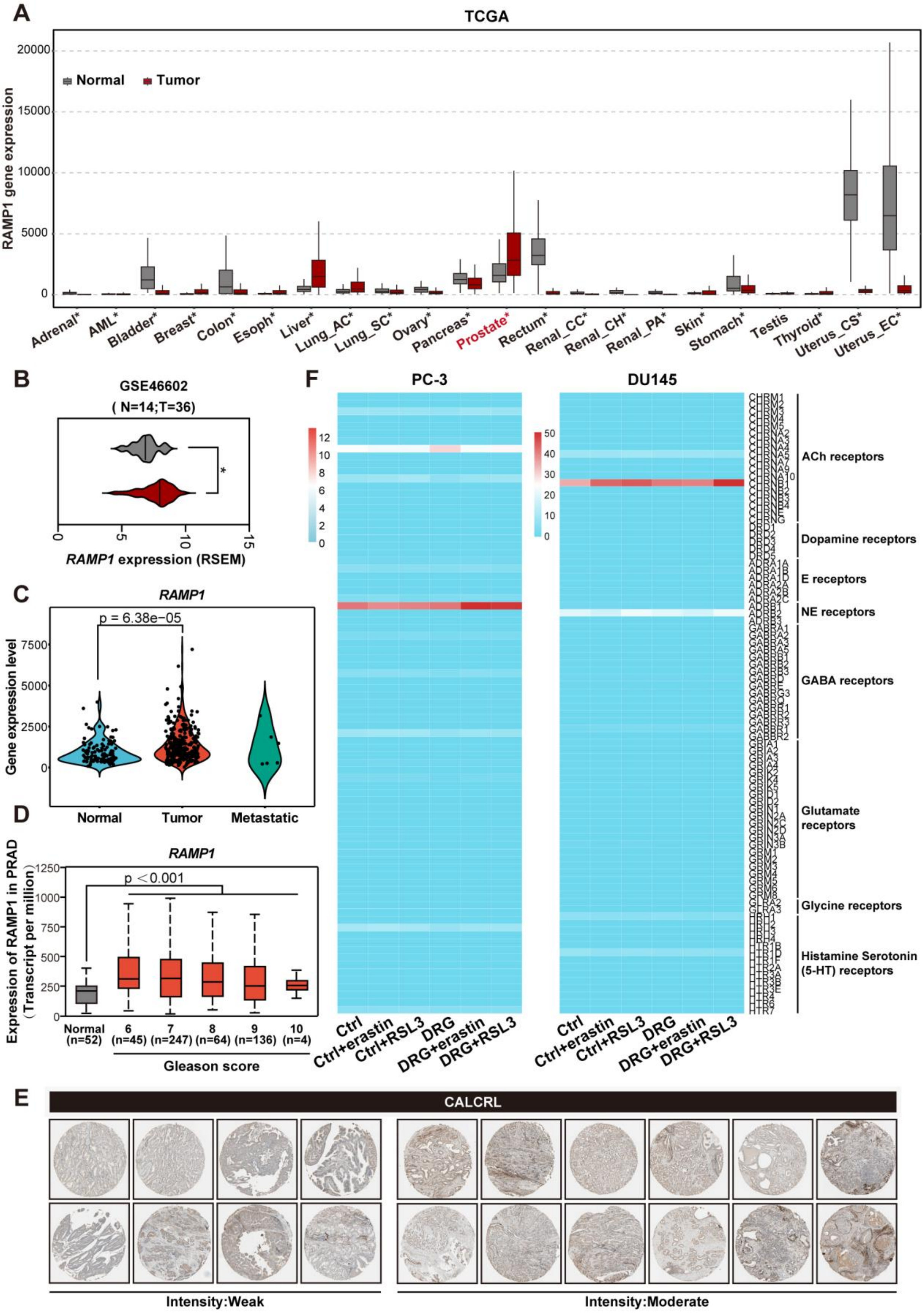

A
TCGA
RAMP1 gene expression
20000
15000
10000
5000
0
Normal
Tumor
Adrenal*
AML*
Bladder*
Breast*
Colon*
Esoph*
Liver*
Lung_AC*
Lung_SC*
Ovary*
Pancreas*
Prostate*
Rectum*
Renal_CC*
Renal_CH*
Renal_PA*
Skin*
Stomach*
Testis
Thyroid*
Uterus_CS*
Uterus_EC*
B
GSE46602
( N=14;T=36)
*
0
5
10
15
RAMP1 expression (RSEM)
C
RAMP1
p = 6.38e−05
Gene expression level
7500
5000
2500
0
Normal
Tumor
Metastatic
D
RAMP1
p <0.001
Expression of RAMP1 in PRAD
(Transcript per million)
1250
1000
750
500
250
0
Normal (n=52)
6 (n=45)
7 (n=247)
8 (n=64)
9 (n=136)
10 (n=4)
Gleason score
F
PC-3
12
10
8
6
4
2
0
Ctrl
Ctrl+erastin
Ctrl+RSL3
DRG
DRG+erastin
DRG+RSL3
DU145
50
40
30
20
10
0
Ctrl
Ctrl+erastin
Ctrl+RSL3
DRG
DRG+erastin
DRG+RSL3
CHRM1
CHRM2
CHRM3
CHRM4
CHRM5
CHRNA2
CHRNA3
CHRNA4
CHRNA5
CHRNA7
CHRNA9
CHRNA10
CHRNB1
CHRNB2
CHRNB3
CHRNB4
CHRNE
CHRNG
ACh receptors
DRD1
DRD2
DRD3
DRD4
DRD5
Dopamine receptors
ADRA1A
ADRA1B
ADRA1D
ADRA2A
ADRA2B
ADRA2C
E receptors
ADRB1
ADRB2
ADRB3
NE receptors
GABRA1
GABRA2
GABRA3
GABRA5
GABRB1
GABRB2
GABRB3
GABRD
GABRE
GABRG3
GABRQ
GABRR1
GABRR2
GABRR3
GABBR1
GABBR2
GABA receptors
GRIA1
GRIA2
GRIA3
GRIA4
GRIK2
GRIK4
GRIK5
GRID1
GRID2
GRIN1
GRIN2A
GRIN2C
GRIN2D
GRIN3A
GRIN3B
GRM1
GRM2
GRM3
GRM4
GRM5
GRM6
GRM8
Glutamate receptors
GLRA2
GLRA3
Glycine receptors
HRH1
HRH2
HRH3
HRH4
HTR1B
HTR1D
HTR1F
HTR2A
HTR3A
HTR3B
HTR3E
HTR4
HTR6
HTR7
Histamine Serotonin (5-HT) receptors
E
CALCRL
Intensity:Weak
Intensity:Moderate

**Figure S7. Molecular characterization of CALCRL-RAMP1 heterodimeric receptor in prostate cancer.** (**A**) Pan-cancer analysis of *RAMP1* expression across 22 tumor types versus corresponding normal tissues using TNMplot platform (https://tnmplot.com/analysis/) integrating GEO, GTEx, TCGA, and TARGET databases. (**B**) *RAMP1* mRNA expression in prostate tumor (n = 36) versus adjacent non-tumor tissues (n = 14) from GEO dataset GSE46602. (**C**) *RAMP1* expression analysis across normal prostate, primary prostate tumors, and metastatic lesions using TCGA prostate adenocarcinoma cohort. (**D**) *RAMP1* expression patterns across different clinical stages of prostate cancer analyzed via UALCAN platform (https://ualcan.path.uab.edu/index.html). (**E**) Immunohistochemical analysis of CALCRL protein expression in prostate cancer tissues from Human Protein Atlas database (http://www.proteinatlas.org/). (**F**) Heatmap showing RNA-seq expression profiles of neuropeptide and neurotransmitter receptors in PC-3 and DU145 cell lines. Mann-Whitney test (A and B); Kruskal-Wallis test followed by Dunn's multiple comparisons (C and D). $*P < 0.05$, $**P < 0.01$, $***P < 0.001$.

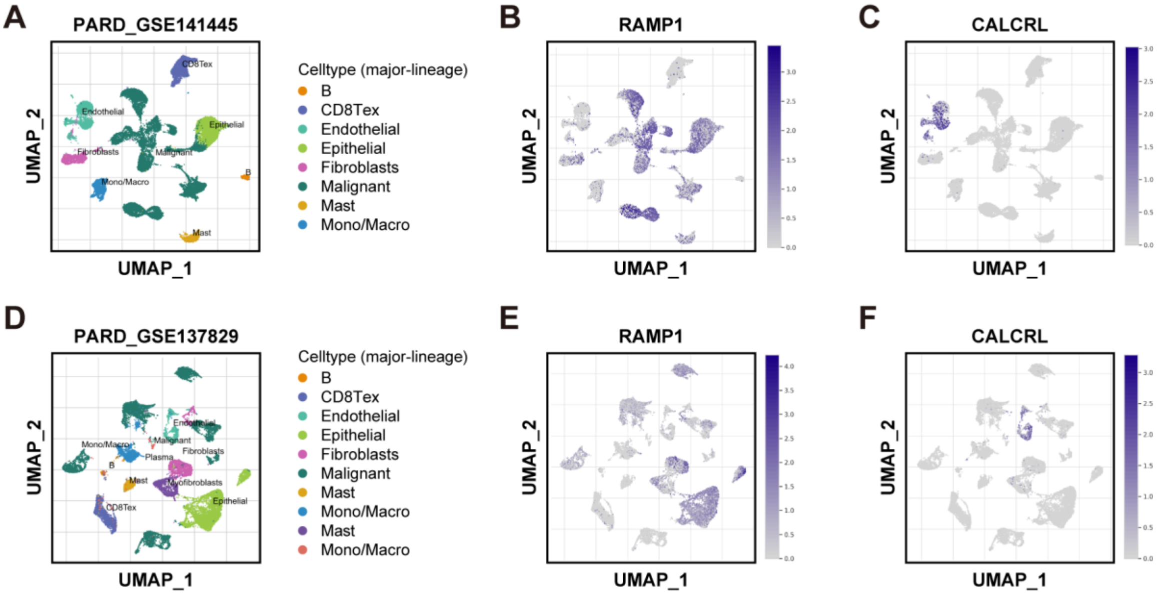


**Figure S8. Single-cell atlas reveals RAMP1/CALCRL expression patterns in prostate cancer microenvironment.** (**A**) Uniform Manifold Approximation and Projection (UMAP) analysis of 36,424 cells from 13 prostate cancer samples (GSE141445 dataset), identifying eight major cell clusters. Each dot represents a single cell colored by cell type. (**B and C**) UMAP visualization of RAMP1 (B) and CALCRL (C) expression across major cell clusters. (**D**) UMAP analysis of six castration-resistant prostate cancer (CRPC) samples (GSE137829), revealing ten major cell populations. Each dot represents a single cell colored by cell type. (**E and F**) UMAP visualization of RAMP1 (E) and CALCRL (F) expression across major cell clusters in CRPC samples.

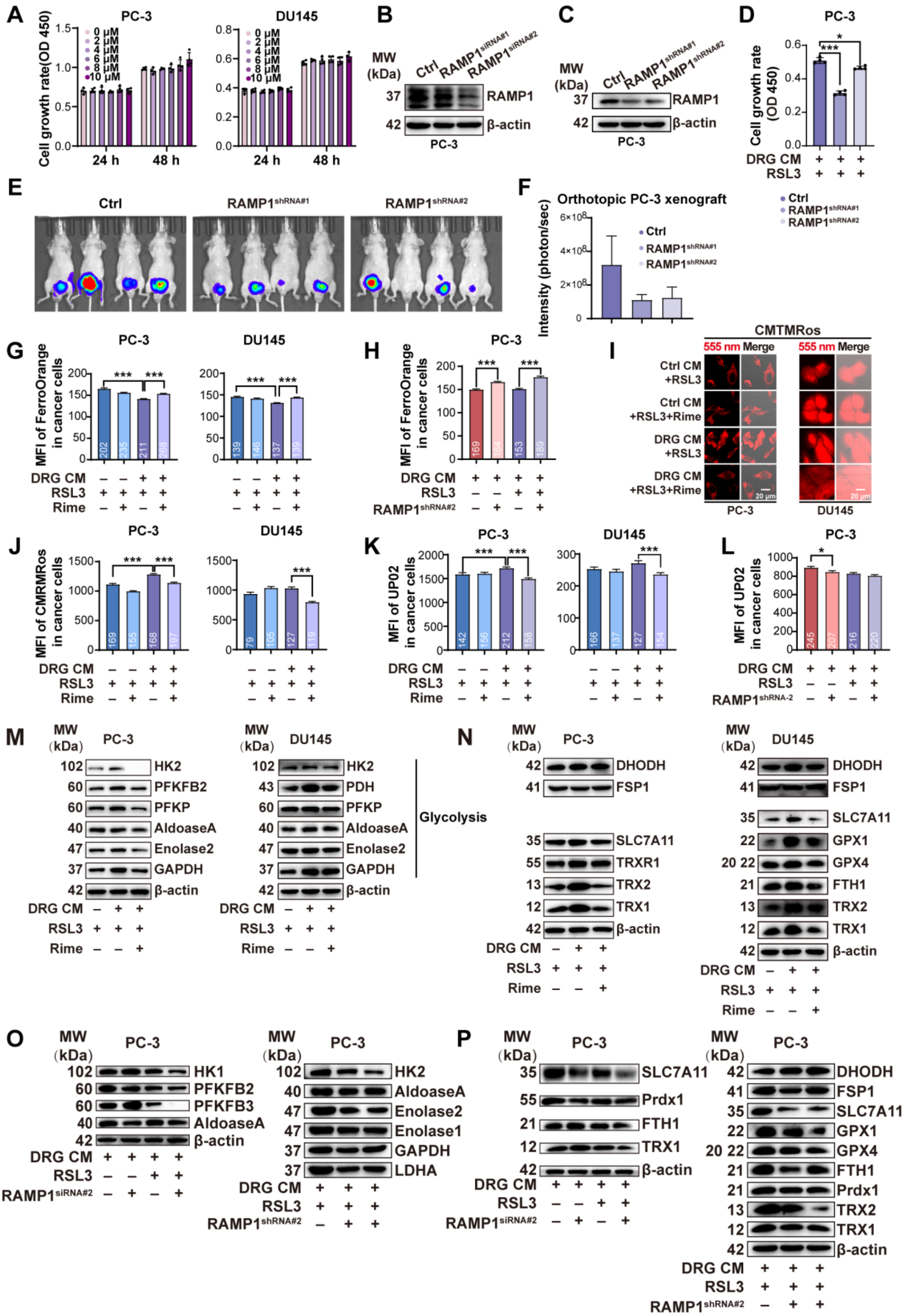

A
PC-3
Cell growth rate(OD 450)
0.0 0.5 1.0 1.5
0 μM
2 μM
4 μM
6 μM
8 μM
10 μM
24 h 48 h
DU145
0.0 0.2 0.4 0.6 0.8
0 μM
2 μM
4 μM
6 μM
8 μM
10 μM
24 h 48 h
B
MW (kDa)
Ctrl
RAMP1 siRNA#1
RAMP1 siRNA#2
37 RAMP1
42 β-actin
PC-3
C
MW (kDa)
Ctrl
RAMP1 shRNA#1
RAMP1 shRNA#2
37 RAMP1
42 β-actin
PC-3
D
PC-3
Cell growth rate (OD 450)
0.0 0.2 0.4 0.6
*** *
DRG CM + + +
RSL3 + + +
Ctrl
RAMP1 shRNA#1
RAMP1 shRNA#2
E
Ctrl
RAMP1 shRNA#1
RAMP1 shRNA#2
F
Orthotopic PC-3 xenograft
Intensity (photon/sec)
0 2×10^8 4×10^8 6×10^8
Ctrl
RAMP1 shRNA#1
RAMP1 shRNA#2
G
MFI of FerroOrange in cancer cells
PC-3
0 50 100 150 200
*** ***
202 235 211 268
DRG CM – – + +
RSL3 + + + +
Rime – + – +
DU145
0 50 100 150 200
*** ***
139 146 137 139
– – + +
+ + + +
– + – +
H
PC-3
MFI of FerroOrange in cancer cells
0 50 100 150 200
*** ***
169 164 153 189
DRG CM + + + +
RSL3 – – + +
RAMP1 shRNA#2 – + – +
I
CMTMRos
555 nm Merge
555 nm Merge
Ctrl CM +RSL3
Ctrl CM +RSL3+Rime
DRG CM +RSL3
DRG CM +RSL3+Rime
20 μm
20 μm
PC-3
DU145
J
MFI of CMRMRos in cancer cells
PC-3
0 500 1000 1500
*** ***
169 155 168 197
DRG CM – – + +
RSL3 + + + +
Rime – + – +
DU145
0 500 1000 1500
***
79 105 127 119
– – + +
+ + + +
– + – +
K
MFI of UP02 in cancer cells
PC-3
0 500 1000 1500 2000
*** ***
142 156 212 158
DRG CM – – + +
RSL3 + + + +
Rime – + – +
DU145
0 100 200 300
***
166 137 127 154
– – + +
+ + + +
– + – +
L
PC-3
MFI of UP02 in cancer cells
0 200 400 600 800 1000
*
245 207 216 220
DRG CM + + + +
RSL3 – – + +
RAMP1 shRNA-2 – + – +
M
MW (kDa)
PC-3
102 HK2
60 PFKFB2
60 PFKP
40 AldoaseA
47 Enolase2
37 GAPDH
42 β-actin
DRG CM – + +
RSL3 + + +
Rime – – +
MW (kDa)
DU145
102 HK2
43 PDH
60 PFKP
40 AldoaseA
47 Enolase2
37 GAPDH
42 β-actin
Glycolysis
DRG CM – + +
RSL3 + + +
Rime – – +
N
MW (kDa)
PC-3
42 DHODH
41 FSP1
35 SLC7A11
55 TRXR1
13 TRX2
12 TRX1
42 β-actin
DRG CM – + +
RSL3 + + +
Rime – – +
MW (kDa)
DU145
42 DHODH
41 FSP1
35 SLC7A11
22 GPX1
20 22 GPX4
21 FTH1
13 TRX2
12 TRX1
42 β-actin
DRG CM – + +
RSL3 + + +
Rime – – +
O
MW (kDa)
PC-3
102 HK1
60 PFKFB2
60 PFKFB3
40 AldoaseA
42 β-actin
DRG CM + + + +
RSL3 – – + +
RAMP1 siRNA#2 – + – +
MW (kDa)
PC-3
102 HK2
40 AldoaseA
47 Enolase2
47 Enolase1
37 GAPDH
37 LDHA
DRG CM + + +
RSL3 + + +
RAMP1 shRNA#2 – + +
P
MW (kDa)
PC-3
35 SLC7A11
55 Prdx1
21 FTH1
12 TRX1
42 β-actin
DRG CM + + + +
RSL3 – – + +
RAMP1 siRNA#2 – + – +
MW (kDa)
PC-3
42 DHODH
41 FSP1
35 SLC7A11
22 GPX1
20 22 GPX4
21 FTH1
21 Prdx1
13 TRX2
12 TRX1
42 β-actin
DRG CM + + +
RSL3 + + +
RAMP1 shRNA#2 – + +

**Figure S9. Genetic disruption of CGRP/RAMP1 signaling significantly enhances ferroptosis.** (**A**) Dose-response curves of PC-3 and DU145 cell proliferation following rimegepant treatment at indicated concentrations for 24 and 48 hours (n = 4). (**B**) Western blot validation of siRNA-mediated RAMP1 knockdown efficiency. (**C**) Western blot analysis confirming shRNA-mediated RAMP1 knockdown. (**D**) Proliferation assay of RAMP1-knockdown PC-3 cells cultured in DRG-conditioned medium (DRG-CM) (n = 4). (**E and F**) Representative bioluminescence imaging (E) and quantification (F) of orthotopic prostate tumors in BALB/c-nude mice 8 weeks after implantation of RAMP1-knockdown PC-3 cells (n = 4 mice per group). (**G and H**) Intracellular labile $Fe^{2+}$ accumulation detected by FerroOrange probe (1 μM) in cells treated with DRG-CM with rimegepant pretreatment. Representative images (G) and fluorescence intensity quantification (H) (n = 3). (**I and J**) Mitochondrial membrane potential (ΔΨm) assessment using CMTMRos dye (5 μM) following DRG-CM with rimegepant pretreatment. Representative images (I) and quantification (J) (n = 3). Scale bars, 20 μm. (**K**) Glucose uptake capacity measured by UP02 probe in PC-3 and DU145 cells treated with DRG-CM with rimegepant pretreatment (n = 3). (**L**) Glucose uptake assessment using UP02 reagent in PC-3 and DU145 cells following RAMP1 siRNA transfection (n = 3). (**M and N**) Western blot analysis of ferroptosis pathway, antioxidant system, and glycolysis proteins in PC-3 cells following siRNA (M) or shRNA (N) mediated RAMP1 knockdown. (**O and P**) Western blot analysis following treatment with DRG-CM from rimegepant-pretreated DRG neurons showing expression of glycolytic enzymes (HK2, GAPDH, PFKP, PFKFB2, Aldolase A, Enolase 2), and antioxidant proteins (DHODH, FSP1, SLC7A11, GPX1/4, FTH1, TrxR1, Trx1/2) (P). Data represent mean ± SEM (A, D, F to H, and J to L). Statistical analyses: one-way ANOVA with Tukey's post hoc test (A, D, and F) or Kruskal-Wallis test with Dunn's multiple comparisons (G, H, and J to L). $*P < 0.05$, $**P < 0.01$, $***P < 0.001$.

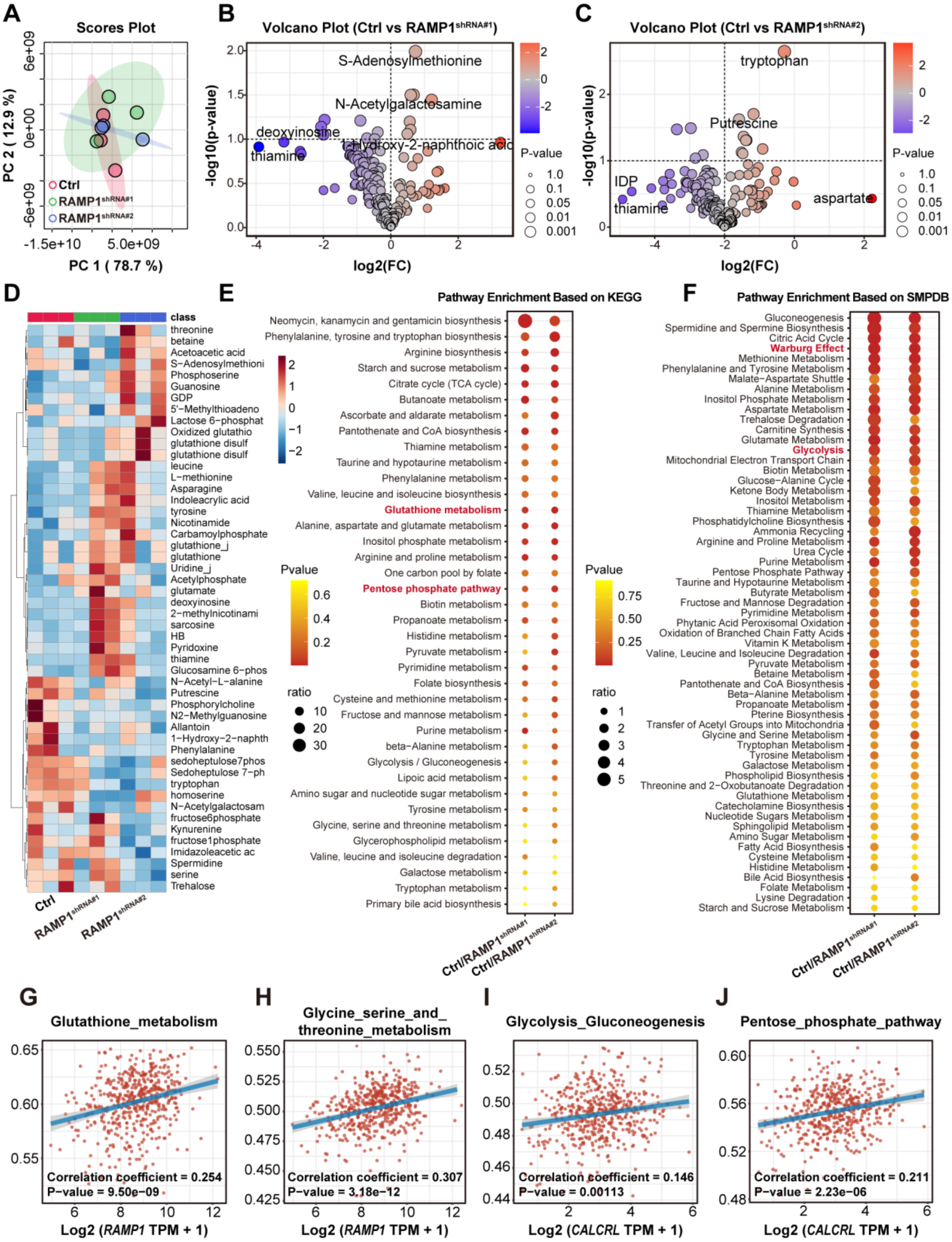

A
Scores Plot
PC 2 ( 12.9 %)
6e+09
0e+00
-6e+09
Ctrl
RAMP1 shRNA#1
RAMP1 shRNA#2
-1.5e+10
5.0e+09
PC 1 ( 78.7 %)
B
Volcano Plot (Ctrl vs RAMP1 shRNA#1)
-log10(p-value)
2.0
1.5
1.0
0.5
0.0
S-Adenosylmethionine
N-Acetylgalactosamine
deoxyinosine
1-Hydroxy-2-naphthoic acid
thiamine
-4 -2 0 2
log2(FC)
2
0
-2
P-value
1.0
0.1
0.05
0.01
0.001
C
Volcano Plot (Ctrl vs RAMP1 shRNA#2)
-log10(p-value)
2
1
0
tryptophan
Putrescine
IDP
thiamine
aspartate
-4 -2 0 2
log2(FC)
2
0
-2
P-value
1.0
0.1
0.05
0.01
0.001
D
class
threonine
betaine
Acetoacetic acid
S-Adenosylmethioni
Phosphoserine
Guanosine
GDP
5'-Methylthioadeno
Lactose 6-phosphat
Oxidized glutathio
glutathione disulf
glutathione disulf
leucine
L-methionine
Asparagine
Indoleacrylic acid
tyrosine
Nicotinamide
Carbamoylphosphate
glutathione_j
glutathione
Uridine_j
Acetylphosphate
glutamate
deoxyinosine
2-methylnicotinami
sarcosine
HB
Pyridoxine
thiamine
Glucosamine 6-phos
N-Acetyl-L-alanine
Putrescine
Phosphorylcholine
N2-Methylguanosine
Allantoin
1-Hydroxy-2-naphth
Phenylalanine
sedoheptulose7phos
Sedoheptulose 7-ph
tryptophan
homoserine
N-Acetylgalactosam
fructose6phosphate
Kynurenine
fructose1phosphate
Imidazoleacetic ac
Spermidine
serine
Trehalose
Ctrl
RAMP1 shRNA#1
RAMP1 shRNA#2
2
1
0
−1
−2
E
Pathway Enrichment Based on KEGG
Neomycin, kanamycin and gentamicin biosynthesis
Phenylalanine, tyrosine and tryptophan biosynthesis
Arginine biosynthesis
Starch and sucrose metabolism
Citrate cycle (TCA cycle)
Butanoate metabolism
Ascorbate and aldarate metabolism
Pantothenate and CoA biosynthesis
Thiamine metabolism
Taurine and hypotaurine metabolism
Phenylalanine metabolism
Valine, leucine and isoleucine biosynthesis
Glutathione metabolism
Alanine, aspartate and glutamate metabolism
Inositol phosphate metabolism
Arginine and proline metabolism
One carbon pool by folate
Pentose phosphate pathway
Biotin metabolism
Propanoate metabolism
Histidine metabolism
Pyruvate metabolism
Pyrimidine metabolism
Folate biosynthesis
Cysteine and methionine metabolism
Fructose and mannose metabolism
Purine metabolism
beta-Alanine metabolism
Glycolysis / Gluconeogenesis
Lipoic acid metabolism
Amino sugar and nucleotide sugar metabolism
Tyrosine metabolism
Glycine, serine and threonine metabolism
Glycerophospholipid metabolism
Valine, leucine and isoleucine degradation
Galactose metabolism
Tryptophan metabolism
Primary bile acid biosynthesis
Ctrl/RAMP1 shRNA#1
Ctrl/RAMP1 shRNA#2
Pvalue
0.6
0.4
0.2
ratio
10
20
30
F
Pathway Enrichment Based on SMPDB
Gluconeogenesis
Spermidine and Spermine Biosynthesis
Citric Acid Cycle
Warburg Effect
Methionine Metabolism
Phenylalanine and Tyrosine Metabolism
Malate-Aspartate Shuttle
Alanine Metabolism
Inositol Phosphate Metabolism
Aspartate Metabolism
Trehalose Degradation
Carnitine Synthesis
Glutamate Metabolism
Glycolysis
Mitochondrial Electron Transport Chain
Biotin Metabolism
Glucose-Alanine Cycle
Ketone Body Metabolism
Inositol Metabolism
Thiamine Metabolism
Phosphatidylcholine Biosynthesis
Ammonia Recycling
Arginine and Proline Metabolism
Urea Cycle
Purine Metabolism
Pentose Phosphate Pathway
Taurine and Hypotaurine Metabolism
Butyrate Metabolism
Fructose and Mannose Degradation
Pyrimidine Metabolism
Phytanic Acid Peroxisomal Oxidation
Oxidation of Branched Chain Fatty Acids
Vitamin K Metabolism
Valine, Leucine and Isoleucine Degradation
Pyruvate Metabolism
Betaine Metabolism
Pantothenate and CoA Biosynthesis
Beta-Alanine Metabolism
Propanoate Metabolism
Pterine Biosynthesis
Transfer of Acetyl Groups into Mitochondria
Glycine and Serine Metabolism
Tryptophan Metabolism
Tyrosine Metabolism
Galactose Metabolism
Phospholipid Biosynthesis
Threonine and 2-Oxobutanoate Degradation
Glutathione Metabolism
Catecholamine Biosynthesis
Nucleotide Sugars Metabolism
Sphingolipid Metabolism
Amino Sugar Metabolism
Fatty Acid Biosynthesis
Cysteine Metabolism
Histidine Metabolism
Bile Acid Biosynthesis
Folate Metabolism
Lysine Degradation
Starch and Sucrose Metabolism
Ctrl/RAMP1 shRNA#1
Ctrl/RAMP1 shRNA#2
Pvalue
0.75
0.50
0.25
ratio
1
2
3
4
5
G
Glutathione_metabolism
0.65
0.60
0.55
Correlation coefficient = 0.254
P−value = 9.50e−09
6 8 10 12
Log2 (RAMP1 TPM + 1)
H
Glycine_serine_and_threonine_metabolism
0.550
0.525
0.500
0.475
0.450
0.425
Correlation coefficient = 0.307
P−value = 3.18e−12
6 8 10 12
Log2 (RAMP1 TPM + 1)
I
Glycolysis_Gluconeogenesis
0.52
0.50
0.48
0.46
0.44
Correlation coefficient = 0.146
P−value = 0.00113
2 4 6
Log2 (CALCRL TPM + 1)
J
Pentose_phosphate_pathway
0.60
0.56
0.52
0.48
Correlation coefficient = 0.211
P−value = 2.23e−06
2 4 6
Log2 (CALCRL TPM + 1)

**Figure S10. RAMP1 knockdown impacts metabolic reprogramming in prostate cancer *in vivo*.** (**A**) Partial least squares discriminant analysis (PLS-DA) score plot showing metabolic profile separation in PC-3 cells across treatment groups (n = 3 per group). (**B and C**) Volcano plots of differential metabolites comparing Ctrl vs $RAMP1^{shRNA1}$ (B) and Ctrl vs $RAMP1^{shRNA2}$ (C). Threshold: $|\log_2 \text{(fold change)}| > 1$. (**D**) Heatmap visualization of top 50 differential metabolites. Color gradient indicates relative abundance (red: high; dark blue: low). Three independent samples per group. (**E and F**) Pathway enrichment analysis of differential metabolites using KEGG (E) and SMPDB (F) databases. Comparisons shown: Ctrl vs $RAMP1^{shRNA1}$ and Ctrl vs $RAMP1^{shRNA2}$. Bubble size represents enrichment ratio; color indicates statistical significance (P-value). Three samples per group. (**G to J**) Correlation analysis between RAMP1/CALCRL expression and key metabolic pathways in TCGA-PRAD cohort (n = 498). Spearman correlation analyses shown for: RAMP1 with glutathione metabolism (G) and glycine/serine/threonine metabolism (H); CALCRL with glycolysis/gluconeogenesis (I) and pentose phosphate pathway (J). Statistical significance: two-sided $P < 0.05$. Correlation strength quantified by Spearman coefficient ($\rho$). Gene expression normalized as $\log_2(\text{TPM}+1)$.

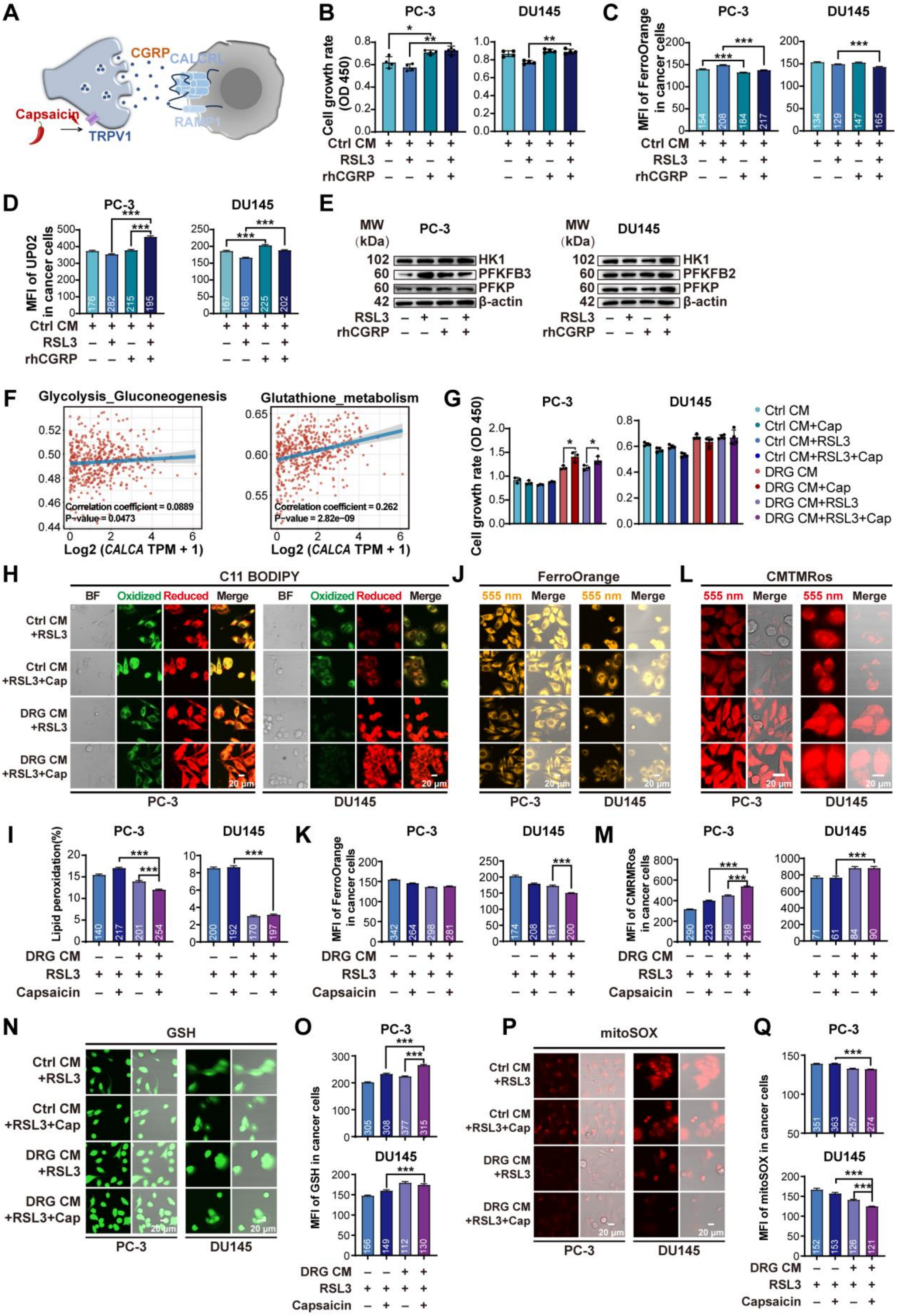

A
Capsaicin
TRPV1
CGRP
CALCRL
RAMP1
B
PC-3
DU145
Cell growth rate (OD 450)
0.8 0.6 0.4 0.2 0.0
1.0 0.8 0.6 0.4 0.2 0.0
* **
**
Ctrl CM + + + + | + + + +
RSL3 – + – + | – + – +
rhCGRP – – + + | – – + +
C
PC-3
DU145
MFI of FerroOrange in cancer cells
200 150 100 50 0
200 150 100 50 0
*** ***
***
154 208 184 217
134 129 147 165
Ctrl CM + + + + | + + + +
RSL3 – + – + | – + – +
rhCGRP – – + + | – – + +
D
PC-3
DU145
MFI of UP02 in cancer cells
500 400 300 200 100 0
250 200 150 100 50 0
*** ***
*** ***
176 282 215 195
167 168 225 202
Ctrl CM + + + + | + + + +
RSL3 – + – + | – + – +
rhCGRP – – + + | – – + +
E
MW (kDa)
PC-3
102 HK1
60 PFKFB3
60 PFKP
42 β-actin
RSL3 – + – +
rhCGRP – – + +
MW (kDa)
DU145
102 HK1
60 PFKFB2
60 PFKP
42 β-actin
RSL3 – + – +
rhCGRP – – + +
F
Glycolysis_Gluconeogenesis
0.52 0.50 0.48 0.46 0.44
Correlation coefficient = 0.0889
P-value = 0.0473
0 2 4 6
Log2 (CALCA TPM + 1)
Glutathione_metabolism
0.65 0.60 0.55
Correlation coefficient = 0.262
P-value = 2.82e-09
0 2 4 6
Log2 (CALCA TPM + 1)
G
PC-3
DU145
Cell growth rate (OD 450)
2.0 1.5 1.0 0.5 0.0
0.8 0.6 0.4 0.2 0.0
* *
Ctrl CM
Ctrl CM+Cap
Ctrl CM+RSL3
Ctrl CM+RSL3+Cap
DRG CM
DRG CM+Cap
DRG CM+RSL3
DRG CM+RSL3+Cap
H
C11 BODIPY
BF Oxidized Reduced Merge
BF Oxidized Reduced Merge
Ctrl CM +RSL3
Ctrl CM +RSL3+Cap
DRG CM +RSL3
DRG CM +RSL3+Cap
20 μm
20 μm
PC-3
DU145
J
FerroOrange
555 nm Merge
555 nm Merge
20 μm
20 μm
PC-3
DU145
L
CMTMRos
555 nm Merge
555 nm Merge
20 μm
20 μm
PC-3
DU145
I
PC-3
DU145
Lipid peroxidation(%)
20 15 10 5 0
10 8 6 4 2 0
*** ***
***
140 217 201 254
200 192 170 197
DRG CM – – + + | – – + +
RSL3 + + + + | + + + +
Capsaicin – + – + | – + – +
K
PC-3
DU145
MFI of FerroOrange in cancer cells
200 150 100 50 0
250 200 150 100 50 0
***
342 264 298 281
174 208 181 200
DRG CM – – + + | – – + +
RSL3 + + + + | + + + +
Capsaicin – + – + | – + – +
M
PC-3
DU145
MFI of CMRMRos in cancer cells
800 600 400 200 0
1000 800 600 400 200 0
*** ***
***
290 223 289 218
71 61 84 90
DRG CM – – + + | – – + +
RSL3 + + + + | + + + +
Capsaicin – + – + | – + – +
N
GSH
Ctrl CM +RSL3
Ctrl CM +RSL3+Cap
DRG CM +RSL3
DRG CM +RSL3+Cap
20 μm
20 μm
PC-3
DU145
O
MFI of GSH in cancer cells
PC-3
300 200 100 0
*** ***
305 308 377 315
DU145
200 150 100 50 0
***
166 149 112 130
DRG CM – – + +
RSL3 + + + +
Capsaicin – + – +
P
mitoSOX
Ctrl CM +RSL3
Ctrl CM +RSL3+Cap
DRG CM +RSL3
DRG CM +RSL3+Cap
20 μm
20 μm
PC-3
DU145
Q
MFI of mitoSOX in cancer cells
PC-3
150 100 50
***
351 363 257 274
DU145
200 150 100 50 0
*** ***
152 153 126 121
DRG CM – – + +
RSL3 + + + +
Capsaicin – + – +

**Figure S11. Neurogenic CGRP directly protects against ferroptosis.** (**A**) Schematic of CGRP signaling cascade: capsaicin activates TRPV1 channels triggering CGRP release from sensory neurons, which binds CALCRL-RAMP1 receptor complex to initiate downstream signaling. (**B**) CCK-8 proliferation assay of PC-3 and DU145 cells treated with recombinant human CGRP (rhCGRP, 100 nM) in control medium for 24 hours (n = 4). (**C**) Intracellular labile $Fe^{2+}$ levels detected by FerroOrange probe in PC-3 and DU145 cells following rhCGRP (100 nM) treatment in control medium for 24 hours (n = 3). (**D**) Glucose uptake measured by UP02 probe after rhCGRP (100 nM) supplementation in control medium (n = 3). (**E**) Western blot analysis of glycolytic metabolism proteins in PC-3 and DU145 cells following 24-hour rhCGRP (100 nM) treatment. (**F**) Spearman correlation analysis between CALCA mRNA expression and glycolysis/gluconeogenesis or glutathione metabolism pathway activity in TCGA-PRAD cohort (n = 498). Gene expression normalized as $\log_2$ (TPM+1). (**G**) CCK-8 proliferation assay of PC-3 and DU145 cells cultured with conditioned medium from capsaicin-stimulated DRG for 24 hours (n = 3). (**H to Q**) Ferroptosis analysis in PC-3 and DU145 cells exposed to capsaicin-stimulated DRG-CM containing RSL3 (1 μM, 24 h); Ctrl-CM served as control. Lipid peroxidation (H, I) assessed by C11-BODIPY imaging, labile $Fe^{2+}$ accumulation (J, K) by FerroOrange, mitochondrial membrane potential (L, M) by CMTMRos, GSH levels (N, O) by monobromobimane, and mitochondrial ROS (P, Q) by MitoSOX. Representative images and quantifications shown (n = 3). Scale bars, 20 μm. Data represent mean ± SEM (B-D, G, I, K, M, O, and Q). Statistical analyses: one-way ANOVA with Tukey's post hoc test (B and G) or Kruskal-Wallis test with Dunn's multiple comparisons (C, D, I, K, M, O, and Q). $*P < 0.05$, $**P < 0.01$, $***P < 0.001$.

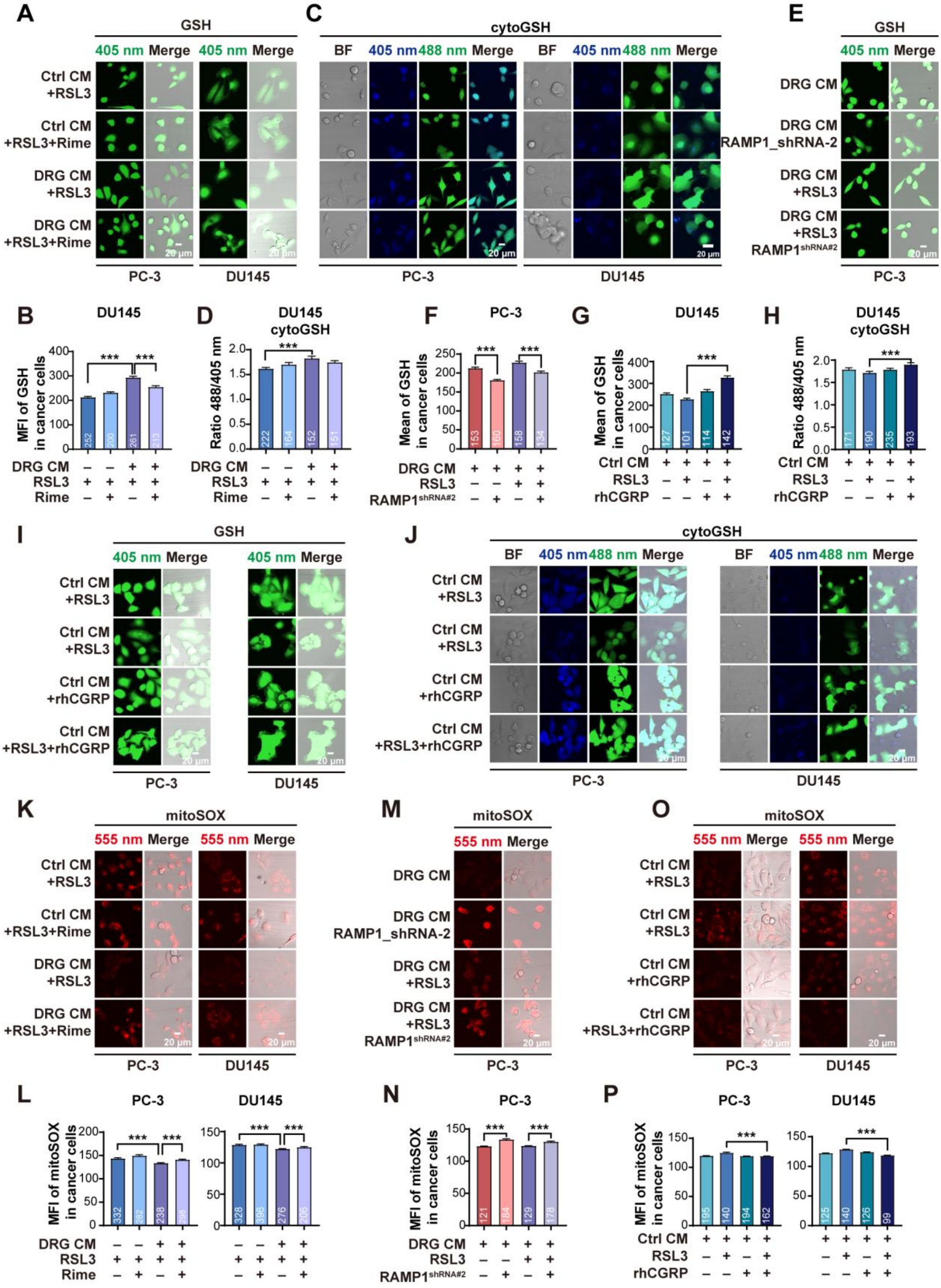

A
GSH
405 nm Merge 405 nm Merge
Ctrl CM +RSL3
Ctrl CM +RSL3+Rime
DRG CM +RSL3
DRG CM +RSL3+Rime
20 μm
20 μm
PC-3
DU145
C
cytoGSH
BF 405 nm 488 nm Merge BF 405 nm 488 nm Merge
20 μm
20 μm
PC-3
DU145
E
GSH
405 nm Merge
DRG CM
DRG CM RAMP1_shRNA-2
DRG CM +RSL3
DRG CM +RSL3 $RAMP1^{shRNA\#2}$
20 μm
PC-3
B
DU145
MFI of GSH in cancer cells
400 300 200 100 0
*** ***
252 200 261 213
DRG CM – – + +
RSL3 + + + +
Rime – + – +
D
DU145 cytoGSH
Ratio 488/405 nm
2.0 1.5 1.0 0.5 0.0
***
222 164 152 151
DRG CM – – + +
RSL3 + + + +
Rime – + – +
F
PC-3
Mean of GSH in cancer cells
250 200 150 100 50 0
*** ***
153 160 158 134
DRG CM + + + +
RSL3 – – + +
$RAMP1^{shRNA\#2}$ – + – +
G
DU145
Mean of GSH in cancer cells
400 300 200 100 0
***
127 101 114 142
Ctrl CM + + + +
RSL3 – + – +
rhCGRP – – + +
H
DU145 cytoGSH
Ratio 488/405 nm
2.0 1.5 1.0 0.5 0.0
***
171 190 235 193
Ctrl CM + + + +
RSL3 – + – +
rhCGRP – – + +
I
GSH
405 nm Merge 405 nm Merge
Ctrl CM +RSL3
Ctrl CM +RSL3
Ctrl CM +rhCGRP
Ctrl CM +RSL3+rhCGRP
20 μm
20 μm
PC-3
DU145
J
cytoGSH
BF 405 nm 488 nm Merge BF 405 nm 488 nm Merge
Ctrl CM +RSL3
Ctrl CM +RSL3
Ctrl CM +rhCGRP
Ctrl CM +RSL3+rhCGRP
20 μm
20 μm
PC-3
DU145
K
mitoSOX
555 nm Merge 555 nm Merge
Ctrl CM +RSL3
Ctrl CM +RSL3+Rime
DRG CM +RSL3
DRG CM +RSL3+Rime
20 μm
20 μm
PC-3
DU145
M
mitoSOX
555 nm Merge
DRG CM
DRG CM RAMP1_shRNA-2
DRG CM +RSL3
DRG CM +RSL3 $RAMP1^{shRNA\#2}$
20 μm
PC-3
O
mitoSOX
555 nm Merge 555 nm Merge
Ctrl CM +RSL3
Ctrl CM +RSL3
Ctrl CM +rhCGRP
Ctrl CM +RSL3+rhCGRP
20 μm
20 μm
PC-3
DU145
L
MFI of mitoSOX in cancer cells
PC-3
200 150 100 50 0
*** ***
332 282 238 298
DRG CM – – + +
RSL3 + + + +
Rime – + – +
DU145
150 100 50 0
*** ***
328 396 276 206
– – + +
+ + + +
– + – +
N
PC-3
MFI of mitoSOX in cancer cells
150 100 50 0
*** ***
121 184 129 178
DRG CM + + + +
RSL3 – – + +
$RAMP1^{shRNA\#2}$ – + – +
P
MFI of mitoSOX in cancer cells
PC-3
150 100 50 0
***
195 140 194 162
Ctrl CM + + + +
RSL3 – + – +
rhCGRP – – + +
DU145
150 100 50 0
***
125 140 126 99
+ + + +
– + – +
– – + +

**Figure S12. CGRP/RAMP1 signaling regulates glutathione levels and mitochondrial oxidative stress in prostate cancer cells.** (**A and B**) Intracellular GSH levels in PC-3 and DU145 cells treated with DRG-CM from rimegepant (10 μM)-pretreated DRG neurons for 24 h, detected by monobromobimane (40 μM). Representative images (A) and quantification (B). Scale bars, 20 μm. (**C and D**) GSH redox state monitored by Grx1-roGFP2 biosensor (488/405 nm ratio) in PC-3 and DU145 cells treated with DRG-CM from rimegepant-pretreated neurons for 24 h. Representative images (C) and quantification (D). Scale bars, 20 μm. (**E and F**) GSH levels detected by monobromobimane (40 μM) in RAMP1 shRNA-transduced PC-3 and DU145 cells. Representative images (E) and quantification (F). Scale bars, 20 μm. (**G to J**) Intracellular GSH in PC-3 and DU145 cells treated with rhCGRP (100 nM) for 24 h, measured by monobromobimane (G and I) or Grx1-roGFP2 biosensor (H and J). Scale bars, 20 μm. (**K to N**) Mitochondrial ROS accumulation measured by MitoSOX (5 μM) in PC-3 and DU145 cells treated with DRG-CM from rimegepant-pretreated neurons (K and L) or transduced with RAMP1 shRNA (M and N) for 24 h. Scale bars, 20 μm. (**O and P**) Mitochondrial ROS levels detected by MitoSOX (5 μM) in PC-3 and DU145 cells treated with rhCGRP (100 nM) for 24 h. Scale bars, 20 μm. Data represent mean ± SEM (B, D, F-H, L, N, and P). Statistical analysis: Kruskal-Wallis test followed by Dunn's multiple comparisons (B, D, F-H, L, N, and P). $**P < 0.01$, $***P < 0.001$.

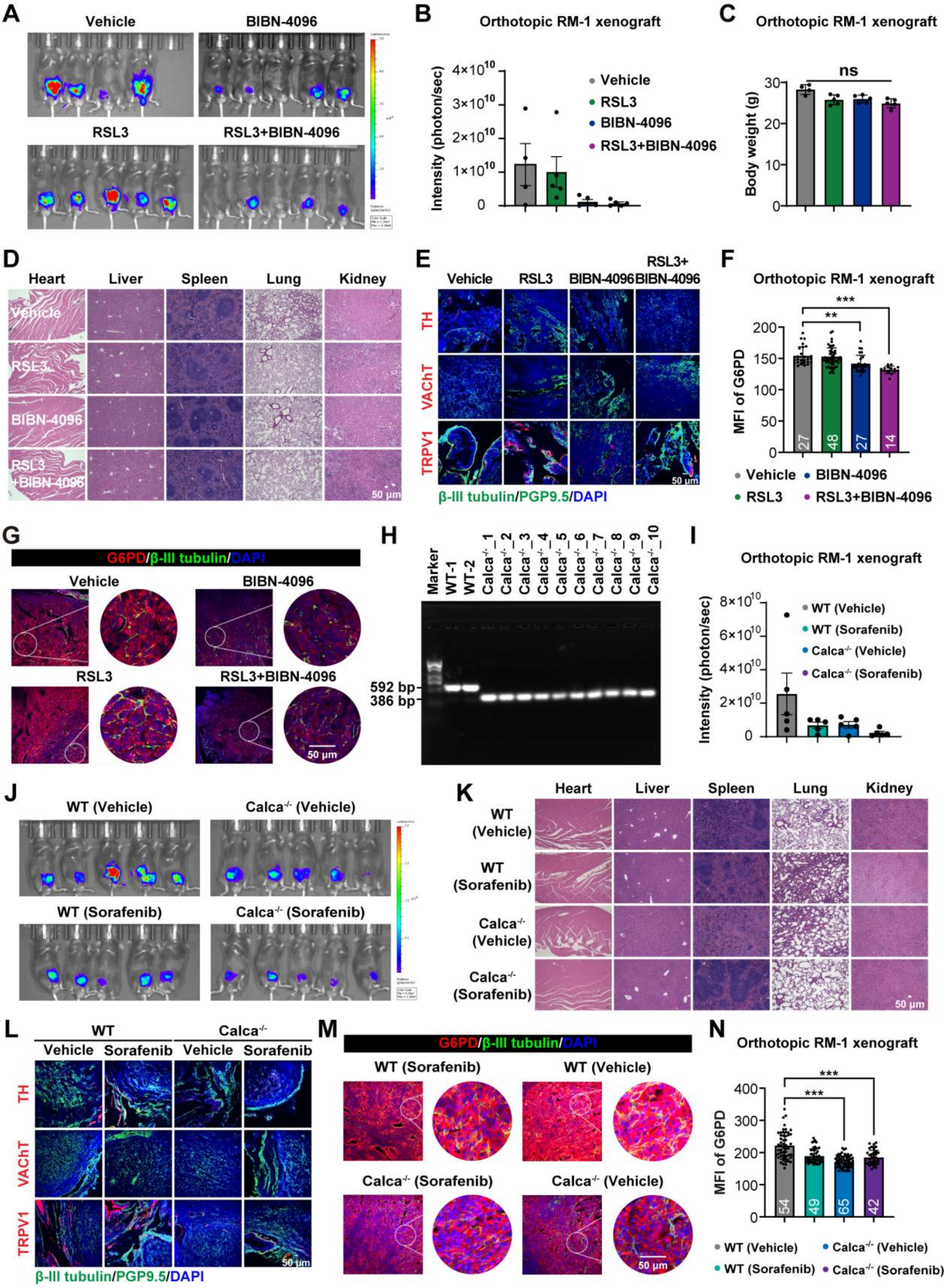

A
Vehicle
BIBN-4096
RSL3
RSL3+BIBN-4096
B
Orthotopic RM-1 xenograft
Intensity (photon/sec)
$4×10^{10}$
$3×10^{10}$
$2×10^{10}$
$1×10^{10}$
0
Vehicle
RSL3
BIBN-4096
RSL3+BIBN-4096
C
Orthotopic RM-1 xenograft
Body weight (g)
30
20
10
0
ns
D
Heart
Liver
Spleen
Lung
Kidney
Vehicle
RSL3
BIBN-4096
RSL3 +BIBN-4096
50 μm
E
Vehicle
RSL3
BIBN-4096
RSL3+ BIBN-4096
TH
VAChT
TRPV1
50 μm
β-III tubulin/PGP9.5/DAPI
F
Orthotopic RM-1 xenograft
MFI of G6PD
200
150
100
50
0
***
**
27
48
27
14
Vehicle
BIBN-4096
RSL3
RSL3+BIBN-4096
G
G6PD/β-III tubulin/DAPI
Vehicle
BIBN-4096
RSL3
RSL3+BIBN-4096
50 μm
H
Marker
WT-1
WT-2
$Calca^{-/-}$_1
$Calca^{-/-}$_2
$Calca^{-/-}$_3
$Calca^{-/-}$_4
$Calca^{-/-}$_5
$Calca^{-/-}$_6
$Calca^{-/-}$_7
$Calca^{-/-}$_8
$Calca^{-/-}$_9
$Calca^{-/-}$_10
592 bp
386 bp
I
Orthotopic RM-1 xenograft
Intensity (photon/sec)
$8×10^{10}$
$6×10^{10}$
$4×10^{10}$
$2×10^{10}$
0
WT (Vehicle)
WT (Sorafenib)
$Calca^{-/-}$ (Vehicle)
$Calca^{-/-}$ (Sorafenib)
J
WT (Vehicle)
$Calca^{-/-}$ (Vehicle)
WT (Sorafenib)
$Calca^{-/-}$ (Sorafenib)
K
Heart
Liver
Spleen
Lung
Kidney
WT (Vehicle)
WT (Sorafenib)
$Calca^{-/-}$ (Vehicle)
$Calca^{-/-}$ (Sorafenib)
50 μm
L
WT
$Calca^{-/-}$
Vehicle
Sorafenib
Vehicle
Sorafenib
TH
VAChT
TRPV1
50 μm
β-III tubulin/PGP9.5/DAPI
M
G6PD/β-III tubulin/DAPI
WT (Sorafenib)
WT (Vehicle)
$Calca^{-/-}$ (Sorafenib)
$Calca^{-/-}$ (Vehicle)
50 μm
N
Orthotopic RM-1 xenograft
MFI of G6PD
400
300
200
100
0
***
***
54
49
65
42
WT (Vehicle)
$Calca^{-/-}$ (Vehicle)
WT (Sorafenib)
$Calca^{-/-}$ (Sorafenib)

**Figure S13. Efficacy and safety validation of combined ferroptosis-neuronal targeting therapy.** (**A to C**) Representative bioluminescence imaging (A), signal quantification (B), and body weight (C) following 4-week RSL3 and BIBN-4096 combination therapy in RM-1 C57BL/6 tumor-bearing mice (n = 5 per group). (**D**) Systemic toxicity assessment: H&E staining of major organs (heart, liver, spleen, lung, kidney). Scale bars, 50 μm. (**E**) Representative multiplex immunofluorescence imaging of nerve fiber subtypes in RM-1 tumors following RSL3 and BIBN-4096 combination therapy. Pan-neuronal (PGP9.5 and β-III tubulin), sympathetic ($TH^{+}$β-III $tubulin^{+}$/β-III $tubulin^{+}$), parasympathetic ($VAChT^{+}$β-III $tubulin^{+}$/β-III $tubulin^{+}$), and nociceptive sensory ($TRPV1^{+}PGP9.5^{+}/PGP9.5^{+}$) markers shown. Scale bars, 50 μm. (**F and G**) Immunofluorescence analysis of glucose-6-phosphate dehydrogenase (G6PD) subcellular localization in RM-1 tumors following RSL3 and BIBN-4096 treatment (n = 5). Scale bars, 50 μm. (**H**) Genotype verification of Calca knockout mice. Lane 1: DNA ladder; Lanes 2-3: wild-type control PCR products; Lanes:4-13: $Calca^{-/-}$ PCR products. Arrows indicate wild-type (592 bp) and knockout (386 bp) specific bands. (**I and J**) Representative bioluminescence imaging (J) and signal quantification (I) following 4-week sorafenib treatment in RM-1 C57BL/6 tumor-bearing mice (n = 5 per group). (**K**) Organ toxicity pathological assessment in sorafenib and vehicle-treated groups (methodology as in D). Scale bars, 50 μm. (**L**) Representative immunofluorescence imaging of nerve fiber subtypes in RM-1 prostate tumors under sorafenib or vehicle treatment. Scale bars, 50 μm. (**M and N**) Immunofluorescence assessment of G6PD protein expression in RM-1 tumors from $Calca^{-/-}$ and wild-type C57BL/6 mice following sorafenib treatment (n = 5). Scale bars, 50 μm. Data represent mean ± SEM (B, C, F, I, and N). Statistical analyses: one-way ANOVA with Tukey's post hoc test (B, C, and I) or Kruskal-Wallis test with Dunn's multiple comparisons (F and N). $**P < 0.01$, $***P < 0.001$.

### Materials

| REAGENT or RESOURCE | SOURCE | IDENTIFIER |
| --- | --- | --- |
| **Antibodies** | | |
| Rabbit monoclonal anti-Aldolase A (D73H4) | Cell Signalling Technology | Cat# 8060<br>RRID: AB_2797635 |
| Rabbit polyclonal anti-Enolase-1 | Cell Signalling Technology | Cat# 3810<br>RRID: AB_2246524 |
| Rabbit polyclonal anti-Enolase-2 | Cell Signalling Technology | Cat# 9536<br>RRID: AB_2099308 |
| Rabbit monoclonal anti-PFKFB2 (D7G5R) | Cell Signalling Technology | Cat# 13045 |
| Rabbit monoclonal anti-PFKFB3 (D7H4Q) | Cell Signalling Technology | Cat# 13123<br>RRID: AB_2617178 |
| Rabbit monoclonal PKM2 (D78A4) | Cell Signalling Technology | Cat# 4053<br>RRID: AB_1904096 |
| Rabbit monoclonal anti-GAPDH (D16H11) | Cell Signalling Technology | Cat# 5174<br>RRID: AB_10622025 |
| Rabbit monoclonal anti-Pyruvate Dehydrogenase (C54G1) | Cell Signalling Technology | Cat# 3205<br>RRID: AB_2162926 |
| Rabbit monoclonal anti-Hexokinase I (C35C4) | Cell Signalling Technology | Cat# 2024<br>RRID: AB_2116996 |
| Rabbit monoclonal anti-Hexokinase II (C64G5) | Cell Signalling Technology | Cat# 2867<br>AB_2232946 |
| Rabbit monoclonal anti-LDHA (C4B5) | Cell Signalling Technology | Cat# 3582<br>RRID: AB_3492082 |
| Rabbit monoclonal anti-PFKP (D4B2) | Cell Signalling Technology | Cat# 8164<br>RRID: AB_2713957 |

| | | |
|---|---|---|
| GPX4 Antibody | Cell Signalling Technology | Cat# 52455<br>RRID: AB_2924984 |
| Rabbit monoclonal anti-4F2hc/SLC3A2 (D3F9D) | Cell Signalling Technology | Cat# 47213<br>RRID: AB_2799323 |
| Rabbit monoclonal anti-FTH1 (D1D4) | Cell Signalling Technology | Cat# 4393<br>RRID: AB_11217441 |
| Rabbit monoclonal anti-xCT/SLC7A11 (D2M7A) | Cell Signalling Technology | Cat# 12691<br>RRID: AB_2687474 |
| Rabbit monoclonal anti-DMT1/SLC11A2 (D3V8G) | Cell Signalling Technology | Cat# 15083<br>RRID: AB_2798699 |
| Rabbit monoclonal anti-GPX1 (C8C4) | Cell Signalling Technology | Cat# 3286<br>RRID: AB_2067572 |
| Rabbit monoclonal anti-Thioredoxin 1 (C63C6) | Cell Signalling Technology | Cat# 2429<br>RRID: AB_2272594 |
| Rabbit monoclonal anti-Thioredoxin 2 (D1C9L) | Cell Signalling Technology | Cat# 14907<br>RRID: AB_2798645 |
| Rabbit monoclonal anti-TRXR1 (D1T3D) | Cell Signalling Technology | Cat# 15140<br>RRID: AB_2798725 |
| Rabbit monoclonal anti-Prdx1 (D5G12) | Cell Signalling Technology | Cat# 8499<br>RRID: AB_10950824 |
| Rabbit monoclonal anti-Fumarase (D9C5) | Cell Signalling Technology | Cat# 4567<br>RRID: AB_11178522 |
| Rabbit monoclonal anti-IDH2 (D8E3B) | Cell Signalling Technology | Cat# 56439<br>RRID: AB_2799511 |
| Rabbit monoclonal anti-Citrate Synthase (D7V8B) | Cell Signalling Technology | Cat# 14309<br>RRID: AB_2665545 |

| | | |
|---|---|---|
| Rabbit monoclonal anti-ACO2 (D6D9) | Cell Signalling Technology | Cat# 6571<br>RRID: AB_2797630 |
| Rabbit monoclonal anti-MPC2 (D4I7G) | Cell Signalling Technology | Cat# 46141<br>RRID: AB_2799295 |
| Rabbit monoclonal anti-MPC1 (D2L9I) | Cell Signalling Technology | Cat# 14462<br>RRID: AB_2773729 |
| Rabbit monoclonal anti-SDHA (D6J9M) | Cell Signalling Technology | Cat# 11998<br>RRID: AB_2750900 |
| Rabbit monoclonal anti-NDUFS1 (E4K3E) | Cell Signalling Technology | Cat# 70264 |
| Rabbit monoclonal anti-TOM20 | Abcam | Cat# Ab186735<br>RRID: AB_2889972 |
| Mouse monoclonal anti-SDHB | invitrogen | Cat# 459230<br>RRID: AB_2532233 |
| Mouse monoclonal anti-ATP5A1 | invitrogen | Cat# 459240<br>RRID: AB_2532234 |
| Rabbit Polyclonal anti-MTHFD1L | Thermo Fisher | Cat# PA5-96880 |
| Rabbit monoclonal anti-AHCYL1/IRBIT (D3A5G) | Cell Signalling Technology | Cat# 94248 |
| Rabbit monoclonal anti-SHMT2 (E7F4Q) | Cell Signalling Technology | Cat# 33443<br>AB_10909602 |
| Rabbit monoclonal anti-SHMT1 (F5Q3S) | Cell Signalling Technology | Cat# 41107<br>AB_2799957 |
| Rabbit monoclonal anti-MTHFD2 (E7A4L) XP® | Cell Signalling Technology | Cat# 98116<br>AB_10909603 |
| Rabbit monoclonal anti-Cystathionine γ-Lyase (D1N1D) | Cell Signalling Technology | Cat# 19689<br>AB_2799958 |

| | | |
| --- | --- | --- |
| Rabbit monoclonal anti-Thymidylate Synthase (D5B3) | Cell Signalling Technology | Cat# 9045<br>AB_2797693 |
| Rabbit monoclonal anti-CBS (D8F2P) | Cell Signalling Technology | Cat# 14782<br>AB_2798609 |
| Goat Anti-Rabbit IgG,HRP Conjugate | Boster | Cat# BA1054<br>AB_2734136 |
| Goat Anti-Mouse IgG,HRP Conjugate | Boster | Cat# BA1050<br>AB_2904507 |
| **Experimental Models: Cell Lines** | | |
| RM-1-luc | Dr. Bing Song | N/A |
| PC-3-luc | Dr. Bing Song | N/A |
| LNCaP | Meisen | Cat# CTCC-400-0229 |
| DU145 | Meisen | Cat# CTCC-001-0013 |
| HEK293T | ATCC | Cat# CRL-3216 |
| **Experimental Models: Animals** | | |
| Male C57BL/6 mice | Spibio (Beijing) Biotechnology Co., Ltd. | N/A |
| Male BALB/c-nude mice | Spibio (Beijing) Biotechnology Co., Ltd. | N/A |
| **Chemicals and Recombinant Proteins** | | |
| erastin | Macklin | Cat# E872563<br>CAS: 571203-78-6 |
| RSL3 | Macklin | Cat# R873890<br>CAS: 1219810-16-8 |
| Capsaicin | MedChemExpress | Cat# HY-10448<br>CAS: 404-86-4 |
| Rimegepant | MedChemExpress | Cat# HY-15498<br>CAS: 1289023-67-1 |
| Docetaxel | MedChemExpress | Cat# HY-B0011<br>CAS: 114977-28-5 |

| | | |
| --- | --- | --- |
| SHIN1 | MedChemExpress | Cat#RZ-2994<br>CAS: 2146095-85-2 |
| Olcegepant | Medbio | Cat# MED16585<br>CAS: 204697-65-4 |
| 6-OHDA | Cayman | Cat# 25330<br>CAS: 636-00-0 |
| a-CGRP (human) | Cayman | Cat# 24405<br>CAS: 90954-53-3 |
| Sulfasalazine | Sigma | Cat# S0883<br>CAS: 599-79-1 |
| UK5099 | Sigma | Cat# 5048170001<br>CAS: 56396-35-1 |
| 6-AN | ALDRICH | Cat# A68203<br>CAS: 329-89-5 |
| Monobromobimane | Sigma | Cat# 69898<br>CAS: 71418-44-5 |
| H2DCFDA | Invitrogen | Cat# D399<br>CAS: 4091-99-0 |
| MitoSOX | Invitrogen | Cat# M36008 |
| C11-BODIPY™ 581/591 | Invitrogen | Cat# D3861<br>CAS: 217075-36-0 |
| MitoTracker™ Orange CMTMRos | Invitrogen | Cat# M7510<br>CAS: 199116-50-2 |
| ferroOrange | DOJINDO | Cat# F374 |
| poly-L-ornithine | Sigma-Aldrich | Cat# 27378-49-0 |
| laminin | Invitrogen | Cat# 23017015 |
| Dispase | Roche | Cat# 10888700<br>CAS: 42613-33-2 |
| Collagenase | Roche | Cat# LS004176<br>CAS: 9001-12-1 |
| FBS | Gibco | Cat# 10099-141 |

| | | |
|---|---|---|
| B27 | Gibco | Cat# 17504044 |
| Penicillin Streptomycin | Gibco | Cat# 15140-122<br>CAS: 8025-06-7 |
| MEM EARLES | Thermo Fisher | Cat# 12360038 |
| Live Cell Imaging Solution | Invitrogen | Cat# A14291DJ |
| opti-MEM | Thermo Fisher | Cat# 31985070 |
| Lipofectamine™ 3000 | Invitrogen | Cat# L3000015 |
| Puromycin | Beyotime | Cat# ST551<br>CAS: 58-58-2 |
| CCK-8 | Abbkine | Cat# KTA1020 |
| RIPA | Beyotime | Cat# P0013C |
| PMSF protease inhibitor | Beyotime | Cat# ST507<br>CAS: 329-98-6 |
| 10% Tris-Glycine protein gels | EpiZyme | Cat# PG212 |
| TBS | Sangon Biotech | Cat# A500027-0004 |
| Tween-20 | Sangon Biotech | Cat# A600560<br>CAS: 9005-64-5 |
| Antibody diluent | Thermo Fisher | Cat# 003218<br>CAS: 26628-22-8 |
| ECL blotting solution | Thermo Fisher | Cat# 34577 |
| Methanol | Fisher | Cat# A456-4<br>CAS: 67-56-1 |
| Paraformaldehyde | Sigma-Aldrich | Cat# P6148<br>CAS: 30525-89-4 |
| Triton™-100 | Sigma | Cat# T8787<br>CAS: 9036-19-5 |
| Goat serums | Gibco | Cat# 16210064 |
| Bovine serum albumin (BSA) | Genview | Cat# FA016<br>CAS: 9048-46-8 |

| | | |
|---|---|---|
| Glyine | Solarbio | Cat# G8200<br>CAS: 56-40-6 |
| GFP-tagged cholera toxin-β70 | Invitrogen | Cat# C22841<br>CAS: 9012-63-9 |
| D-Luciferin potassium | Meilunbio | Cat# MB1834<br>CAS: 115144-35-9 |
| **Recombinant DNA** | | |
| Grx1-roGFP2 | Addgene | Cat #64990 |
| GW1-mito-roGFP1-mApple | Addgene | Cat #107218 |
| mito-Dendra2 | Addgene | Cat# 55796 |
| iNap1 | A gift from Dr. Yuzheng Zhao | N/A |
| SoNar | A gift from Dr. Yuzheng Zhao | N/A |
| GoAteam2 | A gift from Hiromi Imamura | N/A |
| MaLionG | A gift from Dr. Huan Ma | N/A |
| psPAX2 | Addgene | Cat# 12260 |
| pMD2.G | Addgene | Cat# 12259 |
| Human *RAMP1*shRNA-1 | Shanghai Genechem Co., Ltd. | N/A |
| Human *RAMP1*shRNA-2 | Shanghai Genechem Co., Ltd. | N/A |
| **Oligonucleotides** | | |
| RAMP1 shRNA#1 (human) Forward:5'-CCGGCCAATGCAGAGGTGGACAGGTCTCGAGACCTGTCCACCTCTGCATTGGTTTTTGG-3'<br>Reverse:5'-AATTCAAAAACCAA | This paper | N/A |

| | | |
|---|---|---|
| TGCAGAGGTGGACA<br>GGTCTCGAGACCTG<br>TCCACCTCTGCATT<br>GG-3' | | |
| RAMP1 shRNA#2<br>(human) Forward:5'-<br>CCGGCCCTTCTTCC<br>AGCCAAGAAGACTC<br>GAGTCTTCTTGGCT<br>GGAAGAAGGGTTTT<br>TG-3'<br>Reverse:5'-<br>AATTCAAAAACCCT<br>TCTTCCAGCCAAGA<br>AGACTCGAGTCTTC<br>TTGGCTGGAAGAAG<br>GG-3' | This paper | N/A |
| RAMP1 shRNA#3<br>(human) Forward: 5'-<br>CCGGTGCCTGCCAG<br>GAGGCTAACTACTC<br>GAGTAGTTAGCCTC<br>CTGGCAGGCATTTT<br>TG-3'<br>Reverse:5'-<br>AATTCAAAAATGCC<br>TGCCAGGAGGCTAA<br>CTACTCGAGTAGTT<br>AGCCTCCTGGCAGG<br>CA-3' | This paper | N/A |
| RAMP1 siRNA#1<br>(human): Forward:5'-<br>CCCUUCUUCCAGCC<br>AAGAAGATT-3'<br>Reverse:5'-<br>UCUUCUUGGCUGG<br>AAGAAGGGTT-3' | This paper | N/A |
| RAMP1 siRNA#2<br>(human): Forward:5'- | This paper | N/A |

| | | |
| --- | --- | --- |
| CCUCACCCAGUUCCAGGUAGATT-3'<br>Reverse:5'-UCUACCUGGAACUGGGUGAGGTT-3' | | |
| **Software and Algorithms** | | |
| GraphPad Prism 9.5 | GraphPad Software | GraphPad |
| Image J | open source | https://imagej.nih.gov/ij/download.html |
| GEPIA | open source | http://gepia2.cancer-pku.cn/#index |
| TIMER | open source | https://cistrome.shinyapps.io/timer/ |
| TNMplot | open source | https://tnmplot.com/analysis/ |
| UALCAN | open source | https://ualcan.path.uab.edu/index.html |
| Male Health Atlas | open source | http://malehealthatlas.cn/ |
| AlphaFold3 | open source | https://www.alphafoldserver.com） |
| BioRender | N/A | https://www.biorender.com |
